# mRNA-encoded 4-1BBL enhances the magnitude and breadth of CD8 T cell responses to a multiepitope cancer vaccine

**DOI:** 10.64898/2026.12.28.777092

**Authors:** Janne Ruotsalainen, Tim Sonntag, Martina Barends Cabello, Jörg Braun, Vusala Ibrahimova, Raphaela Patricia Semper, Ronja Bick, Karlotta Bosch, Regina Pfeiffer, Hannah Fahrion, Clarissa Reinbott, Manuel Göpferich, Frederic Lehmann, Markus Zettl

**Affiliations:** CureVac SE, Friedrich-Miescher-Straße 15, 72076 Tübingen, Germany; Biological E. Limited, Hyderabad 500033, Telangana, India

**Keywords:** 4-1BBL, mRNA vaccine, molecular adjuvant, cancer vaccine, CD8 T cell, multiepitope vaccine Article type: Article

## Abstract

Personalized cancer vaccines require strategies that strengthen vaccine-induced T cell immunity across multiple encoded antigens. We screened mRNA-encoded molecular adjuvants in C57BL/6 mice immunized with a lipid nanoparticle-formulated, PCV-like multiepitope mRNA construct. Mouse 4-1BBL mRNA showed the strongest overall profile, increasing the magnitude of polyfunctional antigen-specific CD8 T cell responses 5.78-fold and doubling detectable response breadth relative to the no-adjuvant control. Responses extended across multiple encoded antigens, including the Dct/Trp2 self-antigen, whereas antigen-specific CD4 T cell responses were unaffected. Co-formulated 4-1BBL enhanced both priming and post-boost responses and remained active across modified and unmodified RNA settings. Its activity was independently validated in combination with antigen-mRNA cap and antigen protein-design variants, with the strongest responses observed when these platform improvements were combined with 4-1BBL. Together, these findings identify mRNA-encoded 4-1BBL as a modular adjuvant for increasing the magnitude and breadth of multiepitope vaccine-induced CD8 T cell immunity.

## Introduction

Therapeutic cancer vaccination aims to induce *de novo* or expand pre-existing T cells capable of recognizing malignant cells presenting shared tumor-associated antigens and private- or shared neoantigens. Advances in antigen discovery, mRNA manufacturing and delivery have enabled multiepitope vaccines that encode numerous targets in a single product [1]. Clinical studies have demonstrated vaccine-induced T cell responses in melanoma and pancreatic cancer [2–5], including responses persisting during longitudinal follow-up in some studies. More recently, sponsor-reported topline results from the phase 3 INTerpath-001 trial indicated significant improvements in recurrence-free and distant metastasis-free survival with a PCV (intismeran) plus pembrolizumab versus pembrolizumab alone in resected melanoma [6]. Nevertheless, not all patients mount detectable vaccine-induced T cell responses, and not all encoded antigens elicit detectable responses within responding patients. Because vaccine-induced T cell responses vary across patients and encoded antigens in magnitude, breadth, differentiation state and persistence, strategies that improve these characteristics may complement advances in antigen selection and delivery [7–9].

mRNA vaccination makes it relatively straightforward to combine antigen-encoding RNA with additional mRNAs that encode immunomodulatory proteins. Encoded immunomodulators have been used to reinforce several axes of T cell priming, including co-stimulation (signal 2), cytokine-mediated signal 3, innate immune activation, and proliferative or survival support [7–9]. Examples include IL-12, cGAS-mediated innate activation, APC-remodeling approaches such as IRF8/NIK, and RNA-encoded IL-2 variants delivered as lipid nanoparticles [10–13]. Enhancing MHC–peptide antigen display, corresponding to signal 1, represents an additional plausible axis for encoded adjuvant design, although this strategy is not well established in mRNA-LNP vaccination. Evidence that optimal mRNA-LNP-induced CD4 T cell priming can depend on antigen-presenting cell (APC)-intrinsic antigen expression and endogenous processing, together with evidence that CD8 T cell priming can involve redundant dendritic-cell subsets and peptide–MHC-I acquisition from non-hematopoietic cells, further highlights antigen routing and presentation as platform-design variables [14,15]. The optimal adjuvant strategy is likely to depend on antigen/protein design, RNA chemistry, RNA-backbone design, formulation, dose, injection volume and administration context, making direct comparison across platform configurations important.

4-1BB (CD137; TNFRSF9) is an inducible costimulatory receptor expressed by activated T cells, NK cells and other immune-cell populations. Ligation by 4-1BBL (CD137L; TNFSF9) supports survival, cytokine production, expansion and effector function in activated T cells and has been linked particularly to CD8 T cell responses [16,17]. Agonistic 4-1BB antibodies have shown substantial preclinical activity, but systemic agonism has raised pharmacological and safety challenges, including inflammatory and liver-associated toxicity [16,17]. Vaccine-associated expression of membrane 4-1BBL could therefore provide transient, delivery-linked co-stimulation in the context of antigen presentation. Several observations support this rationale. Among human TNF-family costimulatory ligands, 4-1BBL is a strong inducer of T cell proliferation, cytokine production and sustained activation [18]. Prior mechanistic, preclinical and clinical observations further support this rationale: CD137 co-stimulation was more potent when delivered *in cis* with TCR stimulation than *in trans* [19]; 4-1BBL-armed modified vaccinia Ankara (MVA) improved antitumor activity relative to unarmed MVA in preclinical models [20]; and therapeutic vaccination combined with PD-1 blockade and the CD137 agonist urelumab increased intratumoral CD8+CD137+ cells in patients with resectable pancreatic ductal adenocarcinoma, although survival differences were not statistically significant [21]. Salao et al. subsequently provided direct precedent for mRNA-encoded 4-1BBL as a vaccine adjuvant using a single polycistronic mRNA that encoded an engineered membrane protein comprising the CD8 transmembrane region linked to the extracellular domain of murine 4-1BBL, followed by T2A-separated influenza M2 and NP proteins [22]. They reported increased M2e-specific CD4 and NP-specific CD8 T cell responses two weeks after boosting, whereas persistence at three months was demonstrated for the CD8 response. Although 2A-mediated processing can be efficient, relative protein output can depend on gene position and construct context [23]. Salao and colleagues established the biological principle in an infectious-disease vaccine architecture, but did not address whether separately encoded endogenous full-length, membrane-associated 4-1BBL can act as a modular adjuvant for a complex multiepitope cancer-vaccine construct across formulation, dose, RNA-chemistry and antigen-design variables.

Translation of intramuscular LNP-mRNA vaccination from mice to humans is complicated by differences in RNA dose, injection volume, tissue exposure and draining-lymph-node access. Conventional mouse dosing may create locally saturating exposure that obscures differences between formulation strategies. NHP imaging and biodistribution studies show spatially complex LNP trafficking and antigen expression [24,25], while other studies indicate that the cellular source of antigen can influence vaccine responses [26–28]. Robustness under reduced-dose and reduced-volume conditions is therefore relevant when prioritizing platform improvements.

Here, we used an immunocompetent C57BL/6 mouse vaccination model with a multiepitope PCV-like mRNA construct designed to mimic key design principles of a personalized cancer vaccine, including construct length, antigenic complexity and inclusion of different antigen classes [29]. In a molecular-adjuvant screen using this model construct, mouse 4-1BBL emerged as the lead candidate based on enhancement of antigen-specific CD8 T cell magnitude and breadth together with good tolerability under the tested conditions. We then tested whether the effect persisted across both priming and post-boost responses, co-formulation of mRNA and on-site mixing of LNP-mRNA, reduced-dose/volume conditions, different RNA-modification states, and combinations with antigen-mRNA backbone and antigen protein-design variants. Across the study series, 4-1BBL activity was observed with two in-house-developed, professional APC-transfecting LNP formulations: CIL86.M in the initial screen and CIL97 in the subsequent characterization and validation studies. Together, these data extend and broaden existing evidence for mRNA-encoded 4-1BBL by showing that separately encoded wild-type membrane-associated 4-1BBL can function as a modular molecular adjuvant that increases both the magnitude and detectable epitope breadth of CD8 T cell responses to a long multiepitope cancer-vaccine-like construct, while retaining activity across all tested mRNA-LNP configurations.

## Materials and methods

### Antigen construct and protein design

The PCV-like antigen construct was designed as a long mouse/human hybrid multiepitope model construct to mimic key design principles of personalized cancer-vaccine mRNAs, including construct length, antigenic complexity and inclusion of different antigen classes. It comprises previously published B16 surrogate immunotherapeutic mouse point-mutant model-antigen sequences and the unmutated melanocyte differentiation antigen Dct/Trp2 [29], together with B16F10 novel open reading frame-derived peptide (NOP) sequences, larger fragments from human tumor-associated antigens (TAAs) MAGE-A3, NY-ESO-1 and PSMA, and the synthetic CD4 helper epitope PADRE. The construct therefore includes tumor-model-relevant murine antigens together with human TAA-derived fragments, but does not encode full-length antigens. Antigen segments were concatenated in a single fusion protein and separated by G4S linkers to reduce presentation of junctional epitopes, consistent with the multiepitope fusion-protein design strategy previously described for CureVac’s CVGBM [29].

The state-of-the-art protein-design comparator used CTLA-4-derived localization elements, corresponding to the signal peptide, transmembrane and cytoplasmic domains but not the extracellular CTLA-4 domain, as previously described for CVGBM-related constructs [29]. PD denotes the new antigen protein-design candidate, which incorporated a LAMP1 signal peptide, building on broader LAMP1-based localization strategies evaluated during CVGBM preclinical development [29]. Mouse 4-1BBL mRNA encoded membrane-associated mouse 4-1BB ligand.

### mRNA design, RNA chemistry and control RNAs

All mRNAs contained platform-specific non-coding elements selected to support mRNA translation, as described previously for CureVac’s CVGBM- and RNActive/CV2CoV mRNA platforms [29,30]. Non-translatable eGFP RNA was used as filler/control RNA in the screening and extended-characterization studies to match total RNA mass and, where applicable, modified and unmodified RNA mass across groups. In the validation studies, no filler RNA was used; instead, inclusion of 4-1BBL mRNA replaced an equivalent mass of antigen mRNA to keep the total RNA dose constant, reflecting the clinically relevant constraint that non-encoding filler RNA would not normally be included in a therapeutic vaccine product.

RNAs were produced with either unmodified or m1Ψ-modified nucleotides and contained the indicated caps, which were obtained from TriLink BioTechnologies. mRNAs were transcribed from linearized DNA templates by in vitro transcription and purified by reverse-phase high-performance liquid chromatography. RNA-backbone variant BB1 denotes the M6 Cap used for unmodified antigen-mRNA constructs, whereas BB2 denotes the 3′OMe Cap used for m1Ψ-modified antigen-mRNA constructs. In the validation studies, PD denotes an antigen protein-design variant, whereas Mod denotes the use of m1Ψ-modified RNA. Thus, validation groups were configured either as fully unmodified RNA combinations or, where Mod was included, as fully m1Ψ-modified antigen/adjuvant RNA combinations when 4-1BBL was present. Drug-substance identity and integrity attributes met internal release criteria (Supplementary Table S2).

### LNP formulation and quality control

RNAs were formulated in in-house-developed CIL86.M or CIL97 lipid nanoparticles as indicated. The screening study shown in Figures 1 and 2 used CIL86.M LNP, whereas the extended-characterization and validation studies shown in Figures 3–5 used CIL97 LNP. Both formulations were developed to transfect professional antigen-presenting cells in draining lymph nodes and spleen, based on internal biodistribution and cell-targeting data (Ibrahimova et al, manuscript in preparation). For co-formulated groups in Figure 3, antigen, adjuvant and filler RNAs were combined before LNP manufacture. For on-site-mixed groups, separately formulated LNPs were mixed immediately before injection. LNP mRNA content, encapsulation efficiency, PDI and particle size were assessed using validated internal methods and met internal criteria (Supplementary Table S2).

**Figure 1.**
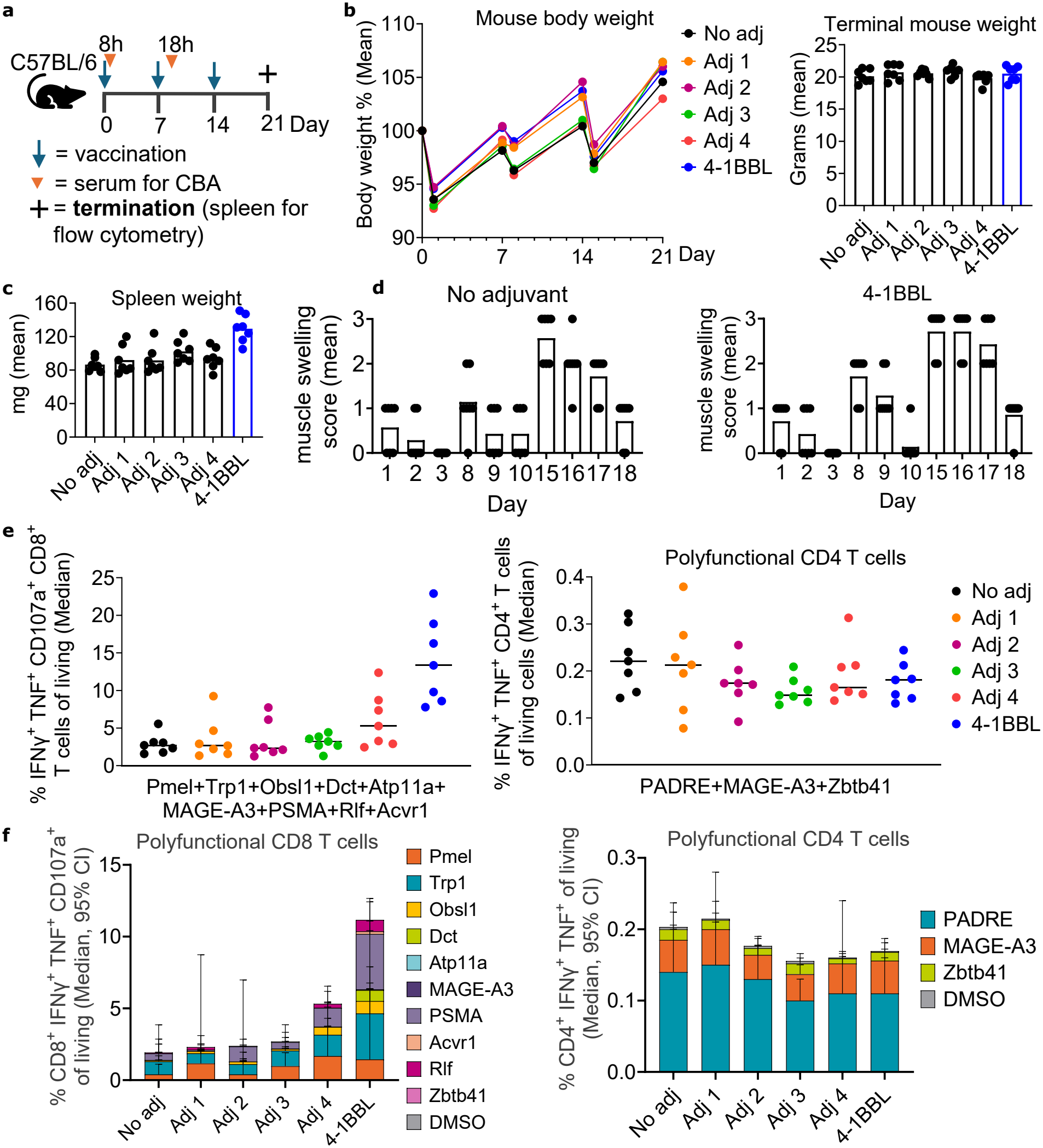
LNP-co-formulated 4-1BBL mRNA is well tolerated under the tested conditions and enhances the magnitude and breadth of antigen-specific CD8 T cell responses. Female C57BL/6 mice (8–9 weeks old; n = 7 per group) were immunized intramuscularly in the tibialis anterior muscle on days 0, 7, and 14 with 10 µg CIL86.M LNP-mRNA in a 20-µL injection. The injected leg was alternated between immunizations: left on day 0, right on day 7, and left on day 14. Each formulation contained 5 µg m1Ψ-modified PCV-like antigen mRNA and 5 µg unmodified RNA. In the no-adjuvant control, the unmodified RNA component was 5 µg non-translatable eGFP RNA. The 4-1BBL formulation contained 1.516 µg unmodified mouse 4-1BBL mRNA and 3.484 µg non-translatable eGFP RNA, corresponding to a 1:1 molar ratio of antigen to 4-1BBL mRNA; total RNA and lipid doses were matched across groups. Four additional candidate adjuvant mRNAs are shown blinded as Adjuvants 1–4. Detailed treatment-group and dose compositions are provided in Supplementary Table S1. (a) Study design. Serum was collected 8 h after the first immunization and 18 h after the second immunization. Mice were euthanized on day 21, and spleens were collected for flow-cytometric analysis. (b) Mean body weight relative to baseline during the study and terminal body weight. (c) Spleen weight at termination. (d) Mean blinded muscle-swelling scores after immunization in the no-adjuvant and 4-1BBL groups (0, none; 1, slight; 2, strong; 3, very strong). (e) Magnitude of polyfunctional antigen-specific CD8 and CD4 T cell responses after ex vivo peptide restimulation. (f) Breadth of polyfunctional CD8 and CD4 T cell responses across the indicated individual peptides, including the self-antigen Dct (Trp2). Responses were measured by intracellular cytokine staining and flow cytometry and are reported as IFN-γ⁺TNF⁺CD107a⁺ CD8⁺ T cells or IFN-γ⁺TNF⁺ CD4⁺ T cells among live cells. Each symbol represents one mouse; stacked bars show the median with 95% confidence intervals. Dct, dopachrome tautomerase; eGFP, enhanced green fluorescent protein; LNP, lipid nanoparticle; Trp2, tyrosinase-related protein 2.

**Figure 2.**
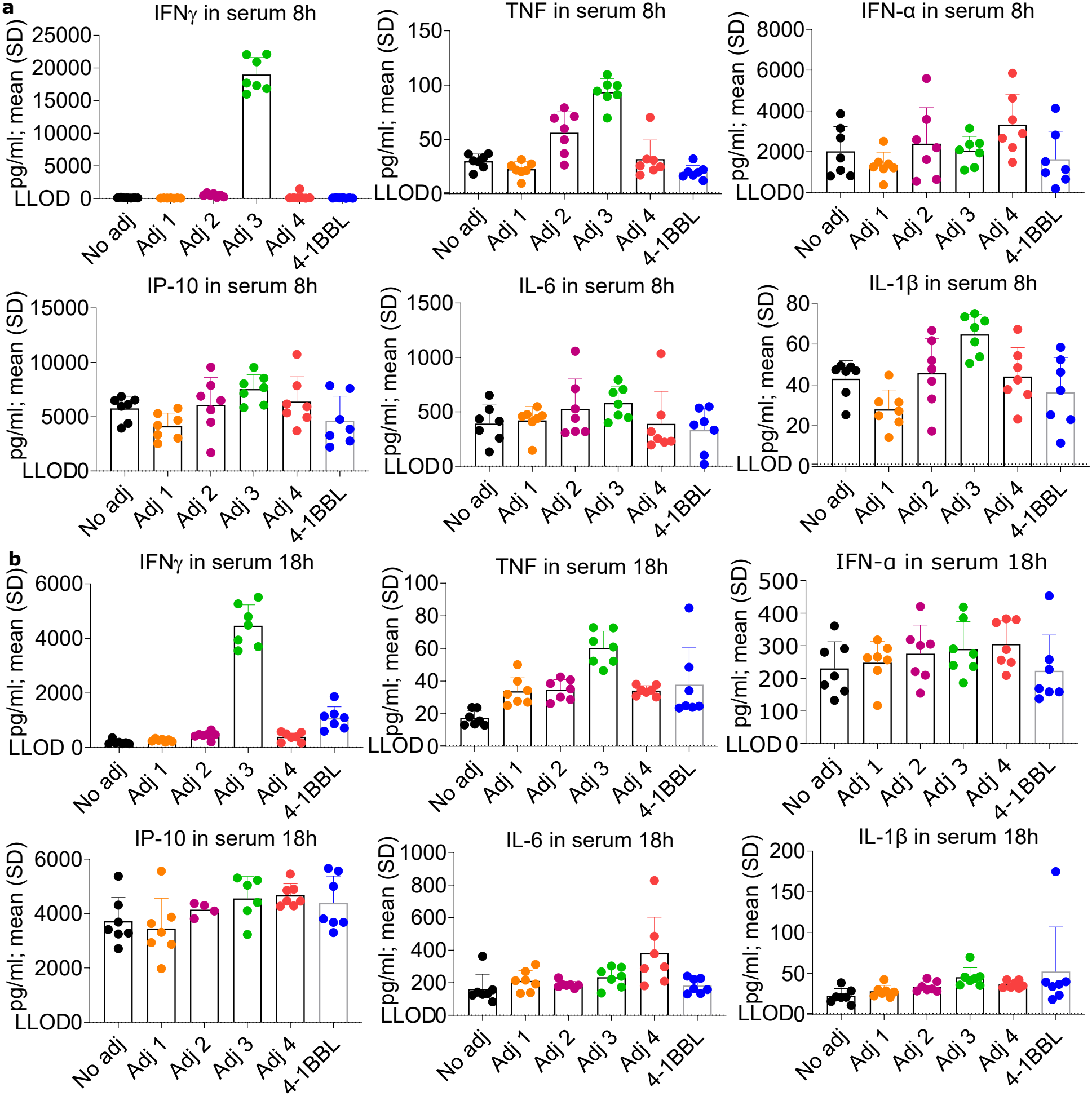
High circulating IFN-γ directly induced by Adjuvant 3 does not predict an enhanced antigen-specific CD8 T cell response. The experimental design and treatment groups are described in Figure 1. Serum was collected (**a**) 8 h after the first immunization and (**b**) 18 h after the second immunization. IFN-γ, TNF, IFN-α, CXCL10 (IP-10), IL-6, and IL-1β concentrations were quantified using the LEGENDplex Mouse Anti-Virus Response Panel. The remaining cytokine and chemokine analytes from the same panel are shown in Supplementary Figure S4. For cytokine data, values at or below the lower limit of detection (LOD) were plotted at the LOD; the LOD is indicated on the y-axis. Each symbol represents one mouse; bars show the mean ± SD. Adjuvant 3 directly induced the highest circulating IFN-γ concentrations at both time points but did not elicit the enhanced antigen-specific CD8 T cell response observed with 4-1BBL (Figure 1). By contrast, the moderate increase in circulating IFN-γ after the second immunization with 4-1BBL may reflect or accompany the emerging adaptive CD8 T cell response shown in Figure 1. IL-6 and IL-1β remain comparable in all groups. IFN, interferon; IL, interleukin; IP-10, interferon-γ-induced protein 10; TNF, tumor necrosis factor.

**Figure 3.**
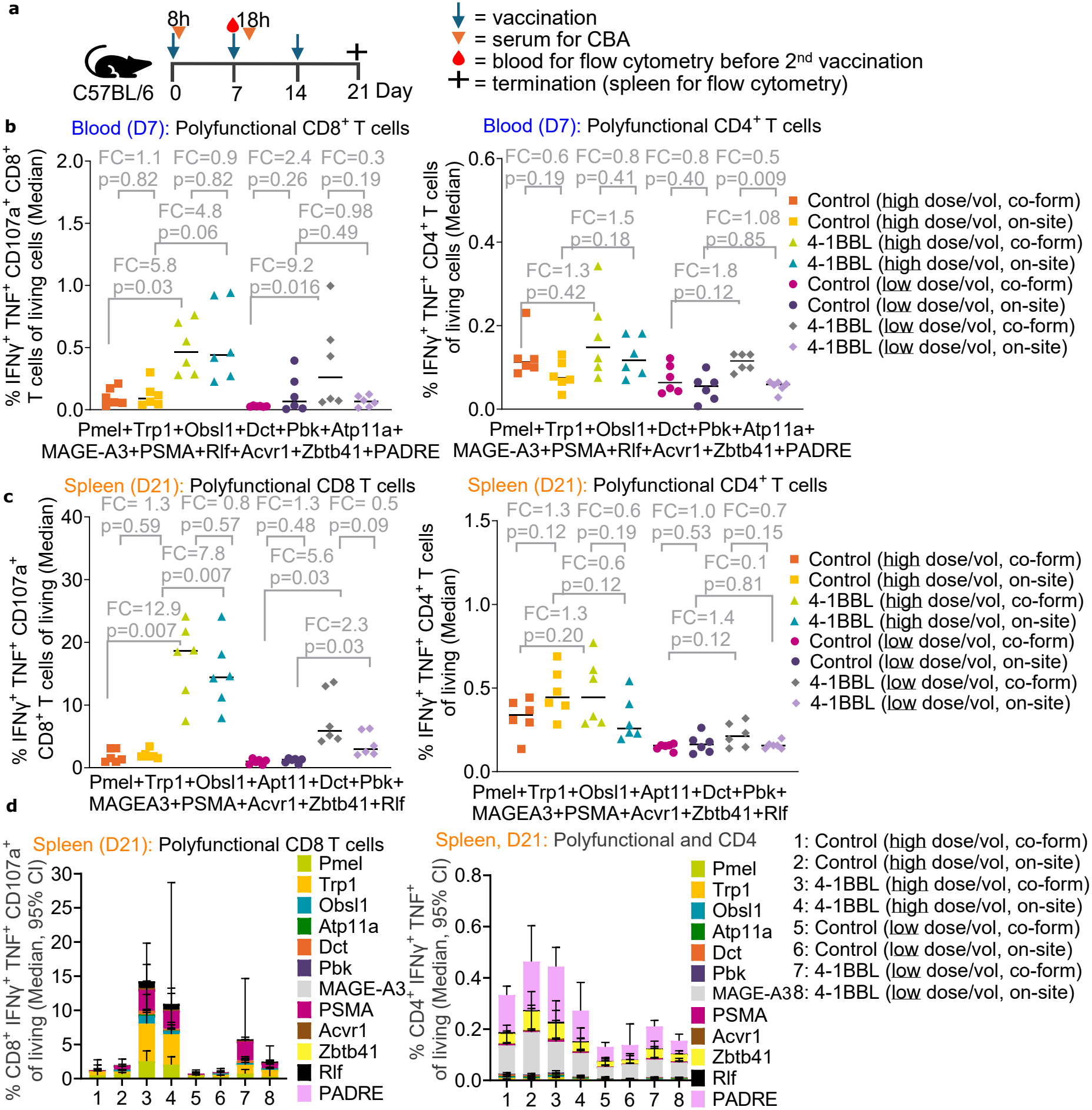
Co-formulation of 4-1BBL mRNA enhances antigen-specific CD8 T cell priming and post-boost responses, with the clearest benefit over on-site mixing at low dose and injection volume. Female C57BL/6 mice (8–9 weeks old; n = 6 per group) were immunized intramuscularly in the tibialis anterior muscle on days 0, 7, and 14 with CIL97 LNP-formulated mRNA. The injected leg was alternated between immunizations: left on day 0, right on day 7, and left on day 14. High-dose/volume groups received 10 µg total RNA in 20 µL, comprising 5 µg m1Ψ-modified PCV-like antigen mRNA and 5 µg unmodified RNA; low-dose/volume groups received one-tenth of each RNA amount (1 µg total RNA) in 5 µL. The 4-1BBL vaccine contained antigen and unmodified mouse 4-1BBL mRNAs at a 1:1 molar ratio (high dose, 1.516 µg 4-1BBL mRNA; low dose, 0.1516 µg), with non-translatable eGFP RNA added to match the total modified and unmodified RNA doses across groups. In the 4-1BBL groups, antigen, 4-1BBL, and eGFP mRNAs were either co-formulated before LNP production or formulated separately and mixed immediately before injection. Control formulations contained antigen and eGFP mRNAs but lacked 4-1BBL mRNA. Detailed treatment-group and dose compositions are provided in Supplementary Table S3. (**a**) Study design. Serum was collected 8 h after the first immunization and 18 h after the second immunization; blood was collected on day 7 immediately before the second immunization, and spleens were collected on day 21. (**b**) Magnitude of polyfunctional antigen-specific CD8 and CD4 T cell responses in blood on day 7. (**c**) Magnitude of polyfunctional antigen-specific CD8 and CD4 T cell responses in spleen on day 21. (**d**) Composition and breadth of the day-21 splenic response across the indicated individual peptide or peptide-pool restimulations. Responses were measured by intracellular cytokine staining and flow cytometry and are reported as IFN-γ⁺TNF⁺CD107a⁺ CD8⁺ T cells or IFN-γ⁺TNF⁺ CD4⁺ T cells among live cells. In (b) and (c), each symbol represents one mouse and horizontal lines indicate medians; FC values are relative to the indicated comparator. In (d), stacked bars show median responses with 95% confidence intervals. p-values are FDR-adjusted p-values from pairwise two-sided unpaired Welch’s t-tests with Benjamini–Hochberg correction across all pairwise group comparisons within the dataset. eGFP, enhanced green fluorescent protein; FC, fold change; LNP, lipid nanoparticle.

**Figure 4.**
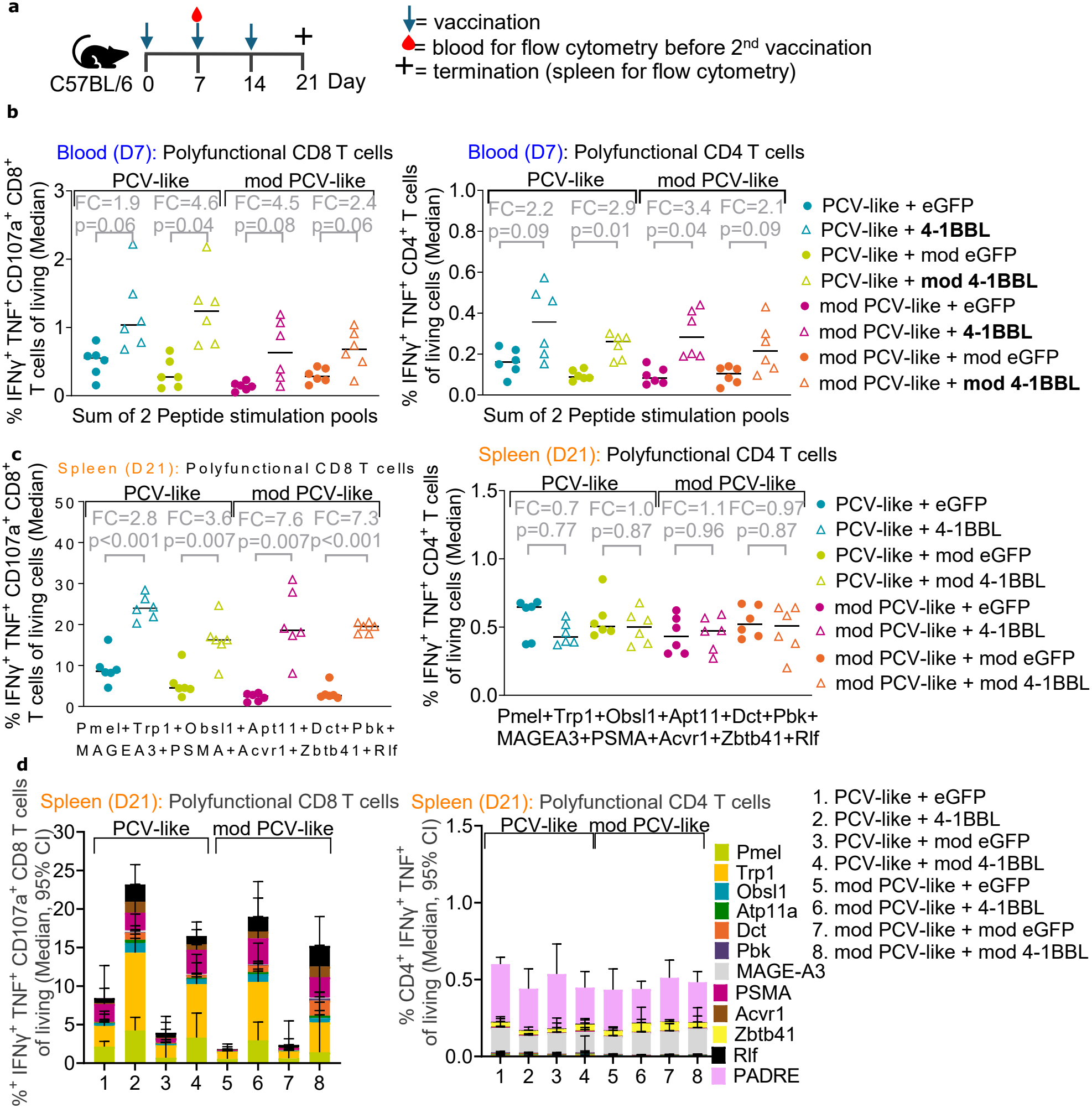
In a fixed-dose RNA-chemistry comparison, 4-1BBL mRNA enhances antigen-specific CD8 T cell responses, with the largest responses in the fully unmodified combination. Female C57BL/6 mice (8–9 weeks old; n = 6 per group) were immunized intramuscularly in the tibialis anterior muscle on days 0, 7, and 14. The injected leg was alternated between immunizations: left on day 0, right on day 7, and left on day 14. Each 20-µL CIL97 LNP dose contained 5 µg PCV-like antigen mRNA plus ca 1.5 µg mouse 4-1BBL mRNA or non-translatable eGFP control RNA (ca 6.5 µg total RNA). PCV-like and control/adjuvant RNAs were independently tested as unmodified or m1Ψ-modified RNA, yielding four RNA-chemistry combinations and eight treatment groups. In the 4-1BBL groups, antigen and 4-1BBL mRNAs were combined at a 1:1 antigen-to-adjuvant molar ratio. Within each RNA-chemistry combination, the matched control contained non-translatable eGFP RNA of the same modification class, adjusted to match the total, modified, and unmodified RNA doses. Detailed treatment-group and dose compositions are provided in Supplementary Table S4. (**a**) Experimental design. (**b**) Antigen-specific polyfunctional CD8 and CD4 T cell responses in blood collected on day 7 before the second immunization. (**c**) Corresponding splenic responses on day 21. (**d**) Contribution of individual peptide or peptide-pool specificities to the day-21 splenic response. Following ex vivo peptide restimulation and intracellular cytokine staining, CD8 responses were defined as IFN-γ+TNF+CD107a+ cells and CD4+ responses as IFN-γ+TNF+ cells among live cells; stacked responses represent the summed response across antigen restimulations. In (b) and (c), symbols represent individual mice and horizontal lines indicate medians. In (d), stacked bars show medians with 95% confidence intervals. Fold-change annotations compare each 4-1BBL group with its matched eGFP control. p-values are FDR-adjusted p-values from pairwise two-sided unpaired Welch’s t-tests with Benjamini–Hochberg correction across all pairwise group comparisons within the dataset. 4-1BBL, 4-1BB ligand; CD, cluster of differentiation; eGFP, enhanced green fluorescent protein; FC, fold change; IFN-γ, interferon gamma; LNP, lipid nanoparticle; mod., m1Ψ-modified RNA; TNF, tumor necrosis factor alpha; unmod., unmodified.

**Figure 5.**
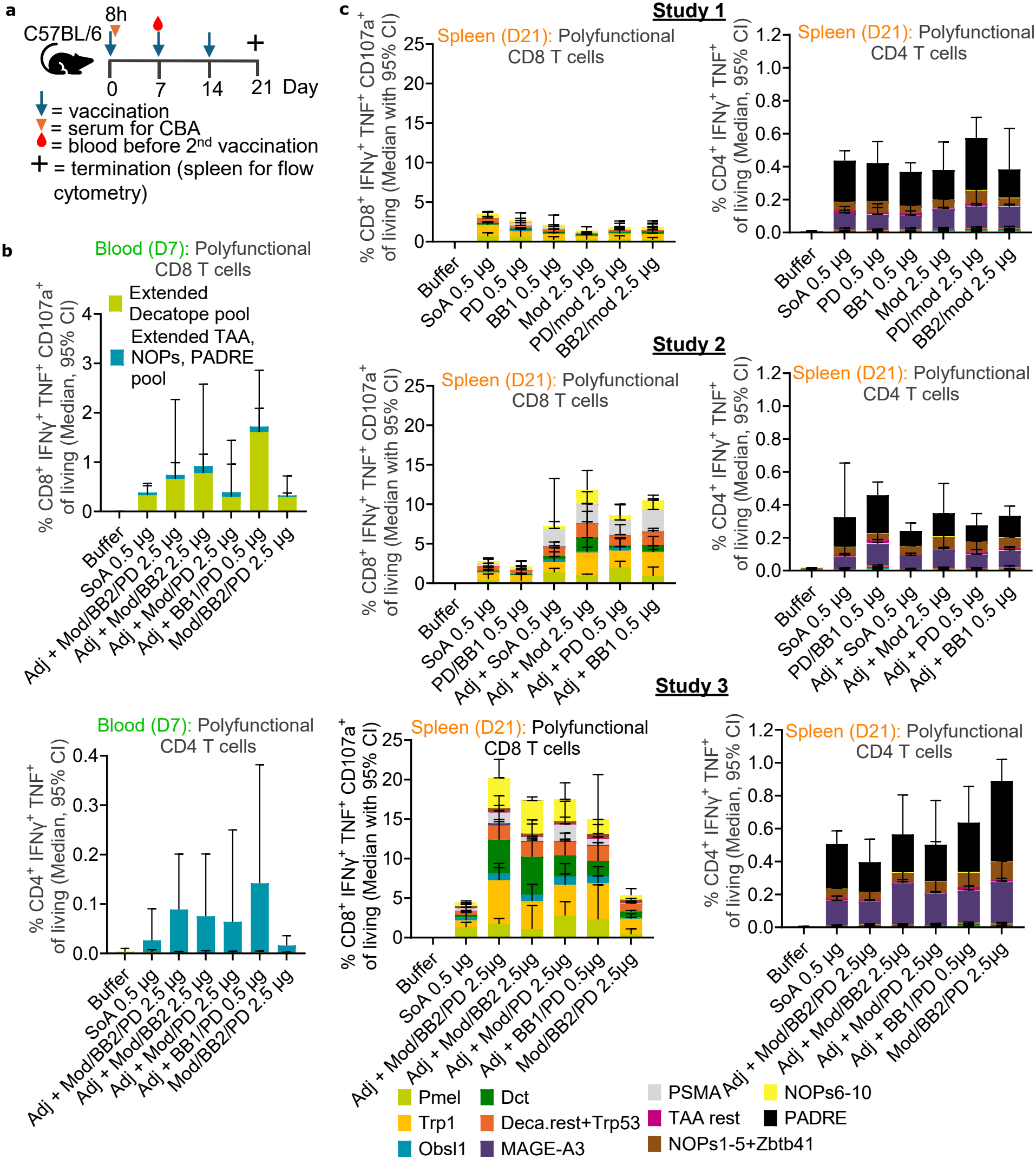
Combining a molecular adjuvant with antigen-mRNA backbone and antigen protein-design improvements enhances polyfunctional CD8 T cell responses. Three independent validation studies (Studies 1–3) were conducted in female C57BL/6 mice (8–9 weeks old; 47 mice per study; n = 5 for buffer controls and n = 7 for each vaccine group). Mice were immunized intramuscularly in the tibialis anterior muscle on days 0, 7 and 14 with 5 µL CIL97 lipid nanoparticles containing PCV-like antigen mRNA platform variants. The injected leg was alternated between immunizations: left on day 0, right on day 7, and left on day 14. Total RNA doses were 0.5 µg for the indicated unmodified RNA groups and 2.5 µg for the indicated m1Ψ-modified RNA groups. Within each group, all encoded RNAs were either unmodified or m1Ψ-modified; when 4-1BBL was present, antigen and 4-1BBL mRNAs therefore shared the same modification state. No filler RNA was used in the validation studies. Accordingly, when 4-1BBL mRNA was added, it replaced an equal mass of antigen mRNA rather than supplementing a preserved antigen dose, providing a clinically relevant dosing comparison. Study 1 evaluated antigen protein-design variants, antigen-mRNA backbone variants, and RNA-modification states without the molecular adjuvant; Study 2 evaluated the molecular adjuvant in combination with the state-of-the-art comparator (CleanCap AG antigen-mRNA backbone and CTLA-4 antigen protein design), m1Ψ-modified RNA across all encoded RNAs, an antigen protein-design variant, or an antigen-mRNA backbone variant; and Study 3 evaluated multicomponent combinations of the molecular adjuvant, matched RNA-modification states across all encoded RNAs, antigen-mRNA backbone variants, and antigen protein-design variants. Detailed treatment-group and dose compositions are provided in Supplementary Table S5. (**a**) Experimental design. Serum was collected 8 h after the first immunization, blood was collected on day 7 before the second immunization and spleens were collected on day 21. (**b**) Day-7 blood polyfunctional CD4 and CD8 T cell responses from Study 3. (**c**) Day-21 splenic polyfunctional CD4 and CD8 T cell responses in Studies 1–3. Following ex vivo peptide restimulation and intracellular cytokine staining, CD8 responses were defined as IFN-γ+TNF+CD107a+ cells and CD4 responses as IFN-γ+TNF+ cells among live cells. Stacked responses represent the sum across all antigen restimulations; bars show medians with 95% confidence intervals. Adj, mouse 4-1BBL molecular-adjuvant mRNA; BB1, antigen-mRNA backbone variant 1 (M6 Cap); BB2, antigen-mRNA backbone variant 2 (3’OMe Cap); CD, cluster of differentiation; IFN-γ, interferon gamma; LNP, lipid nanoparticle; mod., m1Ψ-modified RNA; in formulations containing multiple encoded RNAs, all encoded RNAs were either unmodified or m1Ψ-modified; PD, antigen protein-design variant; SoA, state of the art; TNF, tumor necrosis factor; unmod., unmodified RNA; CI, confidence interval.

### Animals and ethics

Female C57BL/6 mice (Janvier Labs) were 8–9 weeks old at study initiation and were acclimatized for at least 7 days before study start. Mice were housed at 22 ± 1°C and 50–75% relative humidity under a 12 h light/12 h dark cycle, with access to Rat/Mouse Maintenance diet (V1534-000; Ssniff GmbH, Soest, Germany) and tap water. Animals were euthanized by CO₂ inhalation at study termination. Animal studies were conducted in compliance with applicable German and European ethical requirements and were authorized by the Regierungspräsidium Tübingen under approvals SYN 03/23 ErgM 53 (RPT0350-9185-75/34/114), SYN 08/25 ÄA 15 (RPT0350-9185-16/62/23), SYN 08/25 ÄA 19 (RPT0350-9185-16/62/33), SYN 12/25 ErgM 01 (RPT0350-9185-75/32/4), SYN 12/25 ErgM 02 (RPT0350-9185-75/32/6) and SYN 12/25 ErgM 03 (RPT0350-9185-75/32/8).

### Immunization and sampling

All studies used a three-dose intramuscular immunization schedule on days 0, 7 and 14. Intramuscular administrations were performed under isoflurane anesthesia in the *tibialis anterior* muscle. For the repeated immunizations, the injected leg was alternated between injections, starting with the left leg on day 0, followed by the right leg on day 7 and the left leg on day 14. Blood, serum and spleen sampling time points are indicated in the corresponding figures and figure legends.

### Safety and reactogenicity

Body weight was recorded at baseline and longitudinally after immunization. Animals were monitored for clinical signs using study-specific harm-score assessments. Local muscle swelling and injection-site redness were scored by blinded assessment for three consecutive days after immunization. Muscle swelling scores of 0–3 corresponded to none, slight, strong and very strong, respectively. Injection-site redness scores of 0–2 corresponded to normal, moderately red and red, respectively. Terminal body and spleen weights were also recorded.

### Serum cytokine analysis

Serum cytokines and chemokines were quantified using the LEGENDplex Mouse Anti-Virus Response Panel. Serum samples were pre-diluted 1:2 in Assay Buffer before handling according to the manufacturer’s protocol. For graphical presentation, values at or below the lower limit of detection (LOD) were plotted at the LOD rather than censored; the LOD is indicated on the y-axis.

### Ex vivo restimulation and flow cytometry

Blood or splenic leukocytes were restimulated ex vivo with individual peptides, peptide pools or DMSO as control. Antigen-specific polyfunctional CD8 T cells were defined as IFN-γ+TNF+CD107a+ cells and antigen-specific polyfunctional CD4 T cells as IFN-γ+TNF+ cells among live cells. Detailed restimulation conditions, antibody panels, acquisition settings and compensation procedures are provided in the Supplementary Methods. The representative gating strategy is shown in Supplementary Figure S1.

Naïve, central-memory and effector-memory subsets were defined as CD44−CD62L+, CD44+CD62L+ and CD44+CD62L− cells, respectively. Total splenic CD8 and CD4 T cell phenotype analyses were performed using DMSO-restimulated samples.

### Statistical analysis

Data presentation and tests are specified in each figure legend. Bootstrap analyses related to Figures 1 and 5 were used to estimate median fold changes relative to the indicated comparator and to evaluate predefined increase or decrease thresholds. For each group comparison, 10,000 pseudo-samples were generated to estimate variation. Each pseudo-sample was drawn randomly from the pool of replicates as a sub-sample consisting of 60% to 70% of available replicates. For each pseudo-sample, mean group differences were computed and listed as empirical distribution accounting for biological variation in group differences. Median fold changes were reported as robust effect-size estimates, whereas p-value calculation was based on the empirical distributions of bootstrap pseudo-samples. Analyses were performed in R (version 4.3.0) utilizing custom programming code. p-values below 0.05 were considered statistically significant after correction.

For Figures 3 and 4, responses from individual animals were aggregated across peptide pools before statistical analysis. Pairwise comparisons between treatment groups were performed using two-sided unpaired Welch’s t-tests in R using the function pairwise.t.test, without assuming equal variances between groups. Benjamini–Hochberg false-discovery-rate (FDR) correction was applied across all pairwise group comparisons within each dataset, and adjusted p-values for the predefined comparisons of interest were extracted from the resulting comparison matrix and reported as FDR-adjusted p-values. Effect sizes were calculated independently as median-based log2 fold changes, where positive values indicate higher median responses in Group 1 and negative values indicate higher median responses in Group 2.

### Predefined selection criteria

For the molecular-adjuvant screening analysis, predefined selection criteria were applied to computationally estimated median fold changes from the bootstrap analysis: ≥2-fold increases in CD8 or CD4 response magnitude or breadth were classified as favorable and ≥1.5-fold increases as acceptable, provided the magnitude remained comparable when only breadth increased; preliminary tolerability was assessed from body weight, local reactogenicity and observable clinical findings. Response magnitude was defined as the frequency of antigen-specific polyfunctional T cells among live cells. Response breadth was defined as the number of peptide specificities detected across the multiepitope construct above the predefined detectability thresholds. Antigen-specific responses were counted as detectable when mouse group-median responses reached ≥0.2% of live cells for CD8 T cells or ≥0.02% of live cells for CD4 T cells. These predefined discovery cutoffs were set prospectively to clearly exceed the minimum DMSO-background-derived assay thresholds, which were calculated from pooled DMSO controls as mean background plus 1.645 × SD.

## Results

### A molecular-adjuvant screen identifies 4-1BBL as an enhancer of multiepitope vaccine-induced CD8 T cell immunity

The screening program comprised four molecular-adjuvant mouse studies, of which the second screening study is shown in Figures 1 and 2. In this experiment, we compared five candidate molecular adjuvant mRNAs in a dose-matched LNP formulation containing m1Ψ-modified PCV-like antigen mRNA (Fig. 1A; Supplementary Table S1). Mice received 10 µg total RNA in 20 µL, consisting of 5 µg m1Ψ-modified PCV-like antigen mRNA and 5 µg unmodified RNA. In 4-1BBL-containing formulations, the unmodified RNA fraction comprised 1.516 µg unmodified mouse 4-1BBL mRNA, corresponding to a 1:1 antigen-to-4-1BBL molar ratio, and 3.484 µg unmodified non-translatable eGFP RNA. In the no-adjuvant control, the 5 µg unmodified RNA fraction consisted entirely of unmodified non-translatable eGFP RNA. Body-weight trajectories and terminal body weights were comparable across groups (Fig. 1B), whereas spleen weights were numerically highest in the 4-1BBL group (Fig. 1C). Local muscle swelling was generally transient, although recovery after the third immunization was modestly delayed in the Adjuvant 3, Adjuvant 4 and 4-1BBL groups (Fig. 1D; Supplementary Figure S2). Injection-site redness remained comparable to the no-adjuvant control group for all molecular adjuvants (Supplementary Figure S2).

On day 21, seven days after the third immunization, 4-1BBL increased the magnitude of polyfunctional antigen-specific CD8 T cell responses relative to the no-adjuvant control and compared to the other screened candidates (Fig. 1E). In contrast, 4-1BBL did not improve antigen-specific CD4 T cell responses. Analysis by individual peptide specificity showed that 4-1BBL increased both CD8 response magnitude and response breadth across the multiepitope construct (Fig. 1F; Supplementary Figure S3). Responses included Dct/Trp2, an unmutated melanocyte differentiation antigen, indicating that the formulation could expand detectable responses against a self-antigen under these experimental conditions. These findings nominated 4-1BBL for extended characterization.

Within the molecular-adjuvant screen, 4-1BBL was the only candidate in the experiment that significantly increased polyfunctional CD8 T cell response magnitude above the predefined 1.5-fold selection threshold after multiplicity correction. The estimated median fold change for 4-1BBL versus the no-adjuvant control was 5.78, with an adjusted probability for increased response magnitude of p = 0.0005, whereas the next strongest candidate (Adjuvant 4) showed a smaller numerical increase that did not reach significance after correction. Consistent with this effect on magnitude, 4-1BBL also increased the breadth of CD8 T cell response, doubling the number of antigen responses above the predefined threshold compared with the no-adjuvant control.

### Serum cytokine induction does not by itself predict enhanced adaptive CD8 T cell responses

To assess how circulating cytokine induction related to candidate performance, serum was analyzed 8 h after priming and 18 h after the second immunization (Fig. 2; Supplementary Figure S4). The first time point is expected to capture mainly early, innate cytokine induction, whereas the post-boost time point was collected after two immunizations and could therefore include IFN-γ associated with an emerging adaptive response. Adjuvant 3, which was specifically designed to induce IFN-γ secretion, generated the highest circulating IFN-γ concentrations at both time points, yet did not reproduce the enhanced antigen-specific CD8 response observed with 4-1BBL. In contrast, 4-1BBL induced a more moderate IFN-γ increase than Adjuvant 3 after the second immunization, while still ranking as the second strongest IFN-γ-inducing candidate at this time point and producing the strongest polyfunctional CD8 response. IL-6 and IL-1β remained broadly comparable across groups, and the complete cytokine panel did not reveal a systemic inflammatory signature that paralleled the CD8-enhancing activity of 4-1BBL. These data indicate that systemic IFN-γ induction was not sufficient to predict enhanced antigen-specific CD8 T cell responses, whereas the post-boost IFN-γ signal observed with 4-1BBL may at least partly reflect the enhanced adaptive CD8 response.

### Co-formulated 4-1BBL mRNA enhances priming and post-boost CD8 T cell responses and retains activity at non-saturating dose and injection volume

We next compared high-dose/high-volume conditions with conditions using a ten-fold lower dose and reduced injection volume, with antigen and 4-1BBL mRNA either co-formulated or formulated separately and mixed immediately before administration (on-site mixing) (Fig. 3A; Supplementary Table S3). The reduced-dose/volume condition was included because standard mouse intramuscular LNP-mRNA dosing may expose a small muscle compartment to disproportionately high RNA mass and fluid volume, potentially saturating APC access in the draining lymph nodes. This is particularly relevant when comparing co-formulation with on-site mixing, because high local LNP exposure could allow separately formulated antigen and adjuvant LNPs to reach overlapping APC populations and thereby mask a mechanistic requirement for coordinated delivery. Body-weight profiles were compatible with good tolerability, harm scores remained 0 in all mice, and injection-site redness was low and transient. Spleen weights were numerically higher in 4-1BBL groups, especially after high dose/volume vaccinations (Supplementary Figure S5D).

In blood collected before the second immunization, only co-formulated 4-1BBL significantly increased the polyfunctional CD8 response relative to its matched control under the reduced-dose/volume condition, whereas the corresponding increase after on-site mixing was not statistically significant (Fig. 3B; Supplementary Figure S6). In contrast, co-formulation and on-site mixing performed more similarly under high-dose/high-volume conditions, consistent with the possibility that high local exposure allows separately formulated antigen and adjuvant LNPs to reach overlapping APC populations. Enhanced splenic CD8 responses were also observed on day 21 after the complete three-dose series with both delivery approaches, with a larger numerical increase after co-formulation than after on-site mixing under reduced-dose/volume conditions, although the direct comparison between the two approaches was not statistically significant after multiplicity correction (Fig. 3C). 4-1BBL did not improve antigen-specific CD4 T cell responses in spleen in any cohort, while low-dose/volume on-site mixing produced fewer antigen-specific CD4 T cells in blood than co-formulation (Fig. 3B).

The day-21 specificity profile showed that 4-1BBL increased responses across several CD8 T cell epitopes rather than simply amplifying a single dominant specificity (Fig. 3D; Supplementary Figure S7). Total T cell analysis showed that 4-1BBL-containing formulations increased the relative proportion of splenic CD8 T cells, reduced the proportion of CD4 T cells and shifted total splenic CD8 T cells from naïve and central-memory toward effector-memory phenotypes, most clearly after co-formulation (Supplementary Figure S8). Serum cytokine profiling showed no broad increase in systemic cytokine concentrations that paralleled the CD8-enhancing effect. However, co-formulated 4-1BBL produced a higher post-boost IFN-γ signal than on-site mixing under reduced-dose/volume conditions, whereas this difference was less apparent at high dose/volume (Supplementary Figure S9). Together, the data indicate that co-formulated 4-1BBL can enhance early priming and post-boost CD8 T cell responses, and that reduced-dose/volume conditions reveal a stronger dependence on coordinated antigen and adjuvant delivery than conventional high-dose/high-volume mouse dosing.

### 4-1BBL activity is maintained across antigen and adjuvant RNA-modification states

To test whether 4-1BBL activity depended on the RNA chemistry, PCV-like and control/adjuvant RNAs were tested as unmodified or m1Ψ-modified RNA in the four possible antigen–adjuvant chemistry combinations (Fig. 4A; Supplementary Table S4). Body-weight trajectories were comparable across groups, harm scores were predominantly 0 with only isolated transient increases, and injection-site redness was low and transient. Across RNA-chemistry combinations, spleen weights were numerically higher in 4-1BBL groups than in matched controls (Supplementary Figure S10C).

4-1BBL enhanced polyfunctional CD8 T cell responses across antigen/adjuvant RNA-chemistry combinations, but the apparent strength of the effect differed between tissues and time points. In blood on day 7, the strongest early increase was observed when unmodified antigen mRNA was combined with m1Ψ-modified 4-1BBL mRNA, which was the only comparison reaching statistical significance at this time point (p = 0.036; Fig. 4B; Supplementary Figure S11). In spleen on day 21, 4-1BBL significantly increased CD8 responses in all RNA-chemistry combinations under this fixed-dose comparison, with the fully unmodified antigen–4-1BBL combination reaching the highest median response, corresponding to approximately 24% of live cells being antigen-specific polyfunctional CD8 T cells (Fig. 4C). The day-21 specificity profiles again showed contributions from multiple epitopes (Fig. 4D; Supplementary Figure S12). Total T cell analyses showed that 4-1BBL-containing formulations generally increased the relative proportion of splenic CD8 T cells and shifted CD8 cells toward effector-memory phenotypes (Supplementary Figure S13). These results demonstrate that 4-1BBL activity is not dependent on a single modified/unmodified RNA configuration, although response magnitude is shaped by the broader RNA context.

### 4-1BBL complements antigen-mRNA backbone and antigen protein-design improvements in independent validation studies

Based on the extended-characterization results, which supported co-formulation over on-site mixing under reduced-dose/volume conditions, all three validation studies used co-formulated vaccines administered in a 5-µL injection volume. Three independent validation studies evaluated whether 4-1BBL activity was maintained when combined with additional antigen-mRNA platform improvements (Fig. 5A; Supplementary Figure S14; Supplementary Tables S5–S8). Study 1 benchmarked individual antigen-mRNA backbone, RNA-modification and antigen protein-design changes in the absence of 4-1BBL. Study 2 tested 4-1BBL in combination with the state-of-the-art (SoA) comparator or with individual backbone, RNA-modification or antigen protein-design variants. Study 3 then evaluated multicomponent combinations of 4-1BBL with matched RNA-modification states, antigen-mRNA backbone variants and antigen protein-design variants. Safety and local-reactogenicity assessments across the three validation studies showed no tolerability concerns attributable to the platform variants, with mostly absent or transient harm scores, modest muscle swelling or injection-site redness, and comparable body-weight development across groups (Supplementary Figures S15–S17).

Modified-RNA groups were tested at 2.5 µg total RNA per dose, whereas the corresponding unmodified-RNA groups were tested at 0.5 µg total RNA per dose, based on internal cytokine-profiling data in mouse. Because IL-1β and IL-6 are linked to the inflammatory response after lipid-formulated RNA vaccination, these markers were used to select m1Ψ-modified and unmodified RNA dose levels with comparable systemic cytokine profiles [41]. Consistent with this rationale, serum cytokine profiling in the validation studies showed that all evaluated new platform variants resulted in serum cytokine and chemokine concentrations broadly similar to those observed with the SoA comparator (Supplementary Figures S21–S23).

Day-7 blood peptide-pool analyses showed that early circulating CD8 T cell responses were strongest in the fully unmodified Adj + BB1/PD group, despite the low 0.5 µg total RNA dose (Fig. 5B; Supplementary Figure S28). At day 21, all 4-1BBL-containing combinations produced larger splenic polyfunctional CD8 T cell responses than the state-of-the-art comparator, whereas CD4 T cell responses remained low across cohorts (Fig. 5C; Supplementary Figures S18–S20 and S24–S29). Bootstrap estimates supported reproducible CD8 enhancement for several 4-1BBL-containing combinations in two independent studies (Supplementary Tables S6–S8).

The highest splenic CD8 response was observed with Adj + Mod/BB2/PD at 2.5 µg total RNA. In the unmodified-RNA setting, Adj + BB1/PD nevertheless induced antigen-specific polyfunctional CD8 T cells corresponding to approximately 15% of live splenic cells after only 0.5 µg total RNA per vaccination, of which less than 0.4 µg was antigen mRNA (Supplementary Table S8). Thus, within both RNA-chemistry settings, the strongest CD8 responses were observed when 4-1BBL was combined with antigen-mRNA backbone and antigen protein-design improvements.

## Discussion

In this study, a screen of mRNA-encoded immunomodulators identified 4-1BBL as a molecular adjuvant that consistently enhanced the magnitude and breadth of polyfunctional CD8 T cell responses elicited by a multiepitope mRNA vaccine. The effect was observed during priming and after boosting, across RNA-chemistry and platform-design settings, under reduced-dose/volume conditions and across studies using two in-house-developed LNP formulations, CIL86.M and CIL97. These data support 4-1BBL mRNA as a modular approach to enhance vaccine-induced CD8 T cell responses.

Salao et al. complement these findings by showing that a single polycistronic mRNA encoding an engineered CD8-transmembrane–murine-4-1BBL-extracellular-domain protein, influenza M2 and influenza NP increased M2e-specific CD4 and NP-specific CD8 T cell responses two weeks after boosting, with persistence at three months demonstrated for the CD8 response [22]. Similarly, in our RNA-chemistry comparison, 4-1BBL enhanced polyfunctional CD4 responses in day-7 blood in selected configurations, whereas CD4 enhancement was not consistently detected in day-21 spleen. Together, the studies suggest that 4-1BBL can enhance CD4 responses under some conditions, while its effect is more consistent and sustained for CD8 T cell immunity. Our study extends this principle to a long multiepitope cancer-vaccine-like antigen and assesses CD8 response magnitude and breadth. We demonstrate 4-1BBL activity across priming and post-boost responses, dose and injection-volume conditions, RNA chemistries, antigen-mRNA cap and antigen protein designs, and two LNP formulations, while identifying an advantage of co-formulation over on-site mixing under reduced-dose/volume conditions.

Beyond these differences in immune responses, the two studies used substantially different vaccine architectures. Salao et al. used a T2A-linked polycistronic construct containing a CD8-transmembrane–4-1BBL-extracellular-domain hybrid, whereas our construct encodes endogenous full-length mouse 4-1BBL on a separate mRNA. The hybrid may facilitate compact surface expression but does not reproduce the endogenous ligand and creates a non-native CD8-transmembrane/4-1BBL junction that could hypothetically generate junction-derived peptides presented to T cells. Although 2A-mediated processing can be efficient, both processing and relative protein output can depend on position of the proteins and construct context [23]. This is particularly relevant to personalized cancer vaccines, in which each patient-specific antigen sequence creates a different local RNA and protein context around the 2A element. Consequently, the balance among successful ribosomal skipping and continued translation, uncleaved read-through, and ribosome fall-off could vary between vaccine constructs and would require construct-specific verification. Separate mRNAs avoid coupling antigen and adjuvant translation and allow their doses, RNA chemistries and formulations to be adjusted independently. This does not guarantee equal uptake or expression in vivo, but is adaptable to personalized vaccines in which the antigen sequence changes between patients.

The CD8 bias observed with 4-1BBL is consistent with the known role of 4-1BB signaling in supporting activated T cell survival, cytokine production, expansion and effector function, particularly in CD8 T cells [16,17]. Studies using human immune-cell systems further show that 4-1BBL can strongly co-stimulate T cells and promote bystander activation of CD8 T cells [18,31]. At the same time, the effects of 4-1BB signaling depend on timing and biological setting. Systemic agonistic antibody reinforcement improved mRNA-vaccine-induced CD8 responses when delayed after vaccination, whereas immediate antibody treatment provided little benefit [32]. Separately, TCR-independent 4-1BB signaling has been shown to expand exhausted CD8 T cells while promoting terminal differentiation, highlighting that pathway activation is not uniformly beneficial and depends on the responding cell population [33]. The present approach differs by encoding membrane-associated 4-1BBL as a co-delivered mRNA component, which may restrict co-stimulation temporally and spatially to the site and timing of vaccine delivery and thereby better align ligand expression with antigen presentation. Nevertheless, in the present LNP-mRNA vaccine setting, the kinetics and cellular sources of 4-1BBL expression, the responding immune-cell populations and the relative contributions of direct CD8 co-stimulation, NK-cell involvement and possible APC-mediated effects, including 4-1BBL reverse signaling, remain to be defined [34,35].

The PCV-like construct was designed to model key features of a human personalized multiepitope cancer vaccine, including construct length, antigenic complexity and antigen-class diversity. Although its hybrid mouse–human composition limits direct evaluation in a conventional syngeneic tumor-challenge model, it enabled assessment of CD8 T cell responses across multiple encoded antigen specificities. Antigenic heterogeneity within and between tumors and immunodominance can restrict effective coverage in personalized cancer-vaccine settings [36–40]. Here, 4-1BBL enhanced responses across several encoded specificities rather than only amplifying a single dominant epitope, including detectable responses to the self-antigen Dct/Trp2. Notably, these responses were generated despite the use of a long 3959-nt multiepitope antigen mRNA. This construct length necessarily reduced the RNA dose allocated to each individual encoded antigen segment, most clearly in the low-dose validation experiments, where less than 0.4 µg antigen mRNA was administered per vaccination. These data suggest that 4-1BBL mRNA can broaden CD8 T cell recognition across a personalized-like multiepitope vaccine construct. Future studies should test whether 4-1BBL-mediated broadening of CD8 T cell responses translates into improved antitumor activity in tumor models expressing the relevant antigens.

The serum cytokine data underscore the limitations of circulating IFN-γ as a pharmacodynamic marker in molecular-adjuvant screening. After boosting, circulating IFN-γ may partly reflect an emerging antigen-specific T cell response, particularly when the adjuvant acts by enhancing T cell priming rather than by directly inducing IFN-γ release. In contrast, deliberate systemic IFN-γ induction by an adjuvant can obscure this relationship. Accordingly, the very high IFN-γ concentrations induced by Adjuvant 3 did not translate into stronger adaptive CD8 T cell immunity, whereas the moderate post-boost IFN-γ observed with 4-1BBL was more consistent with its enhanced CD8 T cell response. Because serum cytokine measurements do not define cellular source or causality, IFN-γ should be interpreted in relation to sampling time, induction mechanism and antigen-specific T cell readouts.

Reduced-dose/volume experiments helped reveal the importance of coordinated delivery. Conventional mouse dosing may create locally saturating exposure, allowing separately formulated antigen and adjuvant LNPs to reach overlapping APC populations and masking a benefit of co-formulation. Consistent with this interpretation, on-site mixing was somewhat less effective than co-formulation at reduced dose/volume, and the corresponding post-boost IFN-γ difference was most apparent under these conditions. Co-formulation therefore appears biologically preferable when coordinated antigen and adjuvant delivery is required, consistent with evidence that 4-1BB co-stimulation can be more potent in cis than in trans [19]. However, this approach does not prove co-expression in the same APC, and direct biodistribution and cellular co-expression studies remain needed.

The RNA-chemistry and validation studies showed that 4-1BBL activity was shaped by the broader platform configuration but maintained across the tested settings. Activity was observed with CIL86.M LNP in the initial screen and with CIL97 LNP in subsequent characterization and validation studies, supporting robustness across two in-house-developed APC-transfecting LNP formulations, although the studies were not designed as direct LNP head-to-head comparisons. Importantly, in the validation studies 4-1BBL mRNA replaced antigen mRNA on an equal-mass basis, so CD8 enhancement was observed without increasing total RNA dose or preserving antigen dose with filler RNA. In the second extended characterization study (Figure 4), antigen and adjuvant RNA chemistry varied independently across all four combinations. By contrast, the validation studies evaluated two development-relevant settings: a fully unmodified antigen/adjuvant combination, which had shown the strongest CD8 responses at low dose, and a fully m1Ψ-modified combination, which supported a fivefold higher dose at a comparable level of systemic cytokine induction. The best-performing configurations within both RNA-chemistry settings were the triple-optimized combinations in which the molecular-adjuvant module was combined with antigen-mRNA backbone and antigen protein-design changes: Adj + BB1/PD for unmodified RNA and Adj + Mod/BB2/PD for m1Ψ-modified RNA. These results support the view that 4-1BBL can complement antigen-mRNA backbone and antigen protein-design improvements, although the individual backbone or protein-design changes alone did not consistently enhance responses in the validation studies. A remaining development question is which configuration should be prioritized for further preclinical optimization. If the fivefold higher dose of m1Ψ-modified RNA is considered an appropriate comparison to unmodified RNA based on matched serum cytokine induction, the current immunogenicity data favor the m1Ψ-modified triple-optimized configuration.

Further studies are needed to determine the translational potential of mRNA-encoded 4-1BBL. The present work evaluated species-matched mouse 4-1BBL in immunocompetent mice; human 4-1BBL will require stepwise testing in human-relevant systems because the human ligand forms a canonical trimer, whereas mouse 4-1BBL forms a disulfide-linked dimer [42,43]. Prior work supports potent co-stimulation by cell-associated human 4-1BBL [18], but key questions remain regarding biodistribution, antigen and 4-1BBL expression kinetics, responding cell populations, vaccination schedule, antigen-to-adjuvant ratio and dose. Comparative pharmacology and toxicology should assess whether transient, delivery-linked expression offers a wider therapeutic window than systemic agonistic 4-1BB antibodies.

## Supporting information

Ruotsalainen et al - 4-1BBL supplementary data

## Declarations

## Acknowledgements

We thank Regina Heidenreich, Ines Seitl, Sven Boden, Joske Millecam and Katka Franke for useful scientific discussions. We thank Marius Busche and Nadine Kuttruff for program management.

## Author contributions

Janne Ruotsalainen: Conceptualization, Investigation, Formal analysis, Visualization, Writing – original draft, Writing – review & editing, Project administration. Tim Sonntag: Conceptualization, Methodology, Resources, Writing – review & editing. Martina Barends Cabello: Conceptualization, Methodology, Resources, Writing – review & editing. Jörg Braun: Conceptualization, Methodology, Resources, Writing – review & editing. Vusala Ibrahimova: Methodology, Resources. Raphaela Semper: Conceptualization, Methodology, Resources, Writing – review & editing. Ronja Bick: Investigation, Formal analysis, Visualization, Writing – review & editing. Karlotta Bosch: Investigation, Formal analysis, Visualization. Regina Pfeiffer: Investigation, Formal analysis, Visualization. Hannah Fahrion: Investigation, Formal analysis, Visualization. Clarissa Reinbott: Investigation, Formal analysis, Visualization. Manuel Göpferich: Formal analysis, Writing – review & editing. Frederic Lehmann: Supervision, Writing – review & editing. Markus Zettl: Supervision, Writing – review & editing.

## Funding

This work was funded by CureVac SE.

## Data availability

The data supporting the findings of this study are not publicly available because they contain confidential and proprietary information. Reasonable requests for access to the data should be directed to the corresponding author and will be considered subject to applicable confidentiality, intellectual-property, institutional, and legal restrictions, including approval by the relevant institutional data custodian or rights holder.

## Competing interests

All authors were employees of CureVac SE during the conduct of the work and may hold company shares or stock options.

## Ethics approval

Animal studies were conducted in compliance with applicable German and European ethical requirements. Studies were authorized by the Regierungspräsidium Tübingen under approvals SYN 03/23 ErgM 53 (RPT0350-9185-75/34/114), SYN 08/25 ÄA 15 (RPT0350-9185-16/62/23), SYN 08/25 ÄA 19 (RPT0350-9185-16/62/33), SYN 12/25 ErgM 01 (RPT0350-9185-75/32/4), SYN 12/25 ErgM 02 (RPT0350-9185-75/32/6) and SYN 12/25 ErgM 03 (RPT0350-9185-75/32/8). The studies used female C57BL/6 mice and included monitoring of body weight, clinical observations and local injection-site reactogenicity throughout the experimental period.

## Supplementary Methods

### Sample preparation for splenocytes and whole blood

Spleens were collected at study termination on day 21 and processed into single-cell suspensions according to the internal splenocyte-isolation procedure, including red-blood-cell lysis and filtration through a 70-µm cell strainer. Cells were counted using a CellacaMX high-throughput automated cell counter with the splenocyte AOPI program. Fresh whole blood was collected into EDTA-coated tubes on day 7 immediately before the second immunization and transferred for same-day processing. Erythrocytes were lysed using red-blood-cell lysis buffer, with an additional lysis step performed when pellets remained visibly red. After washing, leukocytes were distributed into stimulation plates.

Fresh splenocyte and whole-blood samples were restimulated ex vivo with the indicated peptide stimuli, peptide pools, DMSO vehicle control or PMA/ionomycin positive control in α-MEM complete medium. Stimulation mixes contained anti-CD28 and fluorophore-labeled anti-CD107a, both used during stimulation at 1:400 dilution. Samples were incubated for 1 h at 37°C, followed by addition of GolgiPlug diluted 1:200 and a further 5h incubation at 37°C. After stimulation, medium was exchanged, and plates were stored overnight at 4°C protected from light before staining.

After restimulation, splenocyte and whole-blood samples were stained using the same flow-cytometry workflow. Cells were first stained with LIVE/DEAD Fixable Aqua viability dye together with Fc block, followed by surface staining for CD62L, CD8, Thy1.2, CD44 and CD4 (see antibodies and fluorophores in the table below). Cells were then fixed and permeabilized with Cytofix/Cytoperm and stained intracellularly for IFN-γ and TNF. CD107a antibody was included during ex vivo stimulation. After final washes, cells were resuspended in PBE buffer (1× DPBS, 0.5% BSA, 2 mM EDTA) and acquired by flow cytometry.

### Peptides and ex vivo restimulation

Blood and splenocyte samples were restimulated with peptide pools or individual peptides representing the PCV-like antigen components, with study-specific peptide libraries used. All 15-mer libraries used a 4-amino-acid shift between adjacent peptides, corresponding to an 11-amino-acid overlap, and all 22-mer libraries likewise used a 4-amino-acid shift, corresponding to an 18-amino-acid overlap. The molecular-adjuvant screening study and the two extended-discovery studies used a condensed restimulation panel, comprising PADRE, long (29-mer) peptides representing the ten B16-derived antigen components, hereafter referred to as the decatope, 15-mer-overlapping MAGE-A3 and PSMA (Fragment 2) TAA-fragment libraries, 15-mer-overlapping NOP peptide pools and the Zbtb41 peptide. In the extended-discovery experiments, Pbk was also included in the decatope panel. The later validation experiments used an expanded restimulation panel in which the TAA and NOP libraries were updated mainly to longer 22-mer libraries, supplemented where needed with 9-mer or 15-mer peptides, to improve coverage of potential CD4 T-cell responses while retaining CD8-oriented short-peptide content.

Across studies, individual B16-derived peptide stimuli such as Pmel, Dct, Obsl1, Atp11a, Trp1 and, where applicable, Pbk were used for splenocyte restimulation at 5 µg/mL per peptide. MAGE-A3, PSMA, NOP and other pooled peptide libraries were used at 1 µg/mL per peptide. For the validation-experiment splenocyte analysis, selected Pmel, Dct and Trp1 stimuli combined matching long peptides with 9-mer peptides, whereas pooled B16-derived peptides, NOP and TAA libraries captured the remaining antigen classes. DMSO served as the vehicle control stimuli for splenocytes in all experiments and was normalized to the highest DMSO concentration present in the peptide libraries. Accordingly, PMA/ionomycin always served as a positive-control stimulation at final concentrations of 5 ng/mL PMA and 500 ng/mL ionomycin.

For day-7 whole-blood analyses in the extended-discovery and validation experiments, peptide stimuli were condensed into two broad pools to reduce blood-volume requirements. The first pool contained B16 decatope-related peptides, whereas the second pool contained TAA-fragment, NOP and PADRE stimuli. The exact peptide composition differed between the extended-discovery and validation phases according to the library versions described above.

### Flow-cytometry antibody panel and acquisition settings

| **Marker** | **Fluorochrome** | **Clone** | **Supplier** | **Catalog number** | **Dilution/use** |
|---|---|---|---|---|---|
| CD107a | BV421 | 1D4B | BioLegend | 121618 | 1:400; added during ex vivo stimulation |
| Viability | LIVE/DEAD Fixable Aqua | n/a | Thermo Fisher/Invitrogen | L34966A | 1:1000 |
| CD44 | BV605 | IM7 | BioLegend | 103047 | 1:200 |
| CD4 | BV786 | RM4-5 | BD Biosciences | 563727 | 1:400 |
| CD8 | PerCP-Cy5.5 | 53-6.7 | Invitrogen | 45-0081-82 | 1:100 |
| TNF | PE | MP6-XT22 | Invitrogen | 12-7321-82 | 1:400 |
| CD62L | PE-Dazzle594 | MEL-14 | BioLegend | 104448 | 1:100 |
| IFN-γ | APC | XMG1.2 | BD Biosciences | 554413 | 1:200 |
| Thy1.2 | Alexa Fluor 700 | 53-2.1 | BioLegend | 140324 | 1:200 |

Samples were acquired on BD LSRFortessa or BD FACSymphony A3 flow cytometers. Instrument voltages were adjusted according to the experimental setup. Compensation was performed using UltraComp eBeads single-stain controls together with the appropriate unstained and viability controls.

