## Supplementary material for "mRNA-encoded 4-1BBL enhances the magnitude and breadth of CD8 T cell responses to a multiepitope cancer vaccine": Ruotsalainen et al - 4-1BBL supplementary data

| # | Treatment group | Antigen mRNA (µg) | Antigen: Adj molar ratio | Total RNA (µg) | Admin. route | Injection volume (µL) | mice |
|---|---|---|---|---|---|---|---|
| 1 | m1Ψ-modified PCV-like antigen mRNA + non-translatable eGFP RNA | 5 | NA | 10 | i.m. | 20 | 7 |
| 2 | m1Ψ-modified PCV-like antigen mRNA + non-translatable eGFP RNA + Adjuvant 1 | 5 | 1:1 | 10 | i.m. | 20 | 7 |
| 3 | m1Ψ-modified PCV-like antigen mRNA + non-translatable eGFP RNA + Adjuvant 2 | 5 | 1:1 | 10 | i.m. | 20 | 7 |
| 4 | m1Ψ-modified PCV-like antigen mRNA + non-translatable eGFP RNA + Adjuvant 3 | 5 | 1:1 | 10 | i.m. | 20 | 7 |
| 5 | m1Ψ-modified PCV-like antigen mRNA + non-translatable eGFP RNA + Adjuvant 4 | 5 | 1:1 | 10 | i.m. | 20 | 7 |
| 6 | m1Ψ-modified PCV-like antigen mRNA + non-translatable eGFP RNA + 4-1BBL | 5 | 1:1 | 10 | i.m. | 20 | 7 |
| Total number of mice | | | | | | | 42 |

**Supplementary Table S1. Treatment groups and RNA composition for molecular-adjuvant screening study E02 related to Figures 1 and 2.**

Female C57BL/6 mice (8–9 weeks old; n = 7 per group) were immunized intramuscularly in the tibialis anterior muscle on days 0, 7, and 14 with 10 µg CIL86.M LNP-mRNA in a 20-µL injection. All formulations contained 5 µg m1Ψ-modified PCV-like antigen mRNA and 5 µg unmodified RNA. The no-adjuvant control contained 5 µg non-translatable eGFP RNA. In the molecular-adjuvant groups, unmodified candidate-adjuvant mRNA was included at a 1:1 molar ratio to antigen mRNA, and the non-translatable eGFP RNA amount was adjusted to match the total and unmodified RNA doses across groups. The 4-1BBL formulation contained 1.516 µg unmodified mouse 4-1BBL mRNA and 3.484 µg non-translatable eGFP RNA. eGFP, enhanced green fluorescent protein; i.m., intramuscular; LNP, lipid nanoparticle; NA, not applicable.

| Material | Quality attribute | Acceptance criterion |
| --- | --- | --- |
| **Drug substance (RNA)** | mRNA integrity (HPLC CutPeak) | ≥55% |
| | Identity check (CDS) | Passed |
| **Drug product (LNP-mRNA)** | mRNA content | 0.50–0.70 g/L |
| | Encapsulation efficiency | ≥90% |
| | Particle size | 90–130 nm |
| | Polydispersity Index (PDI) | <0.2 |

**Supplementary Table S2. Drug-substance and drug-product release criteria for RNA and LNP-mRNA formulations used across the studies.**
The table summarizes the acceptance criteria for drug substance (RNA) and drug product (LNP-mRNA) production. Drug-substance criteria comprised mRNA integrity by HPLC CutPeak and confirmation of coding-sequence identity. Drug-product criteria comprised mRNA content, encapsulation efficiency, particle size and Polydispersity Index (PDI). CDS, coding sequence; HPLC, high-performance liquid chromatography; LNP, lipid nanoparticle.

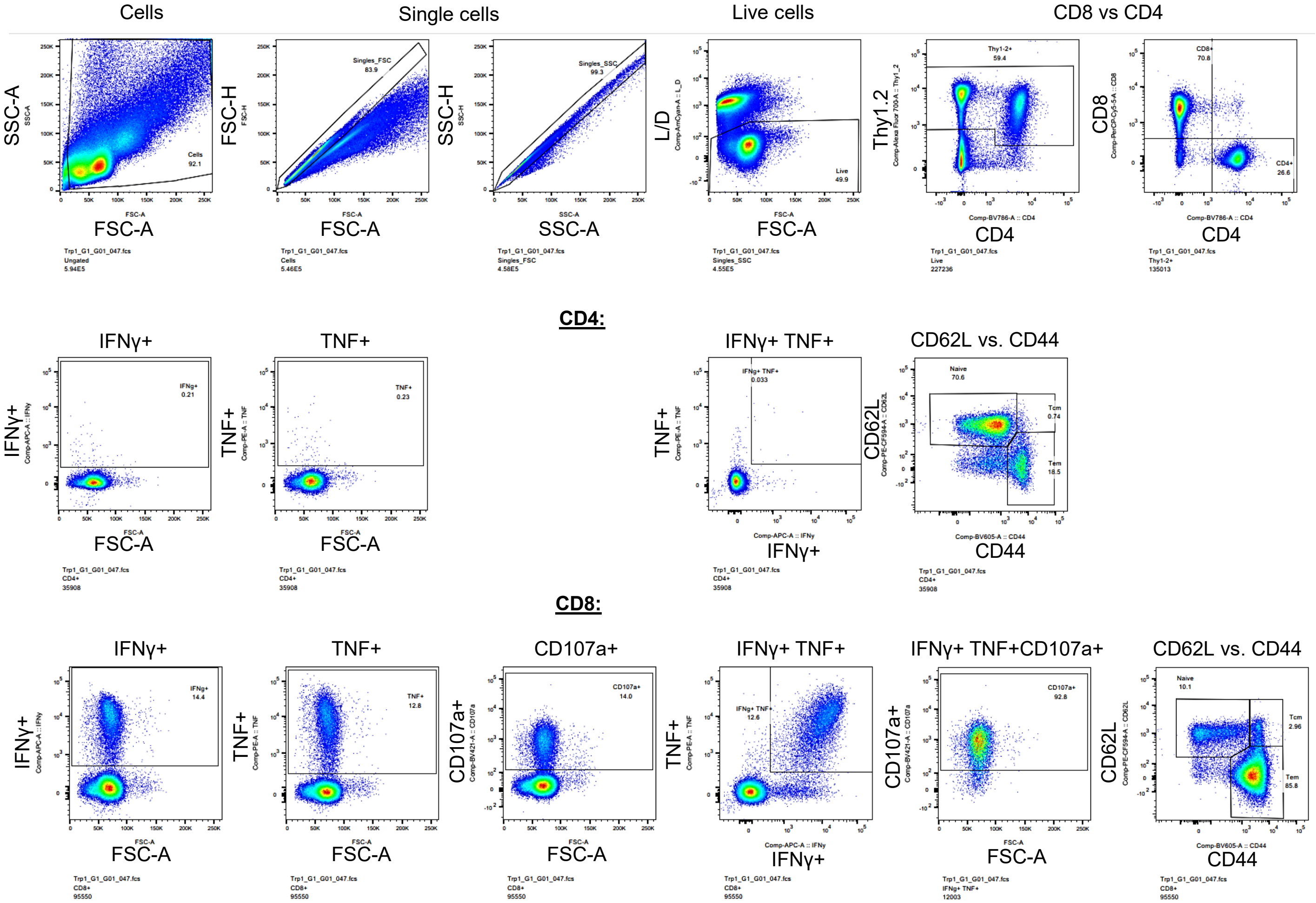



**Supplementary Figure S1. Representative flow-cytometry gating strategy for detection of antigen-specific polyfunctional CD8 and CD4 T cell responses across the studies.**

Representative plots show the sequential gating of cells, singlets, viable cells, and CD8+ or CD4+ T cell subsets, followed by identification of antigen-responsive cells after ex vivo peptide restimulation. Polyfunctional CD8+ T cells were defined as IFN-γ+TNF+CD107a+ cells and polyfunctional CD4+ T cells as IFN-γ+TNF+ cells among live cells. The example shown is from splenocytes of a representative mouse in the Adj+BB1/PD group in validation Study 3 following Trp1-peptide stimulation. The same gating hierarchy was applied throughout the immunogenicity studies. Adj, 4-1BBL molecular adjuvant; BB1, M6 Cap RNA-backbone variant; PD, LAMP1 SP protein-design variant; TNF, tumor necrosis factor.

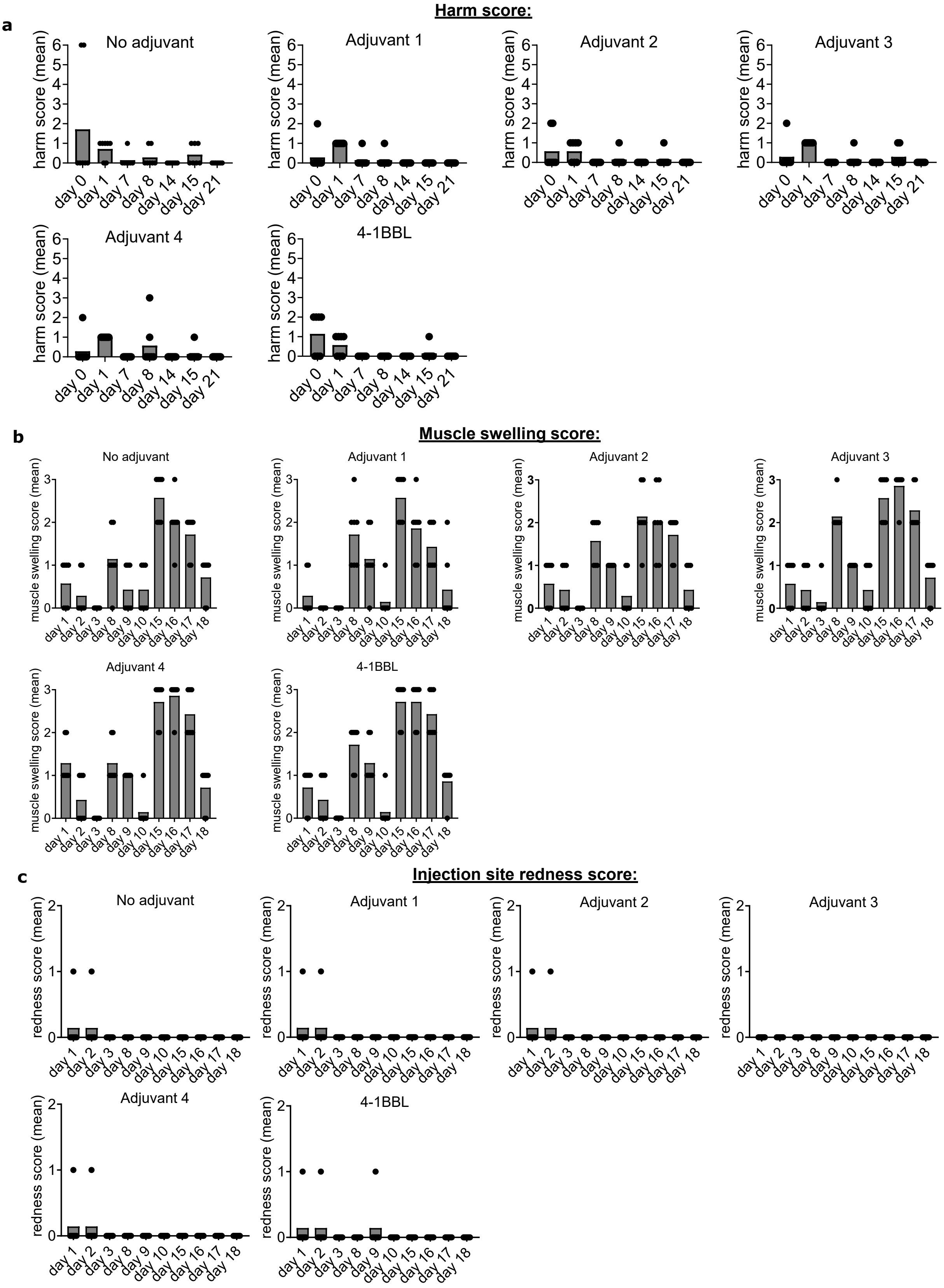


**Supplementary Figure S2. Tolerability and local reactogenicity in molecular-adjuvant screening study (related to Figure 1)**
Female C57BL/6 mice (8–9 weeks old; n = 7 per group) were immunized intramuscularly on days 0, 7, and 14 with dose-matched LNP formulations containing PCV-like antigen mRNA with or without candidate molecular-adjuvant mRNA. The injected leg was alternated between immunizations: left on day 0, right on day 7, and left on day 14. (**a**) Harm score (0, no symptoms; 8, severe symptoms requiring euthanasia). At 30 min after the first immunization (day 0), the 4-1BBL group had the highest scores among the molecular-adjuvant groups (maximum score, 2; four mice), whereas the two animals with the poorest fitness were in the no-adjuvant control group. The rapid onset and occurrence in control animals suggest that anesthesia, rather than the molecular adjuvant, may have contributed to these acute findings. (**b**) Blinded muscle-swelling score of the injected leg (0, none; 1, slight; 2, strong; 3, very strong); the contralateral leg scored 0 throughout. Swelling increased after successive immunizations, and recovery after the third dose was modestly delayed in the Adjuvant 3, Adjuvant 4, and 4-1BBL groups. (**c**) Blinded injection-site redness score (0, normal; 1, moderately red; 2, red). Data are shown for the most recently injected leg (days 1–3, left; days 8–10, right; days 15–18, left). Redness remained comparable to the no-adjuvant control across all molecular-adjuvant groups. LNP, lipid nanoparticle.

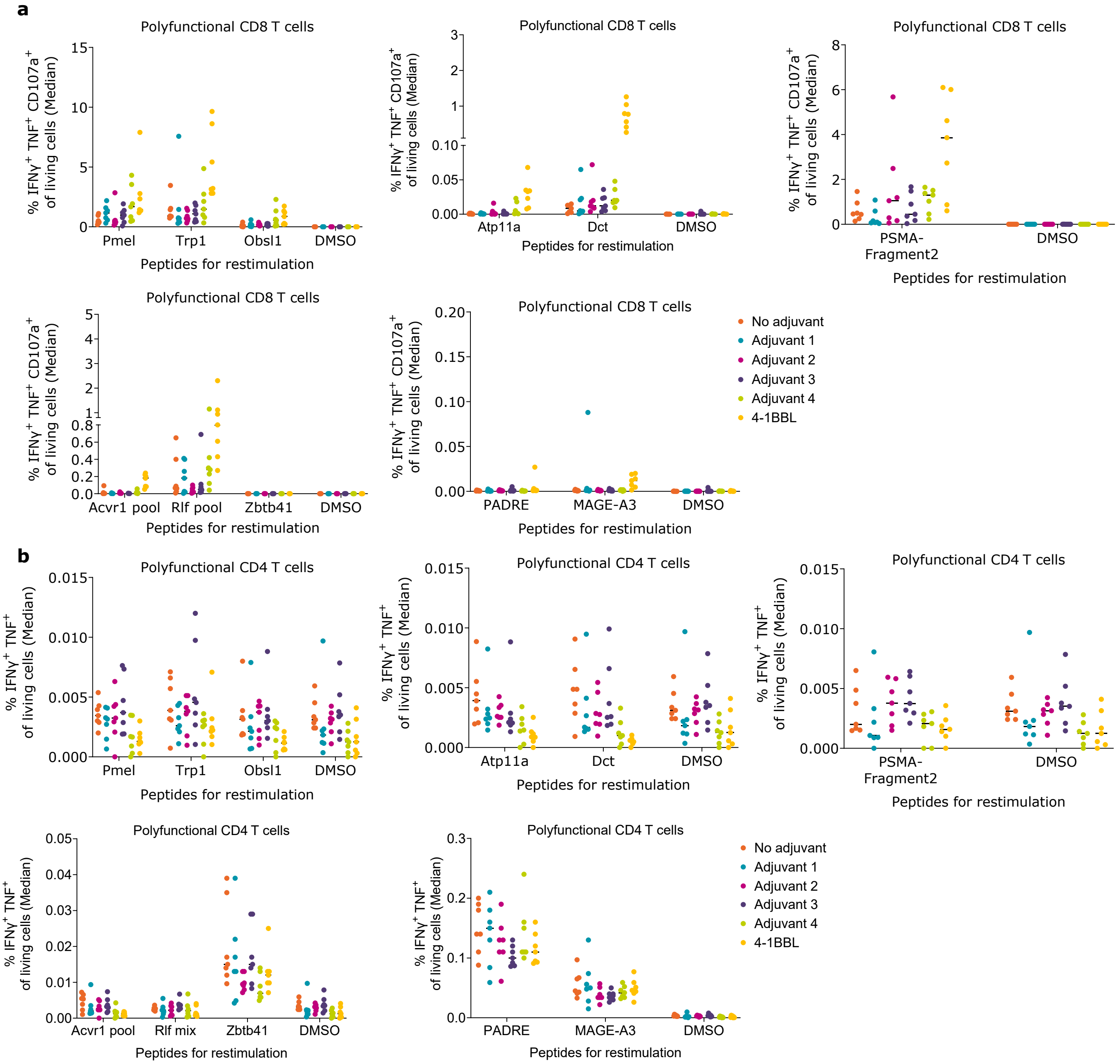


**Supplementary Figure S3. Individual antigen-specific CD8 and CD4 T cell responses underlying the breadth analysis in Figure 1.**
The experimental design and treatment groups are described in Figure 1. Female C57BL/6 mice (8–9 weeks old; n = 7 per group) were immunized intramuscularly on days 0, 7, and 14 with dose-matched CIL86.M LNP formulations containing PCV-like antigen mRNA and non-translatable eGFP RNA. The molecular-adjuvant groups additionally contained one of four comparator candidate mRNAs (Adjuvants 1–4) or 4-1BBL mRNA, with the eGFP RNA amount adjusted to match the total and unmodified RNA doses across groups. The injected leg was alternated between immunizations: left on day 0, right on day 7, and left on day 14. On day 21, splenocytes were restimulated ex vivo with the indicated individual peptides or peptide pools; DMSO served as the vehicle control. (**a**) Polyfunctional antigen-specific CD8 T cells, defined as IFN-$\gamma^+$TNF$^+$CD107a$^+$ cells among live cells. (**b**) Polyfunctional antigen-specific CD4 T cells, defined as IFN-$\gamma^+$TNF$^+$ cells among live cells. Each symbol represents one mouse. Dct, dopachrome tautomerase; DMSO, dimethyl sulfoxide; eGFP, enhanced green fluorescent protein; IFN, interferon; LNP, lipid nanoparticle; NOP, novel open-reading-frame-derived peptide; PADRE, synthetic CD4 helper epitope; TAA, tumor-associated antigen; TNF, tumor necrosis factor.

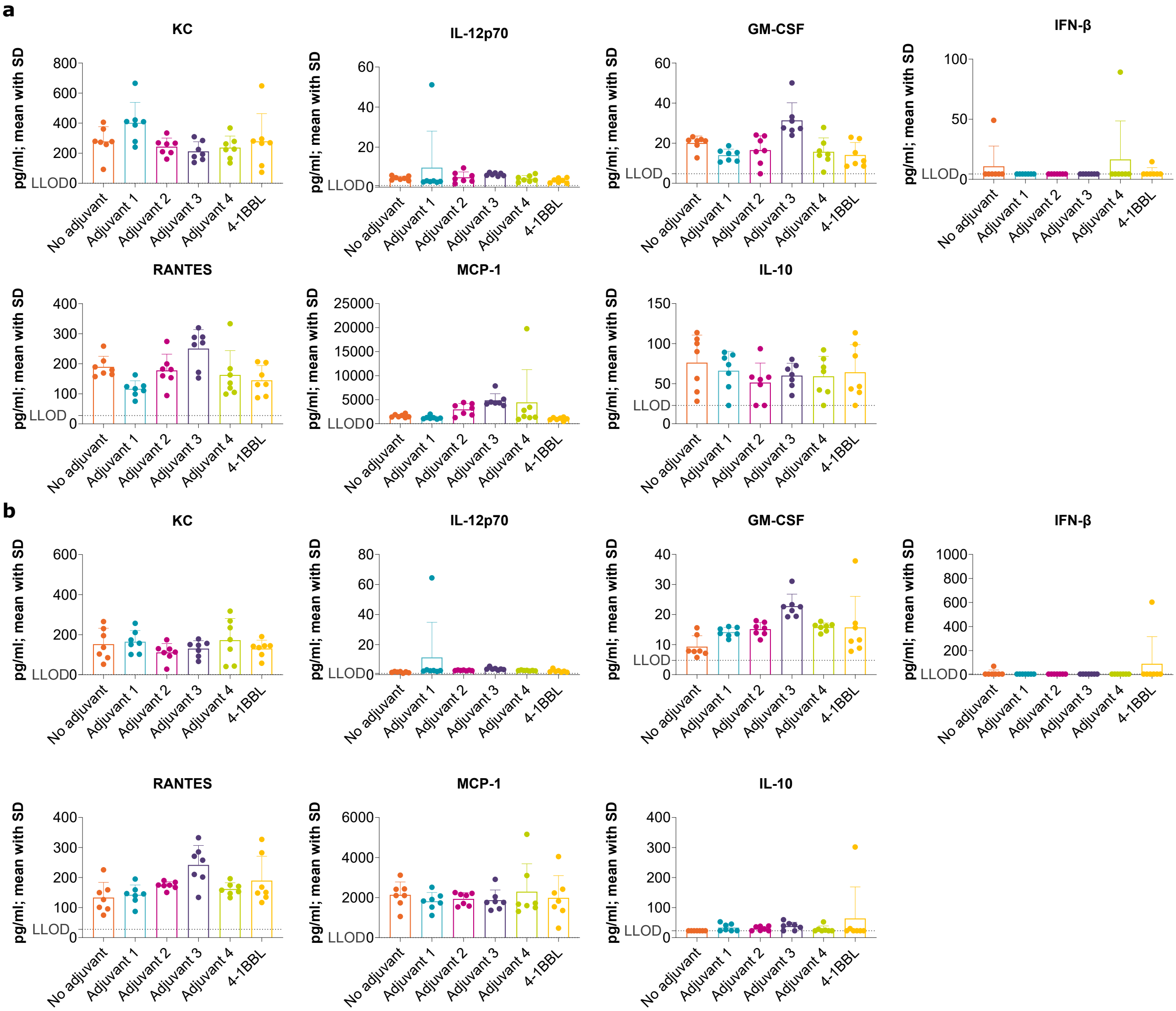


**Supplementary Figure S4. Additional serum cytokine and chemokine profiles in the molecular-adjuvant screening study (related to Figure 2)**

The experimental design and treatment groups are described in Figure 1. Serum was collected (**a**) 8 h after the first immunization and (**b**) 18 h after the second immunization. KC (CXCL1), IL-12p70, GM-CSF, IFN-β, RANTES (CCL5), MCP-1 (CCL2), and IL-10 concentrations were quantified using the LEGENDplex Mouse Anti-Virus Response Panel. For cytokine data, values at or below the lower limit of detection (LOD) were plotted at the LOD; the LOD is indicated on the y-axis. Together with the analytes presented in Figure 2, these measurements comprise the complete cytokine-panel dataset. Each symbol represents one mouse; bars show the mean with SD. CCL, C-C motif chemokine ligand; CXCL, C-X-C motif chemokine ligand; GM-CSF, granulocyte–macrophage colony-stimulating factor; IFN, interferon; IL, interleukin; MCP-1, monocyte chemoattractant protein 1; RANTES, regulated on activation, normal T cell expressed and secreted.

| # | Group description | 4-1BBL mRNA | Antigen mRNA m1Ψ | Adj. mRNA m1Ψ | Onsite mixing or co-form. | PCV-like dose | m4-1BBL mRNA dose | Total dose (µg) and volume (µL) | N= |
| --- | --- | --- | --- | --- | --- | --- | --- | --- | --- |
| 1 | Control: *high* dose/volume, co-formulation | No | Yes | NA | Co-formulation | 5 µg | NA | **10 µg in 20 µL**<br><br>(missing mass topped up with non-translatable eGFP RNA) | 6 |
| 2 | Control: *high* dose/volume, on-site mixing | No | | | On-site mixing | | NA | | |
| 3 | Full 4-1BBL vaccine: *high* dose/volume, co-formulation | Yes | | No | Co-formulation | | 1:1 molar | | |
| 4 | Full 4-1BBL vaccine: *high* dose/volume, on-site mixing | Yes | | | On-site mixing | | 1:1 molar | | |
| 5 | Control: **low** dose/volume, co-formulation | No | | NA | Co-formulation | 0.5 µg | NA | **1 µg in 5 µL**<br><br>(missing mass topped up with non-translatable eGFP RNA) | |
| 6 | Control: **low** dose/volume, on-site mixing | No | | | On-site mixing | | NA | | |
| 7 | Full 4-1BBL vaccine: **low** dose/volume, co-formulation | Yes | | No | Co-formulation | | 1:1 molar | | |
| 8 | Full 4-1BBL vaccine: **low** dose/volume, on-site mixing | Yes | | | On-site mixing | | 1:1 molar | | |

**Supplementary Table S3. Treatment groups and formulation design for the dose- and injection-volume comparison in the first extended-characterization study (related to Figure 3).**

The table summarizes the eight treatment groups used in Figure 3 (n = 6 mice per group). High-dose/volume groups received 10 µg of total RNA in 20 µL, including 5 µg m1Ψ-modified PCV-like antigen mRNA; low-dose/volume groups received 1 µg of total RNA in 5 µL, including 0.5 µg of the antigen mRNA. Full 4-1BBL vaccines additionally contained unmodified mouse 4-1BBL mRNA at a 1:1 molar ratio to antigen mRNA (1.516 µg at the high dose and 0.1516 µg at the low dose), whereas control formulations contained no 4-1BBL mRNA. Non-translatable, unmodified eGFP RNA was used to match the total, modified and unmodified RNA doses across groups. At each dose/volume, the RNA components were either co-formulated before LNP production or formulated separately and mixed immediately before injection. 4-1BBL, 4-1BB ligand; eGFP, enhanced green fluorescent protein; LNP, lipid nanoparticle; m1Ψ, N1-methylpseudouridine; NA, not applicable.

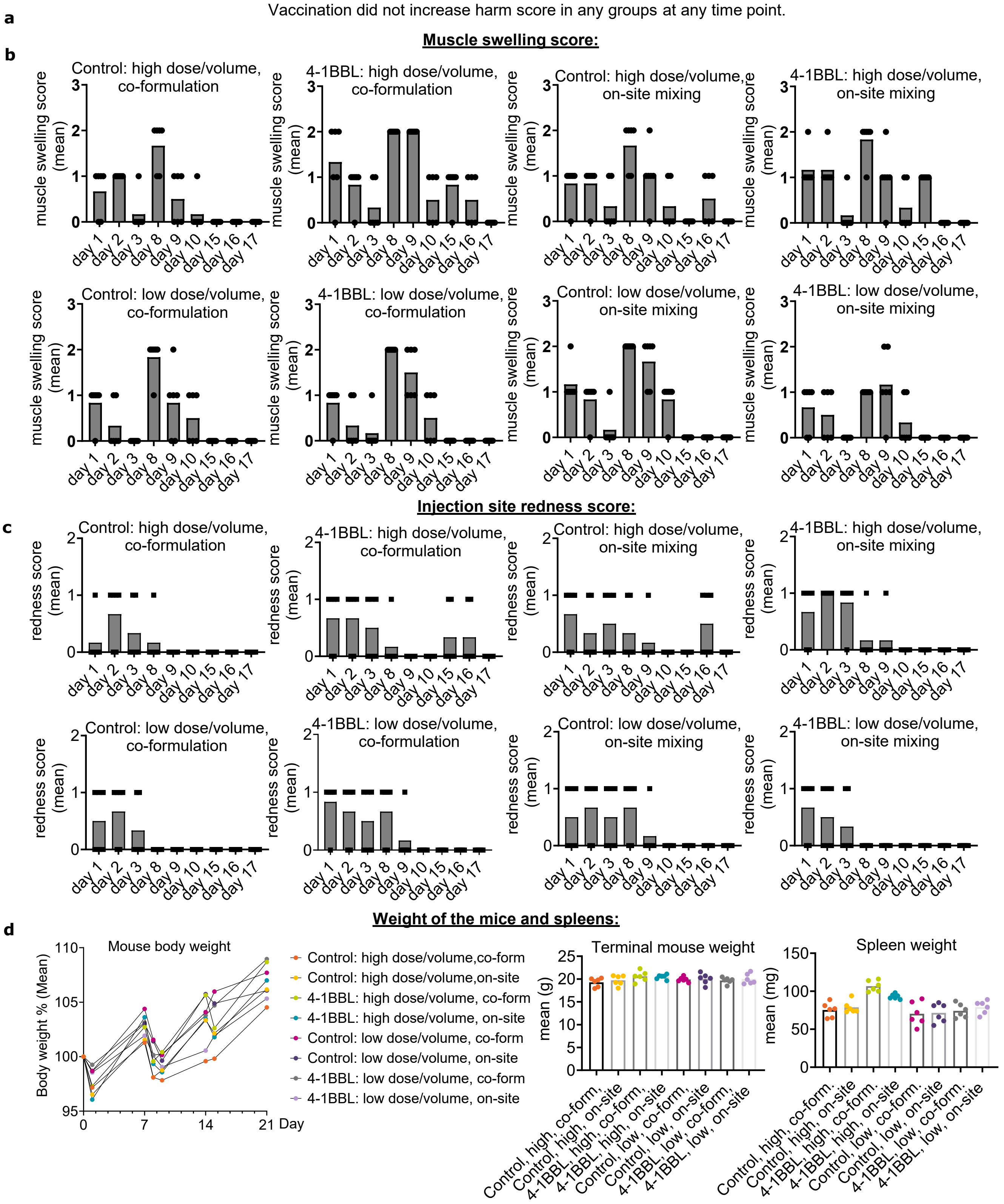



**Supplementary Figure S5. Additional tolerability, local-reactogenicity, and body-weight data for the first extended-characterization study (related to Figure 3).**

Female C57BL/6 mice (8–9 weeks old; n = 6 per group) were immunized intramuscularly in the tibialis anterior muscle on days 0, 7, and 14 with the CIL97 LNP formulations described in Figure 3 and Supplementary Table S3. The injected leg was alternated between immunizations: left on day 0, right on day 7, and left on day 14. (**a**) Harm scores (0, no symptoms; 8, severe symptoms requiring euthanasia) assessed on days 0, 1, 7, 8, 14, 15, and 21 remained 0 in all mice. (**b**) Blinded muscle-swelling scores (0, none; 1, slight; 2, strong; 3, very strong) for the injected leg on days 1–3, 8–10, and 15–17. Swelling was transient in all groups; the high-dose/volume co-formulated 4-1BBL group showed numerically greater swelling than its matched control. The contralateral leg scored 0 throughout. (**c**) Blinded injection-site redness scores (0, normal; 1, moderately red; 2, red) on the same post-immunization days. Redness was low and transient across groups. (**d**) Mean body weight relative to baseline during the study, terminal body weight, and spleen weight on day 21. Body weights were comparable across groups throughout the study and at termination; spleen weights were numerically higher in the 4-1BBL groups, with the largest difference in the high-dose/volume co-formulated group. For longitudinal body weight, lines connect group means. For terminal body and spleen weights, each symbol represents one mouse and bars show the mean. 4-1BBL, 4-1BB ligand; LNP, lipid nanoparticle; SD, standard deviation.

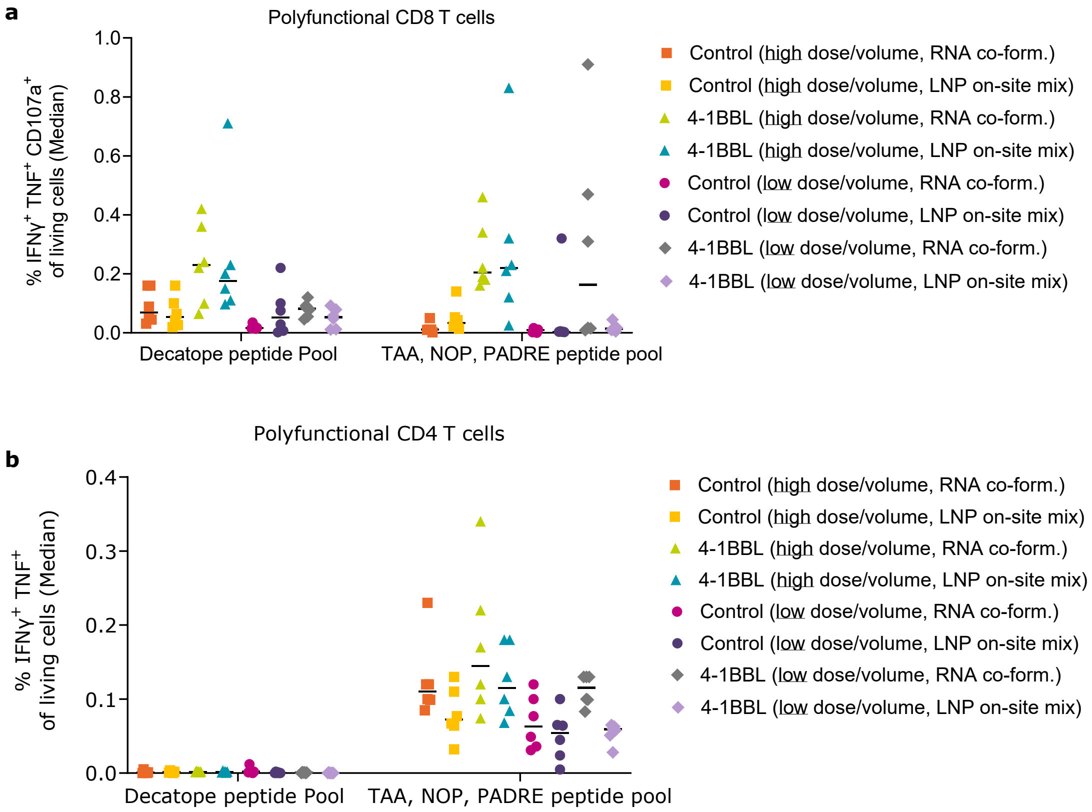


**Supplementary Figure S6. Peptide-pool-specific T cell responses in blood after a single immunization in the first extended-characterization study (related to Figure 3).**
Female C57BL/6 mice (8–9 weeks old; n = 6 per group) were immunized intramuscularly on days 0, 7 and 14 with the CIL97 LNP formulations described in Figure 3. The injected leg was alternated between immunizations: left on day 0, right on day 7, and left on day 14. High-dose/volume groups received 10 µg total RNA in 20 µL, whereas low-dose/volume groups received 1 µg total RNA in 5 µL. Matched control formulations contained PCV-like antigen and non-translatable eGFP RNA; 4-1BBL formulations contained antigen, mouse 4-1BBL, and dose-matching non-translatable eGFP RNA. The RNA components were either co-formulated before LNP production or formulated separately and mixed immediately before injection. Blood was collected on day 7, immediately before the second immunization, and leukocytes were restimulated ex vivo with the decatope peptide pool or the combined TAA, NOP, and PADRE peptide pool. (**a**) Polyfunctional antigen-specific CD8 T cells, defined as $\text{IFN-}\gamma^{+}\text{TNF}^{+}\text{CD107a}^{+}$ cells among live cells. (**b**) Polyfunctional antigen-specific CD4 T cells, defined as $\text{IFN-}\gamma^{+}\text{TNF}^{+}$ cells among live cells. Each symbol represents one mouse; horizontal lines indicate medians. 4-1BBL, 4-1BB ligand; eGFP, enhanced green fluorescent protein; IFN-γ, interferon gamma; LNP, lipid nanoparticle; NOP, novel open-reading-frame-derived peptide; PADRE, synthetic CD4 helper epitope; TAA, tumor-associated antigen; TNF, tumor necrosis factor.

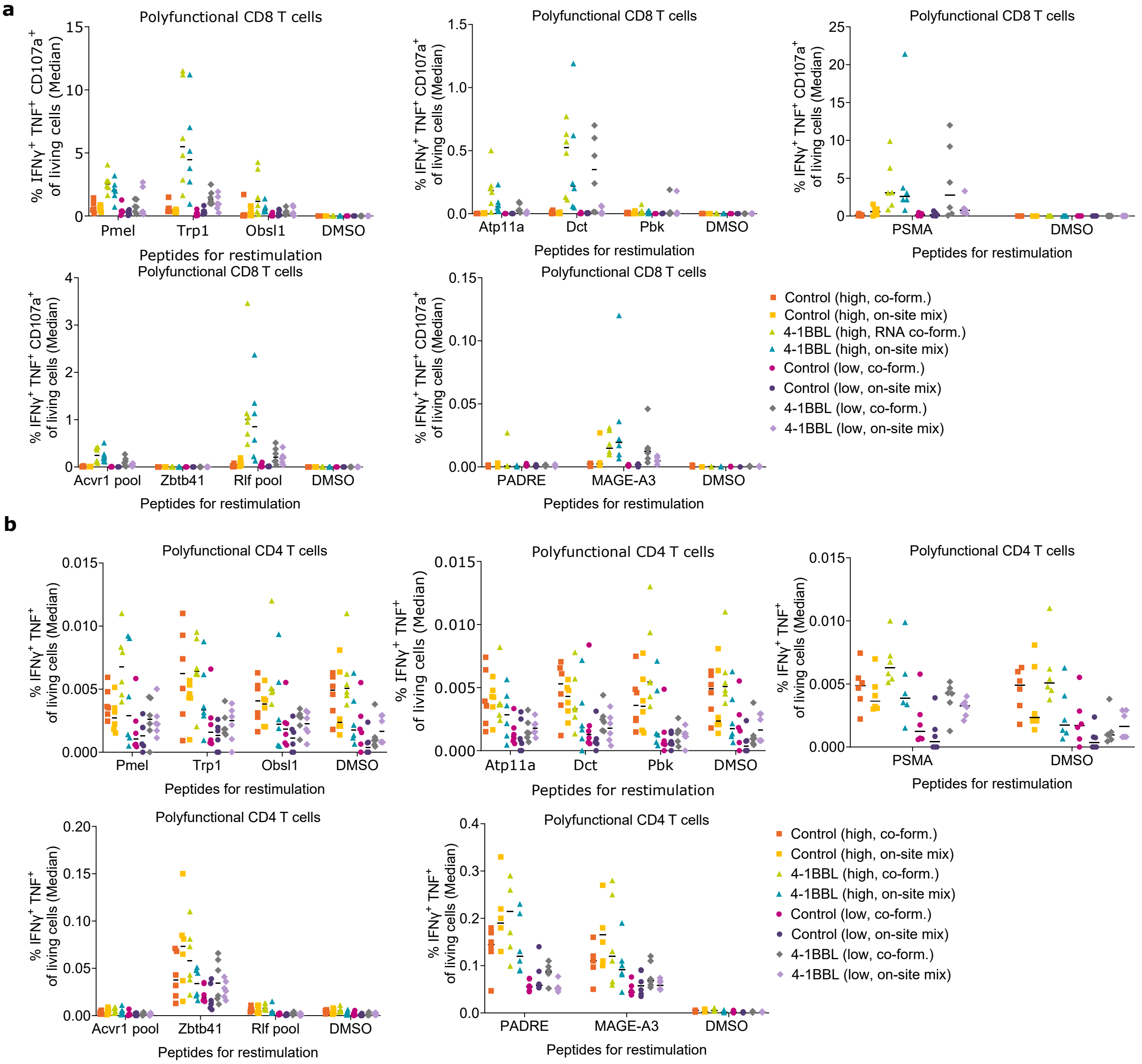


**Supplementary Figure S7. Individual antigen-specific splenic CD8 and CD4 T cell responses in the first extended-characterization study (related to Figure 3).**

Female C57BL/6 mice (8–9 weeks old; n = 6 per group) were immunized intramuscularly on days 0, 7, and 14 with the CIL97 LNP formulations described in Figure 3. The injected leg was alternated between immunizations: left on day 0, right on day 7, and left on day 14. High-dose/volume groups received 10 µg total RNA in 20 µL, whereas low-dose/volume groups received 1 µg total RNA in 5 µL. Matched control formulations contained PCV-like antigen and non-translatable eGFP RNA; 4-1BBL formulations contained antigen, mouse 4-1BBL, and dose-matching non-translatable eGFP RNA. The RNA components were either co-formulated before LNP production or formulated separately and mixed immediately before injection. On day 21, splenocytes were restimulated ex vivo with the indicated individual decatope, TAA-fragment, or NOP peptides or peptide pools; DMSO served as the vehicle control. (**a**) Polyfunctional antigen-specific CD8 T cells, defined as $IFN\text{-}\gamma^+TNF^+CD107a^+$ cells among live cells. (**b**) Polyfunctional antigen-specific CD4 T cells, defined as $IFN\text{-}\gamma^+TNF^+$ cells among live cells. Each symbol represents one mouse; horizontal lines indicate medians. 4-1BBL, 4-1BB ligand; DMSO, dimethyl sulfoxide; eGFP, enhanced green fluorescent protein; IFN-γ, interferon gamma; LNP, lipid nanoparticle; NOP, novel open-reading-frame-derived peptide; PADRE, synthetic CD4 helper epitope; TAA, tumor-associated antigen; TNF, tumor necrosis factor.

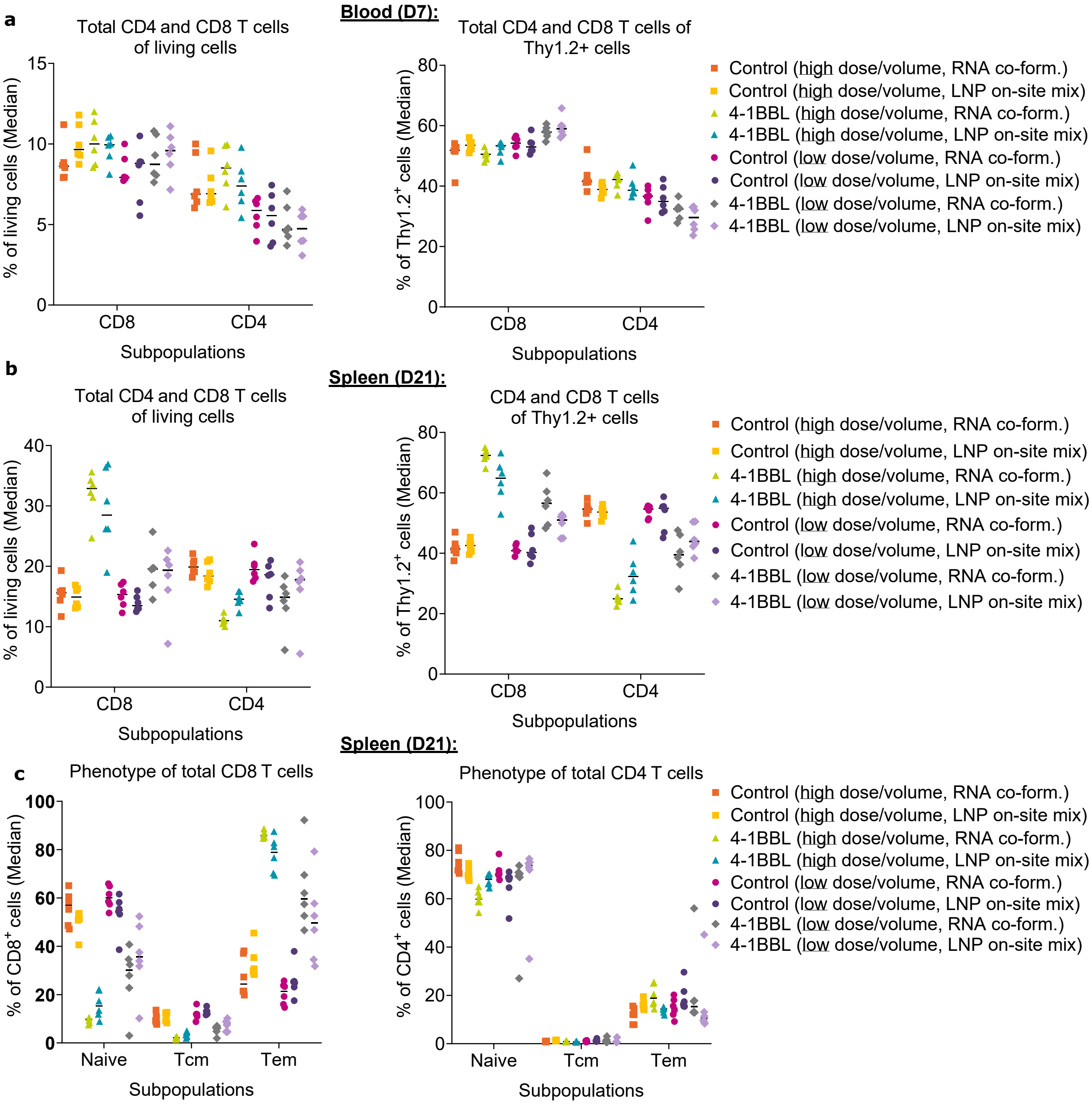


**Supplementary Figure S8. Total T cell frequencies and differentiation phenotypes in the first extended-characterization study (related to Figure 3).**
The experimental design and treatment groups are described in Figure 3 and Supplementary Table S3. Total T cell populations were assessed by flow cytometry and shown irrespective of antigen specificity. (**a**) Frequencies of CD8 and CD4 T cells among live cells and among Thy1.2+ T cells in blood collected on day 7 before the second immunization; measurements were obtained from the decatope-peptide pool stimulated samples. (**b**) Corresponding CD8 and CD4 T cell frequencies in spleen on day 21, measured in DMSO-restimulated samples. (**c**) Differentiation phenotype of total splenic CD8 and CD4 T cells on day 21, classified as naïve (CD44−CD62L+), central memory (Tcm; CD44+CD62L+), or effector memory (Tem; CD44+CD62L−). Compared with matched controls, 4-1BBL-containing formulations increased the relative proportion of splenic CD8 T cells and reduced the proportion of CD4 T cells (out of live and out of T cells), with a shift of CD8 T cells from naïve and Tcm toward Tem phenotypes that was most evident after co-formulation. Each symbol represents one mouse; horizontal lines indicate medians. DMSO, dimethyl sulfoxide; LNP, lipid nanoparticle; Tcm, central-memory T cell; Tem, effector-memory T cell; Thy1.2, thymocyte differentiation antigen 1.2.

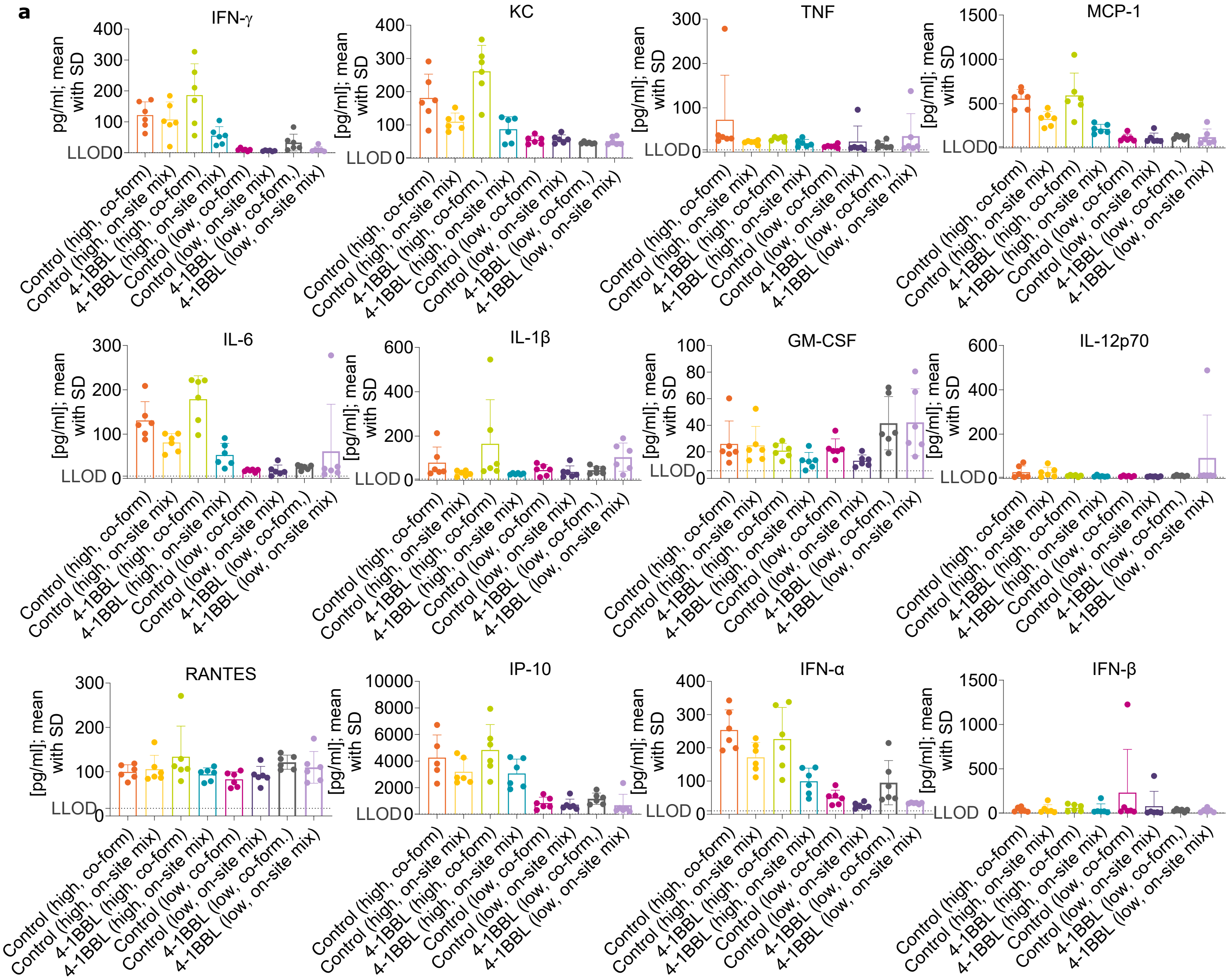


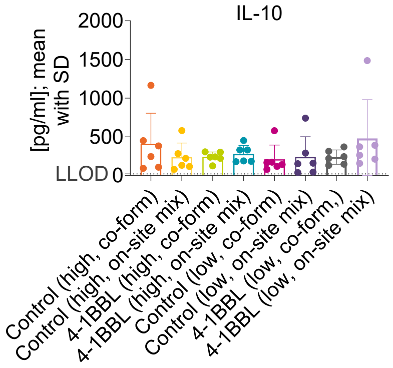


**Supplementary Figure S9a. Serum cytokine and chemokine profiles 8 h after the first immunization in the first extended-characterization study (related to Figure 3, see S9b for later time point data).**

Female C57BL/6 mice (8–9 weeks old; n = 6 per group) were immunized intramuscularly on days 0, 7, and 14 with the CIL97 LNP formulations described in Figure 3 and Supplementary Table S3. The injected leg was alternated between immunizations: left on day 0, right on day 7, and left on day 14. High-dose/volume groups received 10 µg total RNA in 20 µL, and low-dose/volume groups received 1 µg total RNA in 5 µL; antigen, mouse 4-1BBL, and dose-matching non-translatable eGFP RNA were co-formulated or formulated separately and mixed immediately before injection, as indicated. Serum was collected 8 h after the first immunization (**a**). Concentrations of IFN-γ, KC, TNF, MCP-1, IL-6, IL-1β, GM-CSF, IL-12p70, RANTES, IP-10, IFN-α, IFN-β, and IL-10 were quantified using the LEGENDplex Mouse Anti-Virus Response Panel. For cytokine data, values at or below the lower limit of detection (LOD) were plotted at the LOD; the LOD is indicated on the y-axis. Each symbol represents one mouse; bars show the mean ± SD. eGFP, enhanced green fluorescent protein; GM-CSF, granulocyte-macrophage colony-stimulating factor; IFN, interferon; IL, interleukin; IP-10, interferon-γ-induced protein 10; KC, keratinocyte chemoattractant; LNP, lipid nanoparticle; MCP-1, monocyte chemoattractant protein 1; RANTES, regulated upon activation, normal T cell expressed and secreted; SD, standard deviation; TNF, tumor necrosis factor.

**b**

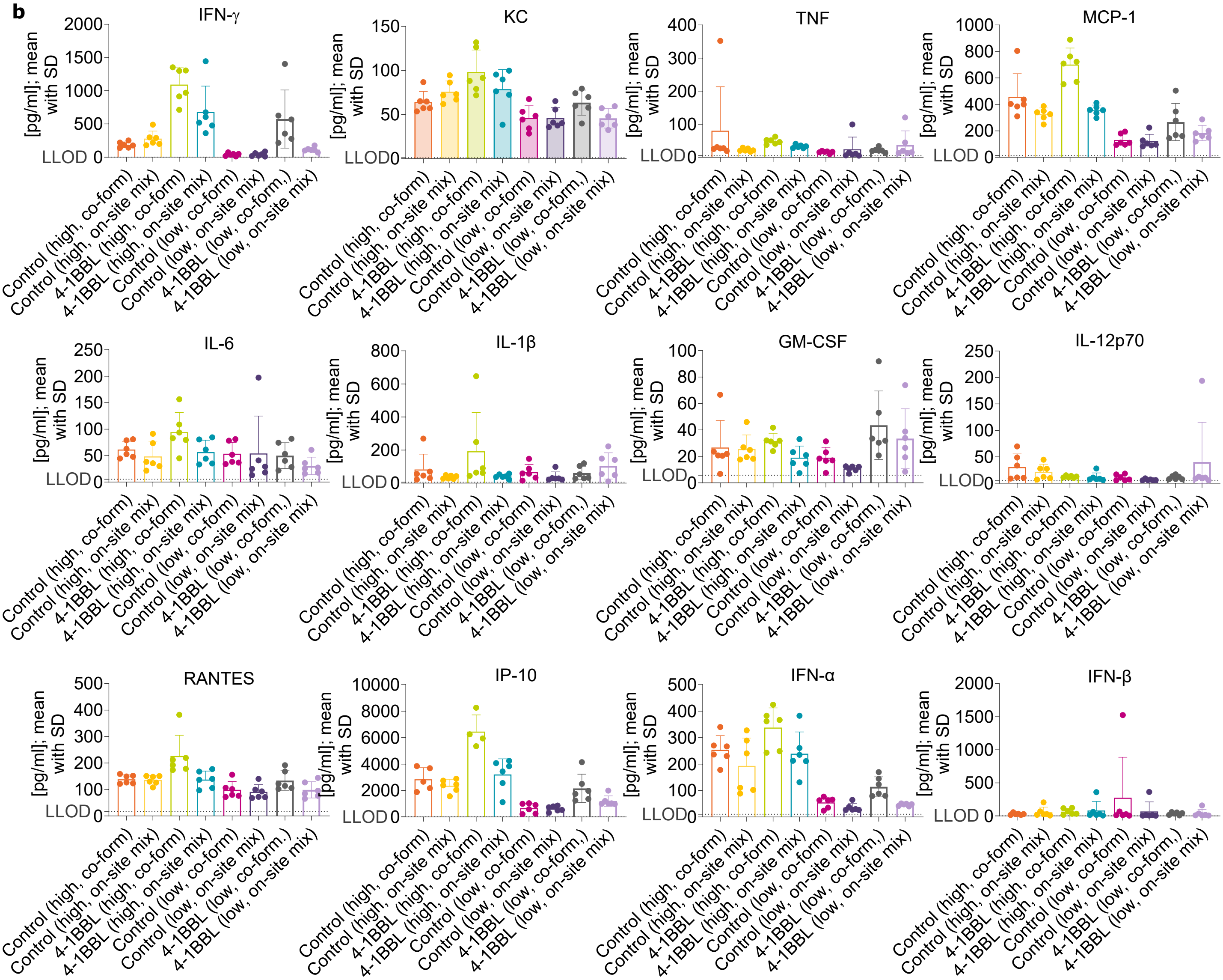


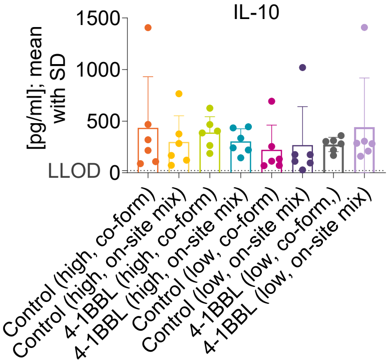


**Supplementary Figure S9b. Serum cytokine and chemokine profiles 18 h after the second immunization in the first extended-characterization study (related to Figure 3, see S9a for earlier time point data).**

Female C57BL/6 mice (8–9 weeks old; n = 6 per group) were immunized intramuscularly on days 0, 7, and 14 with the CIL97 LNP formulations described in Figure 3 and Supplementary Table S3. The injected leg was alternated between immunizations: left on day 0, right on day 7, and left on day 14. High-dose/volume groups received 10 µg total RNA in 20 µL, and low-dose/volume groups received 1 µg total RNA in 5 µL; antigen, mouse 4-1BBL, and dose-matching non-translatable eGFP RNA were co-formulated or formulated separately and mixed immediately before injection, as indicated. Serum was collected 18 h after the second immunization (**b**). Concentrations of IFN-γ, KC, TNF, MCP-1, IL-6, IL-1β, GM-CSF, IL-12p70, RANTES, IP-10, IFN-α, IFN-β, and IL-10 were quantified using the LEGENDplex Mouse Anti-Virus Response Panel. For cytokine data, values at or below the lower limit of detection (LOD) were plotted at the LOD; the LOD is indicated on the y-axis. Each symbol represents one mouse; bars show the mean ± SD. eGFP, enhanced green fluorescent protein; GM-CSF, granulocyte-macrophage colony-stimulating factor; IFN, interferon; IL, interleukin; IP-10, interferon-γ-induced protein 10; KC, keratinocyte chemoattractant; LNP, lipid nanoparticle; MCP-1, monocyte chemoattractant protein 1; RANTES, regulated upon activation, normal T cell expressed and secreted; SD, standard deviation; TNF, tumor necrosis factor.

| # | Group description | Antigen mRNA dose (µg) | Total RNA dose (µg) | Injection volume | Admin Route | Sampling [d] | N |
|---|---|---|---|---|---|---|---|
| **1** | Unmod. PCV-like + Unmod., non-translatable eGFP | 5 | 6.518 | 20 µL | i.m. | D7 (blood), D21 (spleen) | 6 |
| **2** | Unmod. PCV-like + Unmod. 4-1BBL (1:1) | 5 | 6.518 | | | | |
| **3** | Unmod. PCV-like + Mod., non-translatable eGFP | 5 | 6.526 | | | | |
| **4** | Unmod. PCV-like + Mod. 4-1BBL (1:1) | 5 | 6.526 | | | | |
| **5** | Modified PCV-like + Unmod. non-translatable eGFP | 5 | 6.516 | | | | |
| **6** | Modified PCV-like + Unmod. 4-1BBL (1:1) | 5 | 6.516 | | | | |
| **7** | Modified PCV-like + Mod. non-translatable eGFP | 5 | 6.523 | | | | |
| **8** | Modified PCV-like + Mod. 4-1BBL (1:1) | 5 | 6.523 | | | | |
| | | | | | | | Tot. 48 |

**Supplementary Table S4. Treatment groups and RNA-modification matrix for the second extended-characterization study (related to Figure 4).**

Female C57BL/6 mice (8–9 weeks old; $n = 6$ per group) were immunized intramuscularly in the tibialis anterior muscle on days 0, 7, and 14 with 20 µL CIL97 LNP formulations containing 5 µg PCV-like antigen mRNA and mouse 4-1BBL mRNA or non-translatable eGFP control RNA resulting in 6.516–6.526 µg total RNA per dose, depending on group. PCV-like and control/adjuvant RNAs were each tested in unmodified or m1Ψ-modified form, yielding the four possible antigen–control/adjuvant RNA-modification combinations and eight treatment groups. In 4-1BBL groups, PCV-like and 4-1BBL RNAs were combined at a 1:1 antigen-to-adjuvant molar ratio; matched control groups replaced 4-1BBL with non-translatable eGFP RNA to match the mass of the total RNA and the mass of the relevant RNA-modification class. Blood was collected on day 7 before the second immunization, and spleens were collected on day 21. 4-1BBL, 4-1BB ligand; eGFP, enhanced green fluorescent protein; i.m., intramuscular; LNP, lipid nanoparticle; m1Ψ, 1-methylpseudouridine; mod., m1Ψ-modified; unmod., unmodified

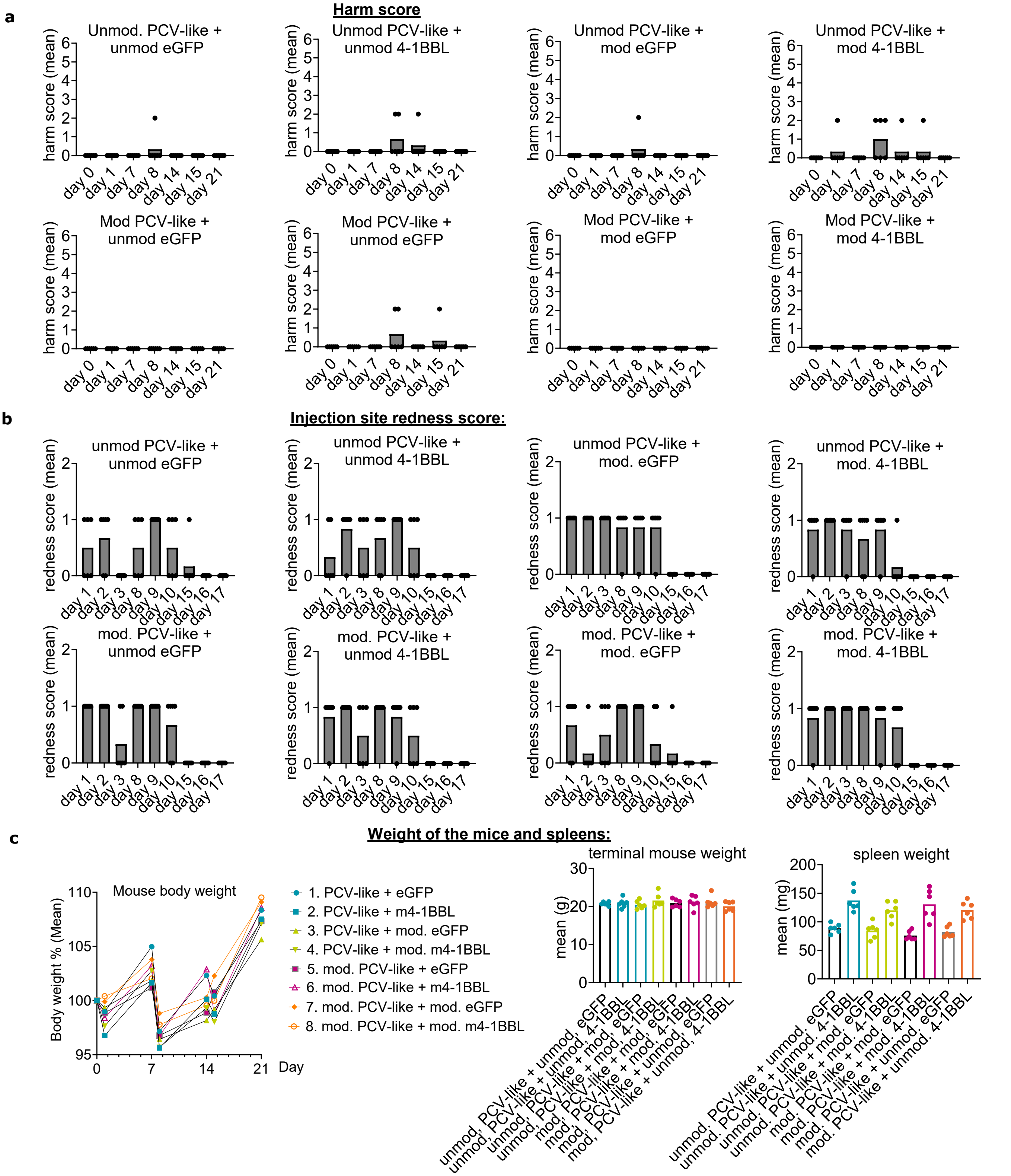


**Supplementary Figure S10. Tolerability, local reactogenicity, and body-weight data across PCV-like and 4-1BBL RNA-modification combinations in the second extended-characterization study (related to Figure 4).**

Female C57BL/6 mice (8–9 weeks old; n = 6 per group) were immunized intramuscularly in the tibialis anterior muscle on days 0, 7, and 14 with 20 µL CIL97 LNP formulations containing 5 µg PCV-like antigen mRNA and approximately 1.5 µg mouse 4-1BBL mRNA or non-translatable eGFP control RNA (approximately 6.5 µg total RNA per dose). The injected leg was alternated between immunizations: left on day 0, right on day 7, and left on day 14. PCV-like and control/adjuvant RNAs were each tested in unmodified or m1Ψ-modified form; the eight treatment groups are detailed in Supplementary Table S4. (**a**) Harm score (0, no symptoms; 8, severe symptoms requiring euthanasia) assessed on days 0, 1, 7, 8, 14, 15, and 21. Scores were predominantly 0, with only isolated transient increases. (**b**) Blinded injection-site redness score (0, normal; 1, moderately red; 2, red) for the most recently injected leg on days 1–3, 8–10, and 15–17. Redness was low and transient across groups. (**c**) Mean body weight relative to the pre-dose baseline during the study, terminal body weight, and spleen weight on day 21. Body weights were comparable across groups throughout the study and at termination, whereas spleen weights were numerically higher in the 4-1BBL groups than in their matched eGFP controls. For longitudinal body weight, lines connect group means. For terminal body and spleen weights, each symbol represents one mouse and bars show the mean. 4-1BBL, 4-1BB ligand; eGFP, enhanced green fluorescent protein; LNP, lipid nanoparticle; m1Ψ, 1-methylpseudouridine; mod., m1Ψ-modified; unmod., unmodified.

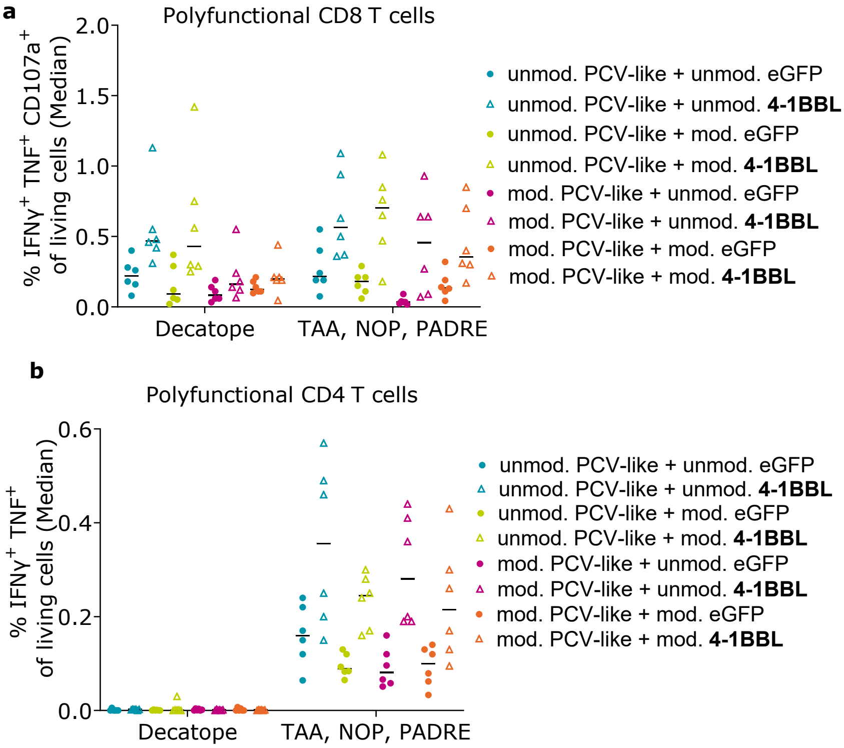


**Supplementary Figure S11. Peptide-pool-specific CD8 and CD4 T cell responses in blood after a single immunization in the second extended-characterization study (related to Figure 4).**

Female C57BL/6 mice (8–9 weeks old; n = 6 per group) were immunized intramuscularly on day 0 with the CIL97 LNP formulations described in Figure 4 and Supplementary Table S4. Formulations contained 5 µg PCV-like antigen mRNA and approximately 1.5 µg mouse 4-1BBL mRNA or non-translatable eGFP control RNA in 20 µL (approximately 6.5 µg total RNA per dose); PCV-like and control/adjuvant RNAs were tested in unmodified or m1Ψ-modified form. Blood was collected on day 7, immediately before the second immunization, and leukocytes were restimulated ex vivo with the decatope peptide pool or the combined TAA, NOP, and PADRE peptide pool. (**a**) Polyfunctional antigen-specific CD8 T cells, defined as $IFN\text{-}\gamma^{+}TNF^{+}CD107a^{+}$ cells among live cells. (**b**) Polyfunctional antigen-specific CD4 T cells, defined as $IFN\text{-}\gamma^{+}TNF^{+}$ cells among live cells. Each symbol represents one mouse; horizontal lines indicate medians. 4-1BBL, 4-1BB ligand; eGFP, enhanced green fluorescent protein; IFN-γ, interferon gamma; LNP, lipid nanoparticle; m1Ψ, 1-methylpseudouridine; NOP, novel open-reading-frame-derived peptide; PADRE, synthetic CD4 helper epitope; TAA, tumor-associated antigen; TNF, tumor necrosis factor.

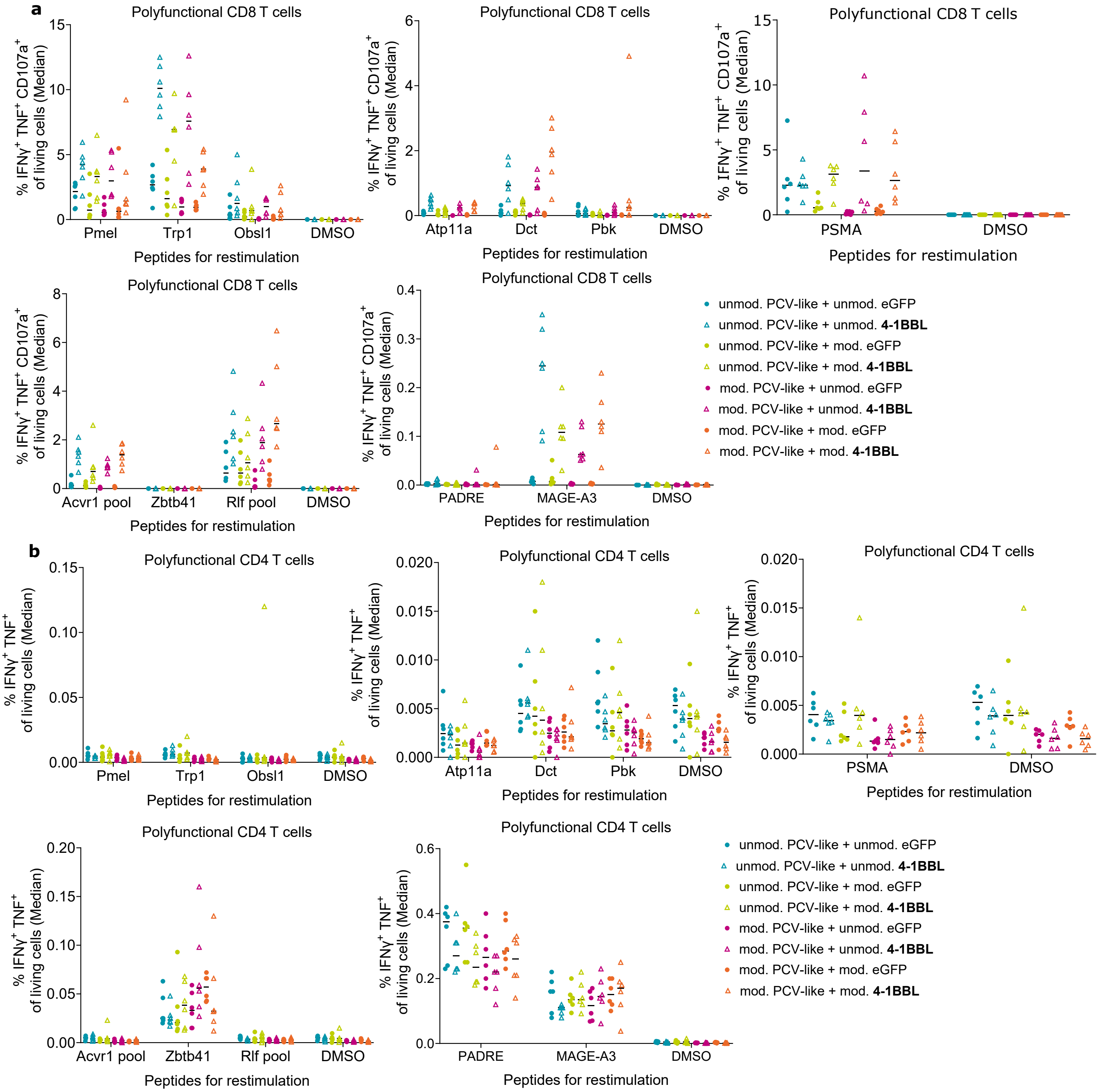


**Supplementary Figure S12. Individual antigen-specific splenic CD8 and CD4 T cell responses across PCV-like and 4-1BBL RNA-modification combinations in the second extended-characterization study (related to Figure 4).**

Female C57BL/6 mice (8–9 weeks old; n = 6 per group) were immunized intramuscularly on days 0, 7, and 14 with the CIL97 LNP formulations described in Figure 4 and Supplementary Table S4. The injected leg was alternated between immunizations: left on day 0, right on day 7, and left on day 14. Formulations contained 5 µg PCV-like antigen mRNA and approximately 1.5 µg mouse 4-1BBL mRNA or non-translatable eGFP control RNA in 20 µL (approximately 6.5 µg total RNA per dose); PCV-like and control/adjuvant RNAs were tested in unmodified or m1Ψ-modified form. On day 21, splenocytes were restimulated ex vivo with the indicated individual decatope, TAA-fragment, or NOP peptides or peptide pools; DMSO served as the vehicle control. (**a**) Polyfunctional antigen-specific CD8 T cells, defined as IFN-γ$^+$TNF$^+$CD107a$^+$ cells among live cells. (**b**) Polyfunctional antigen-specific CD4 T cells, defined as IFN-γ$^+$TNF$^+$ cells among live cells. Responses in 4-1BBL groups were distributed across multiple CD8 T cell specificities, whereas CD4 T cell responses remained low overall. Each symbol represents one mouse; horizontal lines indicate medians. 4-1BBL, 4-1BB ligand; DMSO, dimethyl sulfoxide; eGFP, enhanced green fluorescent protein; IFN-γ, interferon gamma; LNP, lipid nanoparticle; m1Ψ, 1-methylpseudouridine; NOP, novel open-reading-frame-derived peptide; PADRE, synthetic CD4 helper epitope; TAA, tumor-associated antigen; TNF, tumor necrosis factor.

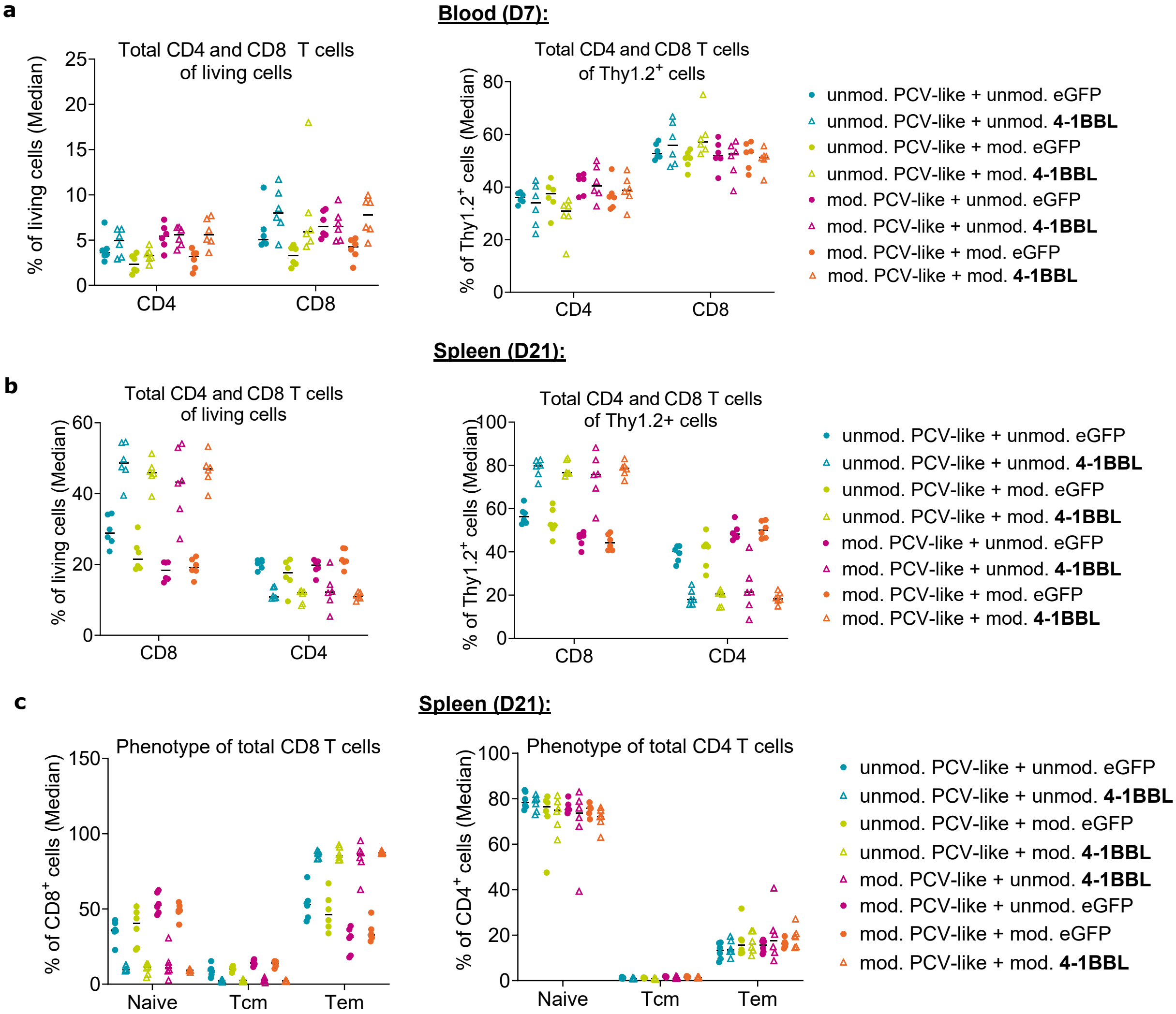


**Supplementary Figure S13. Total T cell frequencies and splenic differentiation phenotypes across PCV-like and 4-1BBL RNA-modification combinations in the second extended-characterization study (related to Figure 4).**
The experimental design and treatment groups are described in Figure 4 and Supplementary Table S4. Total T cell populations were assessed by flow cytometry irrespective of antigen specificity. (**a**) Frequencies of CD4 and CD8 T cells among live cells and among Thy1.2$^+$ T cells in blood collected on day 7 before the second immunization; the total T cell measurements were obtained from decatope-peptide-pool-restimulated samples. (**b**) Corresponding CD8 and CD4 T cell frequencies in spleen on day 21, measured in DMSO-restimulated samples. (**c**) Differentiation phenotypes of total splenic CD8 and CD4 T cells on day 21, classified as naïve ($CD44^-CD62L^+$), central memory (Tcm; $CD44^+CD62L^+$), or effector memory (Tem; $CD44^+CD62L^-$). Across RNA-modification combinations, 4-1BBL-containing formulations generally increased the relative proportion of splenic CD8 T cells and reduced the proportion of CD4 T cells compared with their matched eGFP controls, accompanied by a shift of CD8 T cells from naïve toward effector-memory phenotypes. Each symbol represents one mouse; horizontal lines indicate medians. 4-1BBL, 4-1BB ligand; DMSO, dimethyl sulfoxide; eGFP, enhanced green fluorescent protein; Tcm, central-memory T cell; Tem, effector-memory T cell; Thy1.2, thymocyte differentiation antigen 1.2.

| Group | Study | Group description | Mol. Adjuvant? | m1Ψ-modified antigen mRNA? | New mRNA BB? | New protein design? | Dose of adjuvant + antigen mRNA (1:1 molar ratio) in 5 µL |
|---|---|---|---|---|---|---|---|
| **1** | All | Buffer (**N=5**) | NA | NA | NA | NA | NA |
| **2** | All | SoA (N=7) | No | No | No | No | 0.5 µg antigen-mRNA |
| **3** | Study 1 | PD (N=7) | No | No | No | Yes | 0.5 µg antigen-mRNA |
| **4** | Study 1 | BB1 (N=7) | No | No | Yes | No | 0.5 µg antigen-mRNA |
| **5** | Study 1 | Mod (N=7) | No | Yes | No | No | 2.5 µg antigen-mRNA |
| **6** | Study 1 | PD/mod (N=7) | No | Yes | No | Yes | 2.5 µg antigen-mRNA |
| **7** | Study 1 | BB2/mod (N=7) | No | Yes | Yes | No | 2.5 µg antigen-mRNA |
| **8** | Study 2 | PD/BB1 (N=7) | No | No | Yes | Yes | 0.5 µg antigen-mRNA |
| **9** | Study 2 | Adj (N=7) | Yes | No | No | No | 0.5-x µg antigen + x µg adjuvant |
| **10** | Study 2 | Adj + Mod (N=7) | Yes | Yes | No | No | 2.5-x µg antigen + x µg adjuvant |
| **11** | Study 2 | Adj + PD (N=7) | Yes | No | No | Yes | 0.5-x µg antigen + x µg adjuvant |
| **12** | Study 2 | Adj + BB1 (N=7) | Yes | No | Yes | No | 0.5-x µg antigen + x µg adjuvant |
| **13** | Study 3 | Adj + Mod/BB2/PD (N=7) | Yes | Yes | Yes | Yes | 2.5-x µg antigen + x µg adjuvant |
| **14** | Study 3 | Adj + Mod/BB2 (N=7) | Yes | Yes | Yes | No | 2.5-x µg antigen + x µg adjuvant |
| **15** | Study 3 | Adj + Mod/PD (N=7) | Yes | Yes | No | Yes | 2.5-x µg antigen + x µg adjuvant |
| **16** | Study 3 | Adj + BB1/PD (N=7) | Yes | No | Yes | Yes | 0.5-x µg antigen + x µg adjuvant |
| **17** | Study 3 | Mod/BB2/PD (N=7) | No | Yes | Yes | Yes | 2.5 µg antigen-mRNA |

**Supplementary Table S5. Treatment groups, mRNA-platform component combinations, and dose compositions in the three independent validation studies related to Figure 5.**

The table summarizes the 17 treatment groups used to evaluate the state-of-the-art PCV-like antigen construct alone or in combination with matched RNA-modification states across all encoded RNAs, antigen-mRNA backbone variants, antigen protein-design variants, and the molecular-adjuvant component. Female C57BL/6 mice (8–9 weeks old) were immunized intramuscularly on days 0, 7, and 14 with CIL97 LNP formulations in a 5 µL injection volume. The buffer group comprised five mice; all other groups comprised seven mice. Formulations contained 0.5 µg total RNA for the indicated unmodified RNA groups or 2.5 µg total RNA for the indicated m1Ψ-modified RNA groups. Within each group, all encoded RNAs were either unmodified or m1Ψ-modified; in 4-1BBL-containing groups, antigen and 4-1BBL mRNAs therefore shared the same modification state. The fivefold higher m1Ψ-modified RNA dose was selected from prior cytokine profiling to yield comparable systemic IL-1β and IL-6 levels. In 4-1BBL-containing groups, antigen and adjuvant mRNAs were combined at a 1:1 molar ratio; x denotes the mass of 4-1BBL mRNA required to achieve this ratio, and the corresponding antigen-mRNA mass is given as the total RNA dose minus x. No filler RNA was used in these validation studies. To keep the total RNA dose constant, the mass of antigen mRNA was reduced by the mass of 4-1BBL mRNA added. Adj, mouse 4-1BBL molecular-adjuvant mRNA; BB, antigen-mRNA backbone variant matched to RNA chemistry (BB1, M6 Cap for unmodified RNA; BB2, 3'OMe Cap for m1Ψ-modified RNA); LNP, lipid nanoparticle; m1Ψ, 1-methylpseudouridine; Mod, m1Ψ-modified RNA; in formulations containing multiple encoded RNAs, all encoded RNAs were either unmodified or m1Ψ-modified; NA, not applicable; PD, antigen protein-design variant incorporating a LAMP1 signal peptide; SoA, state-of-the-art antigen protein design (CTLA-4) and antigen-mRNA backbone (CleanCap AG), used with unmodified RNA chemistry.

### RNA construct designs based on PCV-like and mouse 4-1BBL

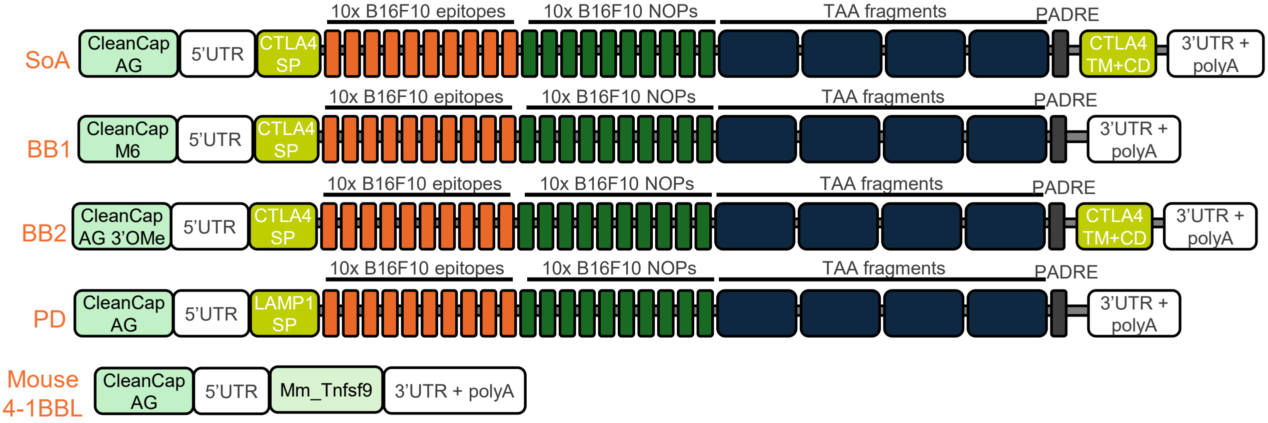



### PCV-like antigen mRNA:

- Long multiepitope model antigen mRNA (3959 nt) designed to mimic key features of personalized cancer-vaccine mRNAs
- Encodes ten B16F10-derived epitopes, ten B16F10 novel open-reading-frame-derived peptides, four larger fragments from three human TAAs—MAGE-A3, NY-ESO-1, and two non-contiguous PSMA fragments—and PADRE
- Antigen segments are concatenated in a single fusion protein and separated by G4S linkers
- SoA construct uses CTLA-4-derived localization elements
- PD variant replaces the CTLA-4 signal peptide with a LAMP1 signal peptide and lacks the CTLA-4 transmembrane and cytoplasmic domains
- BB1 and BB2 are antigen-mRNA backbone variants that differ in cap design; constructs were produced as unmodified (BB1) or m1Ψ-modified (BB2) RNA

**Supplementary Figure S14. Schematic architecture of the PCV-like antigen and mouse 4-1BBL mRNAs used in the platform-validation studies (related to Figure 5).**
Linear schematics (5' to 3') show the state-of-the-art (SoA) PCV-like antigen mRNA, the BB1 and BB2 antigen-mRNA backbone variants, the antigen protein-design variant (PD), and the mouse 4-1BBL mRNA. PCV-like is a 3959-nt multiepitope antigen mRNA encoding ten B16F10-derived epitopes, ten B16F10 novel open-reading-frame-derived peptides (NOPs), four larger fragments from three human tumor-associated antigens (TAAs)—MAGE-A3 (MAGEA3 residues 99–186), NY-ESO-1 (CTAG1B residues 79–175), and two non-contiguous PSMA fragments (FOLH1 residues 45–84 and 615–674)—and the synthetic CD4 helper epitope PADRE. The SoA, BB1, and BB2 antigen constructs share the CTLA-4-derived signal peptide (SP), transmembrane domain (TM), and cytoplasmic domain (CD), but differ in cap structure: SoA contains CleanCap AG, BB1 contains CleanCap M6 and was used with unmodified RNA, and BB2 contains CleanCap AG 3'OMe and was used with m1Ψ-modified RNA. In the PD construct, the CTLA-4 SP is replaced by a LAMP1 SP, and the C-terminal CTLA-4 TM and CD are absent. The 4-1BBL mRNA encodes membrane-associated wild-type mouse 4-1BBL (Tnfsf9). Nucleotide modification is not depicted. In validation formulations containing 4-1BBL, antigen and 4-1BBL mRNAs shared the same RNA-modification state. 4-1BBL, 4-1BB ligand; BB, antigen-mRNA backbone variant; CTLA-4, cytotoxic T-lymphocyte-associated protein 4; LAMP1, lysosome-associated membrane protein 1; NOP, novel open-reading-frame-derived peptide; PADRE, synthetic CD4 helper epitope; PD, antigen protein-design variant; SoA, state of the art; TAA, tumor-associated antigen; UTR, untranslated region.

**a**

**Harm score**

After second vaccination on day 7 one mouse in the BB1 group (M6 Cap, unmodified RNA) experienced ca 5% temporary weight loss, thus receiving score 4 on day 8. All remaining harm score remained 0 in all mice in all groups and all time points.

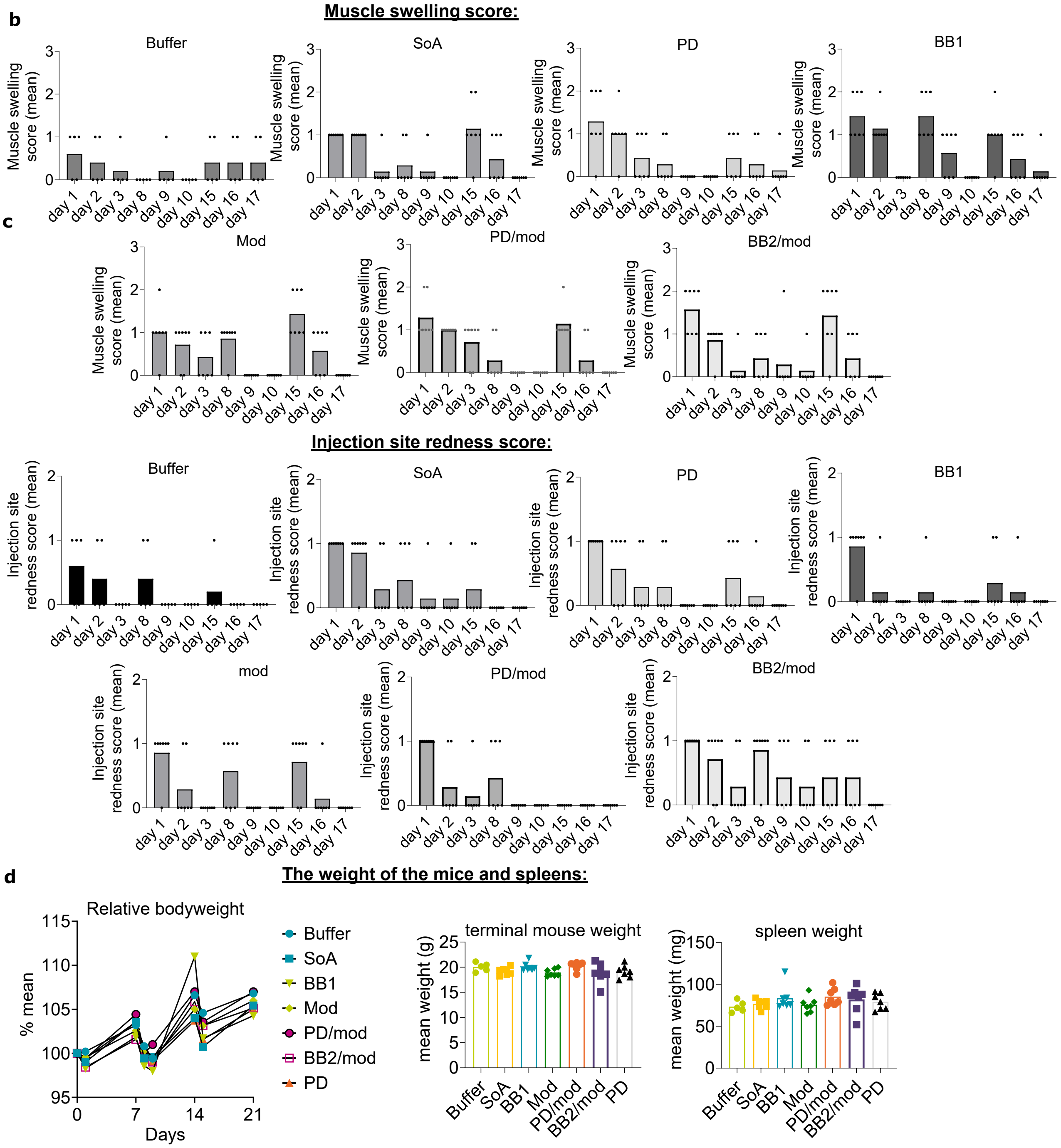


**Supplementary Figure S15. Additional safety and tolerability assessments in Study 1 (related to Figure 5).** The injected leg was alternated between immunizations: left on day 0, right on day 7, and left on day 14. (**a**) Harm was scored from 0 (no symptoms) to 8 (severe symptoms requiring euthanasia). Following the second vaccination on day 7, one mouse in the BB1 group (M6 cap, unmodified RNA) experienced an approximately 5% transient loss of body weight and therefore received a harm score of 4 on day 8. Harm scores were 0 for all other mice, groups, and time points. (**b**) Muscle-swelling scores for the most recently injected leg (0, none; 1, slight; 2, strong; 3, very strong). Swelling was modest and transient across all groups. Scores for the un-injected leg were 0 for nearly all mice and time points; exceptions were two mice in the BB1 group with a score of 2 on day 15, two mice in the PD/mod group with a score of 1 on days 8 and 9, one mouse in the PD/mod group with a score of 1 on days 16 and 17, and one mouse in the BB2/mod group with a score of 1 on day 16. (**c**) Injection-site redness scores over time (0, normal; 1, moderately red; 2, red). (**d**) Body-weight change from baseline, body weight on day 21, and spleen weight on day 21. Data are shown by treatment group and time point as indicated. BB1 and BB2 denote antigen-mRNA backbone variants; PD denotes an antigen protein-design variant; mod denotes m1Ψ-modified RNA.

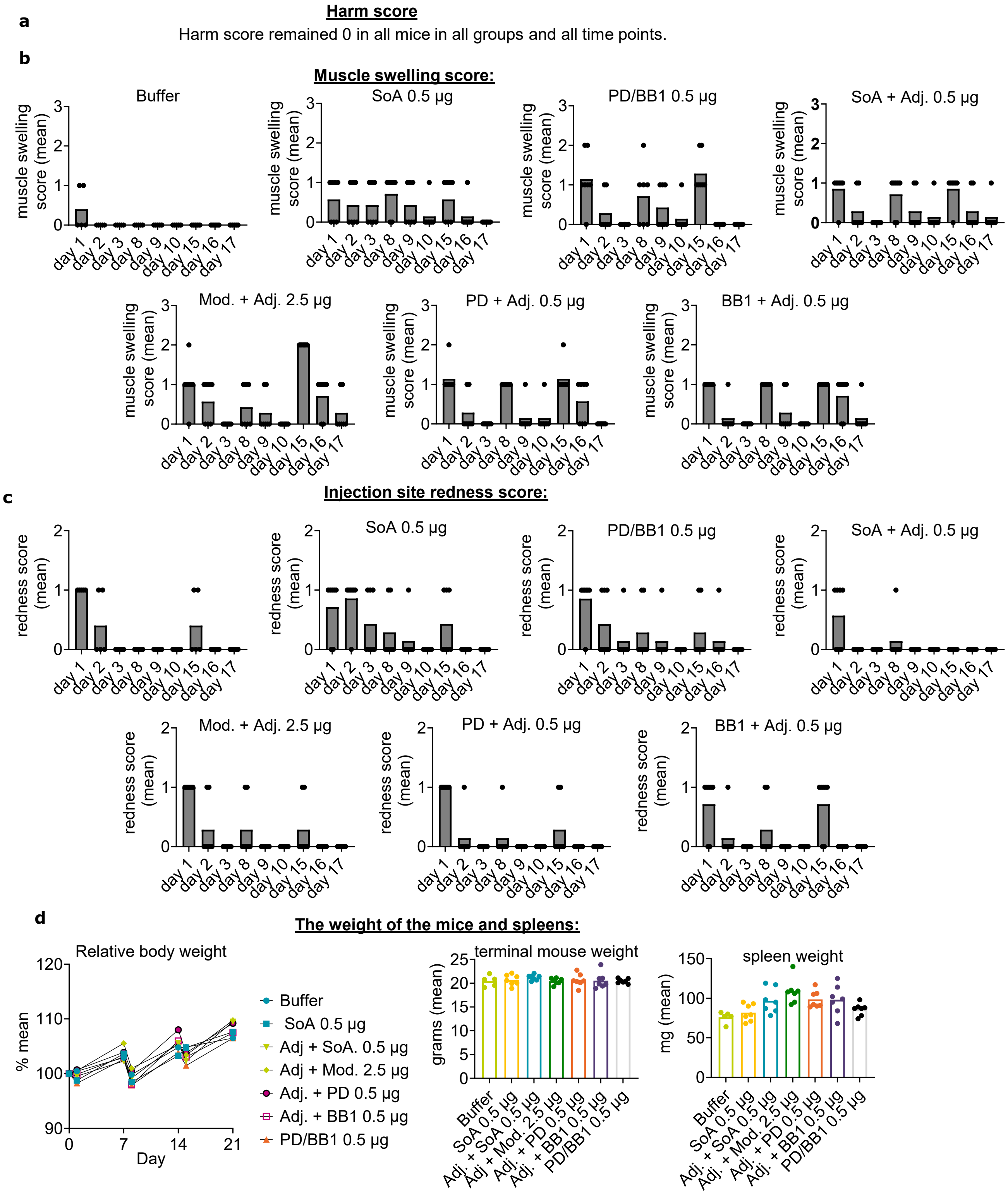


**Supplementary Figure S16. Safety, local reactogenicity, body-weight trajectories, and terminal spleen weights in Study 2 (related to Figure 5).**

Female C57BL/6 mice received intramuscular immunizations on days 0, 7, and 14 with buffer (n = 5) or the indicated CIL97 LNP formulations (n = 7 per group): Buffer, SoA, Adj + SoA, Adj + Mod, Adj + PD, Adj + BB1 and PD/BB1. The injected leg was alternated between immunizations: left on day 0, right on day 7, and left on day 14. In Adj-containing groups, antigen and 4-1BBL mRNAs were either both unmodified or both m1Ψ-modified. (**a**) Composite harm scores (0, no symptoms; 8, severe symptoms requiring euthanasia) assessed throughout the study; all animals had a score of 0 at every time point. (**b**) Muscle-swelling scores for the most recently injected leg (0, none; 1, slight; 2, strong; 3, very strong). Swelling was moderate and transient across groups; scores for the non-injected leg remained 0 in all animals at all time points. (**c**) Injection-site redness scores for the most recently injected leg (0, normal; 1, moderately red; 2, red). Redness was low and transient across groups. (**d**) Body weight over the course of the study, spleen weight at termination, and terminal body weight. Individual-animal values and group summaries are shown as indicated. Adj, mouse 4-1BBL molecular-adjuvant mRNA; BB1, CleanCap M6 antigen-mRNA backbone variant used with unmodified RNA; LNP, lipid nanoparticle; Mod, m1Ψ-modified RNA; in formulations containing multiple encoded RNAs, all encoded RNAs were either unmodified or m1Ψ-modified; PD, antigen protein-design variant; SoA, state-of-the-art comparator.

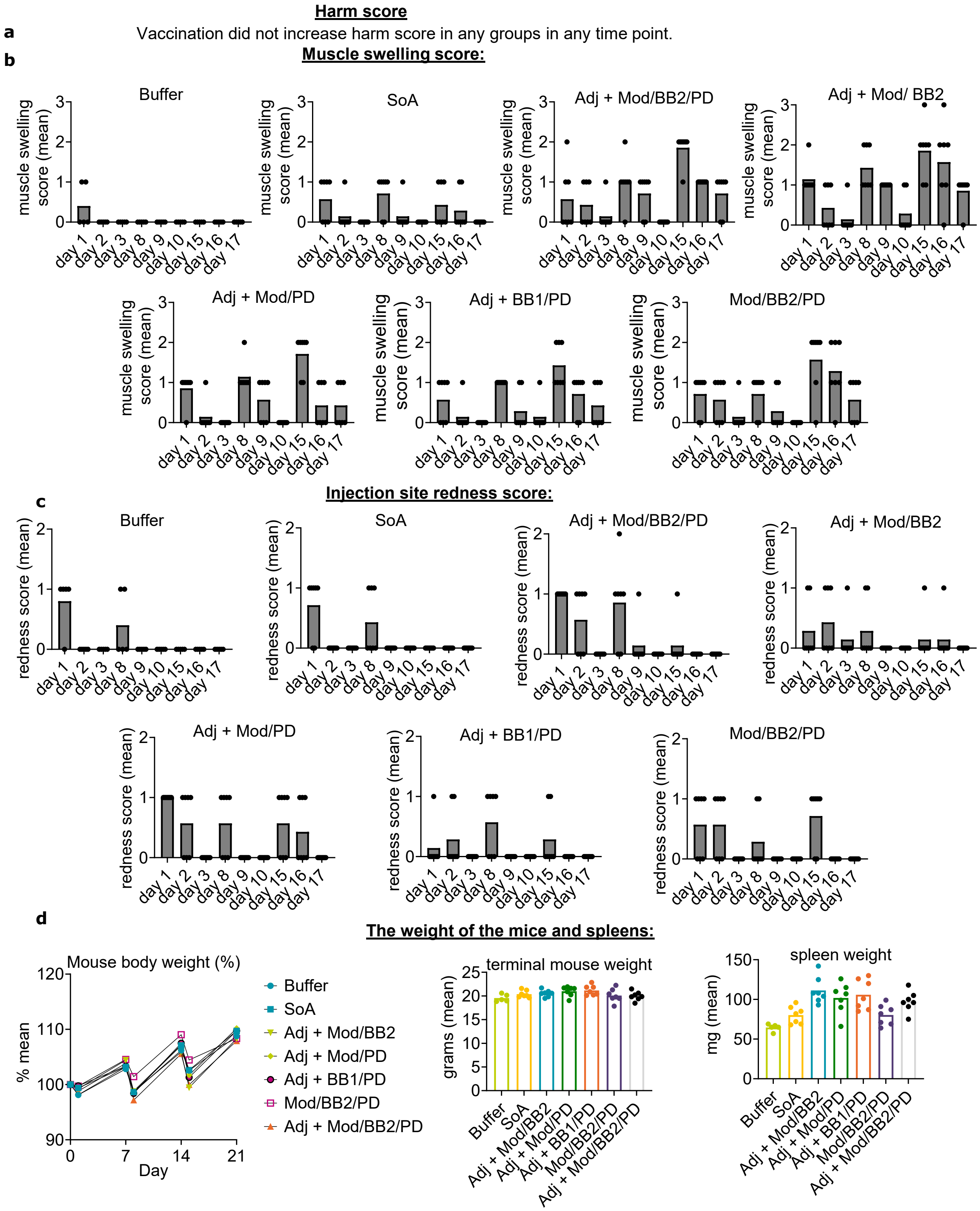



**Supplementary Figure S17. Safety, local reactogenicity, body-weight trajectories, and terminal spleen weights in Study 3 (related to Figure 5).**

Female C57BL/6 mice received intramuscular immunizations on days 0, 7, and 14 with buffer (n = 5) or the indicated CIL97 LNP formulations (n = 7 per group): SoA, Adj + Mod/BB2/PD, Adj + Mod/BB2, Adj + Mod/PD, Adj + BB1/PD, or Mod/BB2/PD. The injected leg was alternated between immunizations: left on day 0, right on day 7, and left on day 14. In Adj-containing groups, antigen and 4-1BBL mRNAs were either both unmodified or both m1Ψ-modified. (**a**) Composite harm scores (0, no symptoms; 8, severe symptoms requiring euthanasia) assessed throughout the study. Vaccination did not increase harm scores in any group at any time point. (**b**) Muscle-swelling scores for the most recently injected leg (0, none; 1, slight; 2, strong; 3, very strong). Swelling was transient and predominantly slight to moderate across groups. Scores for the non-injected leg remained 0 except in one SoA-treated mouse, which had a score of 1 in the left leg on day 8, and one mouse in the Adj + Mod/PD group, which had a score of 1 in the right leg on day 16. (**c**) Injection-site redness scores for the most recently injected leg (0, normal; 1, moderately red; 2, red). Redness was low and transient across groups. (**d**) Body weight over the course of the study, terminal body weight, and spleen weight at termination. Individual-animal values and group summaries are shown as indicated. Adj, mouse 4-1BBL molecular-adjuvant mRNA; BB1, CleanCap M6 antigen-mRNA backbone variant used with unmodified RNA; BB2, CleanCap AG 3'OMe antigen-mRNA backbone variant used with m1Ψ-modified RNA; LNP, lipid nanoparticle; m1Ψ, 1-methylpseudouridine; Mod, m1Ψ-modified RNA; in formulations containing multiple encoded RNAs, all encoded RNAs were either unmodified or m1Ψ-modified; PD, antigen protein-design variant; SoA, state-of-the-art comparator.

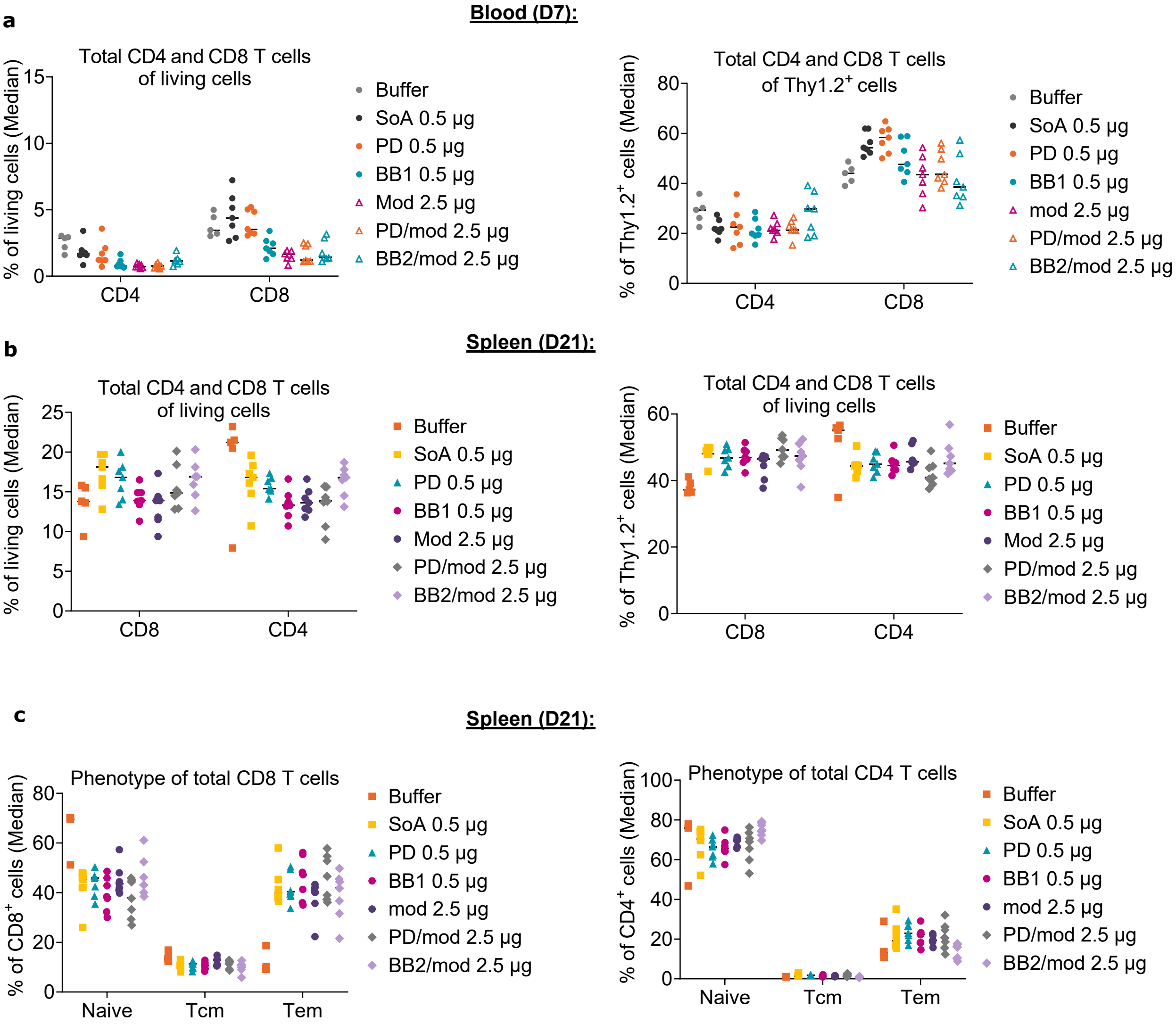


**Supplementary Figure S18. Total T cell frequencies and splenic differentiation phenotypes in Study 1 (related to Figure 5).** Female C57BL/6 mice received intramuscular immunizations on days 0, 7, and 14 with buffer (n = 5) or the indicated CIL97 LNP formulations (n = 7 per group): SoA, PD, BB1, Mod, PD/mod, or BB2/mod. The injected leg was alternated between immunizations: left on day 0, right on day 7, and left on day 14. Total T cell populations were assessed by flow cytometry irrespective of antigen specificity. (**a**) Frequencies of CD4 and CD8 T cells among live cells and among $Thy1.2^+$ T cells in blood collected on day 7 before the second immunization; measurements were obtained from decatope-peptide-pool-restimulated samples. (**b**) Corresponding CD8 and CD4 T cell frequencies in spleen on day 21, measured in DMSO-restimulated samples. (**c**) Differentiation phenotypes of total splenic CD8 and CD4 T cells on day 21, classified as naïve ($CD44^-CD62L^+$), central memory (Tcm; $CD44^+CD62L^+$), or effector memory (Tem; $CD44^+CD62L^-$). Each symbol represents one mouse; horizontal lines indicate medians. BB1, CleanCap M6 antigen-mRNA backbone variant used with unmodified RNA; BB2, CleanCap AG 3'OMe antigen-mRNA backbone variant used with m1Ψ-modified RNA; DMSO, dimethyl sulfoxide; LNP, lipid nanoparticle; m1Ψ, 1-methylpseudouridine; Mod, m1Ψ-modified RNA; in formulations containing multiple encoded RNAs, all encoded RNAs were either unmodified or m1Ψ-modified; PD, antigen protein-design variant; SoA, state-of-the-art comparator; Tcm, central-memory T cell; Tem, effector-memory T cell; Thy1.2, thymocyte differentiation antigen 1.2.

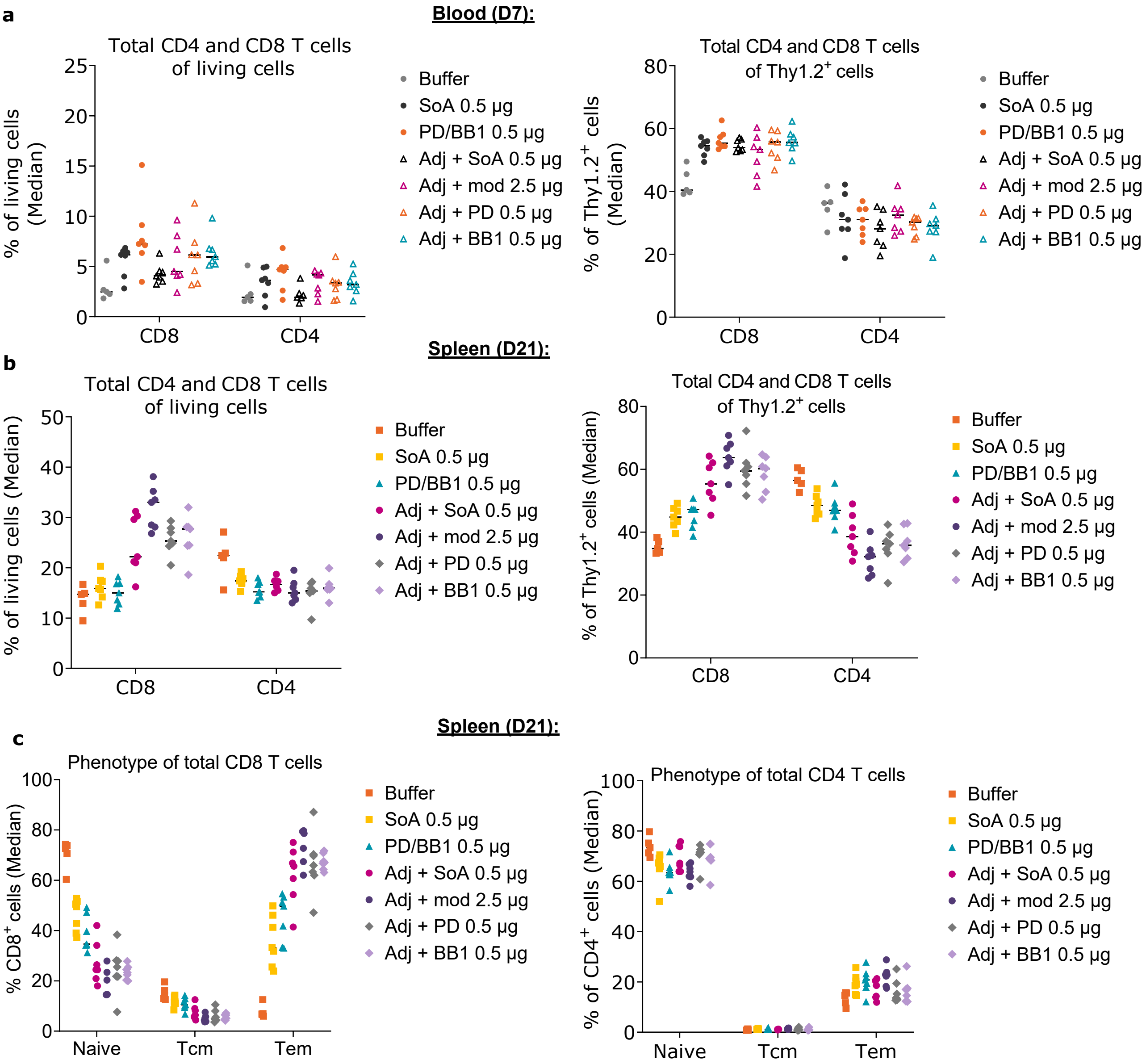


**Supplementary Figure S19. Total T cell frequencies and splenic differentiation phenotypes in Study 2 (related to Figure 5).** Female C57BL/6 mice received intramuscular immunizations on days 0, 7, and 14 with buffer (n = 5) or the indicated CIL97 LNP formulations (n = 7 per group): SoA, PD/BB1, Adj, Adj + Mod, Adj + PD, or Adj + BB1. The injected leg was alternated between immunizations: left on day 0, right on day 7, and left on day 14. In Adj-containing groups, antigen and 4-1BBL mRNAs were either both unmodified or both m1Ψ-modified. Total T cell populations were assessed by flow cytometry irrespective of antigen specificity. (**a**) Frequencies of CD4 and CD8 T cells among live cells and among Thy1.2$^+$ T cells in blood collected on day 7 before the second immunization; the total T cell measurements were obtained from decatope-peptide-pool-restimulated samples. (**b**) Corresponding CD8 and CD4 T cell frequencies in spleen on day 21, measured in DMSO-restimulated samples. (**c**) Differentiation phenotypes of total splenic CD8 and CD4 T cells on day 21, classified as naïve ($CD44^-CD62L^+$), central memory (Tcm; $CD44^+CD62L^+$), or effector memory (Tem; $CD44^+CD62L^-$). Each symbol represents one mouse; horizontal lines indicate medians. Adj, mouse 4-1BBL molecular-adjuvant mRNA; BB1, CleanCap M6 antigen-mRNA backbone variant used with unmodified RNA; DMSO, dimethyl sulfoxide; LNP, lipid nanoparticle; Mod, m1Ψ-modified RNA; in formulations containing multiple encoded RNAs, all encoded RNAs were either unmodified or m1Ψ-modified; PD, antigen protein-design variant; SoA, state-of-the-art comparator; Tcm, central-memory T cell; Tem, effector-memory T cell; Thy1.2, thymocyte differentiation antigen 1.2.

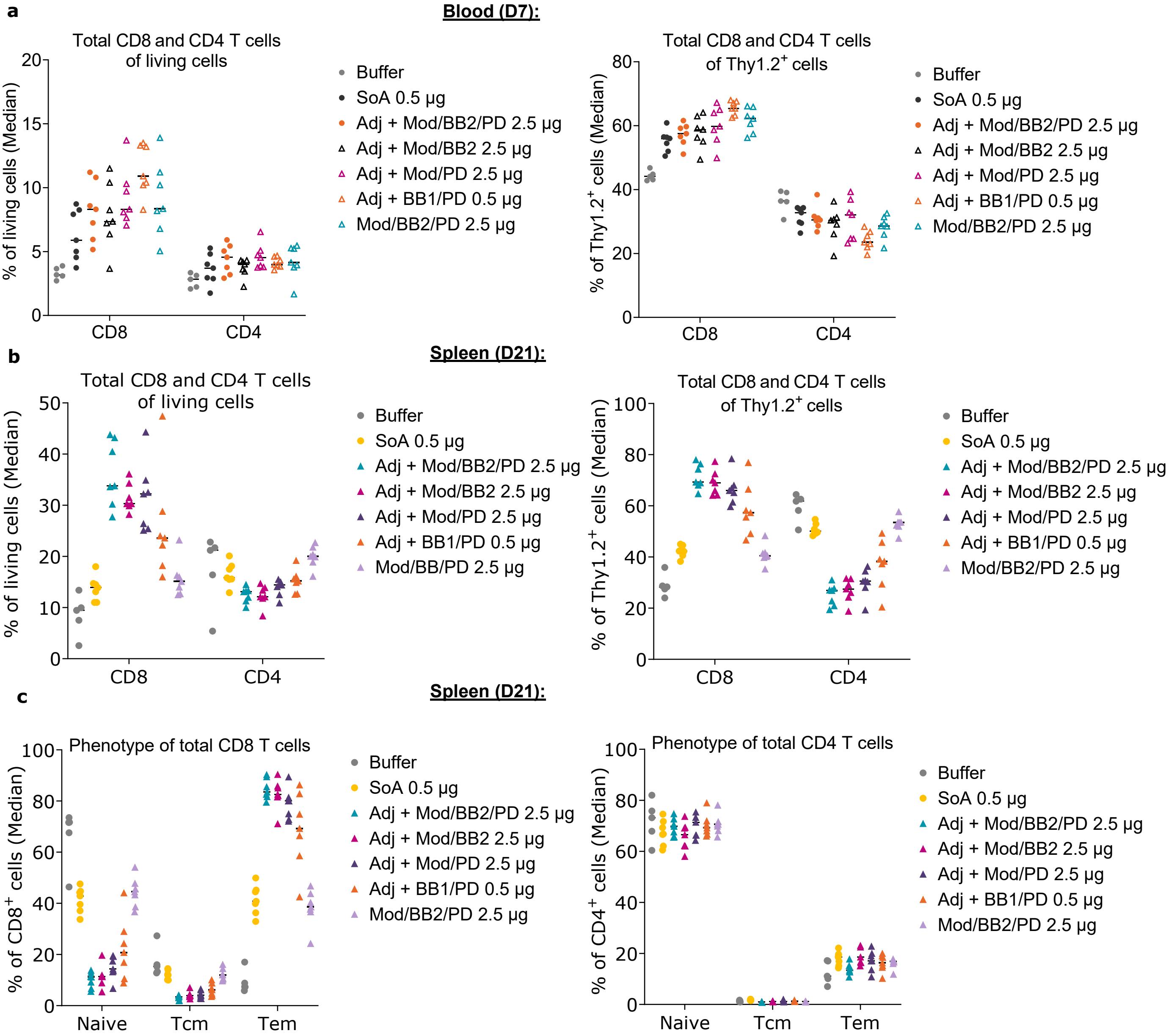


**Supplementary Figure S20. Total T cell frequencies and splenic differentiation phenotypes in Study 3 (related to Figure 5).** Female C57BL/6 mice received intramuscular immunizations on days 0, 7, and 14 with buffer (n = 5) or the indicated CIL97 LNP formulations (n = 7 per group): SoA, Adj + Mod/BB2/PD, Adj + Mod/BB2, Adj + Mod/PD, Adj + BB1/PD, or Mod/BB2/PD. The injected leg was alternated between immunizations: left on day 0, right on day 7, and left on day 14. In Adj-containing groups, antigen and 4-1BBL mRNAs were either both unmodified or both m1Ψ-modified. Total T cell populations were assessed by flow cytometry irrespective of antigen specificity. (**a**) Frequencies of CD4 and CD8 T cells among live cells and among Thy1.2$^+$ T cells in blood collected on day 7 before the second immunization; the total T cell measurements were obtained from decatope-peptide-pool-restimulated samples. (**b**) Corresponding CD8 and CD4 T cell frequencies in spleen on day 21, measured in DMSO-restimulated samples. (**c**) Differentiation phenotypes of total splenic CD8 and CD4 T cells on day 21, classified as naïve ($CD44^-CD62L^+$), central memory (Tcm; $CD44^+CD62L^+$), or effector memory (Tem; $CD44^+CD62L^-$). Each symbol represents one mouse; horizontal lines indicate medians. Adj, mouse 4-1BBL molecular-adjuvant mRNA; BB1, CleanCap M6 antigen-mRNA backbone variant used with unmodified RNA; BB2, CleanCap AG 3'OMe antigen-mRNA backbone variant used with m1Ψ-modified RNA; DMSO, dimethyl sulfoxide; LNP, lipid nanoparticle; m1Ψ, 1-methylpseudouridine; Mod, m1Ψ-modified RNA; in formulations containing multiple encoded RNAs, all encoded RNAs were either unmodified or m1Ψ-modified; PD, antigen protein-design variant; SoA, state-of-the-art comparator; Tcm, central-memory T cell; Tem, effector-memory T cell; Thy1.2, thymocyte differentiation antigen 1.2.

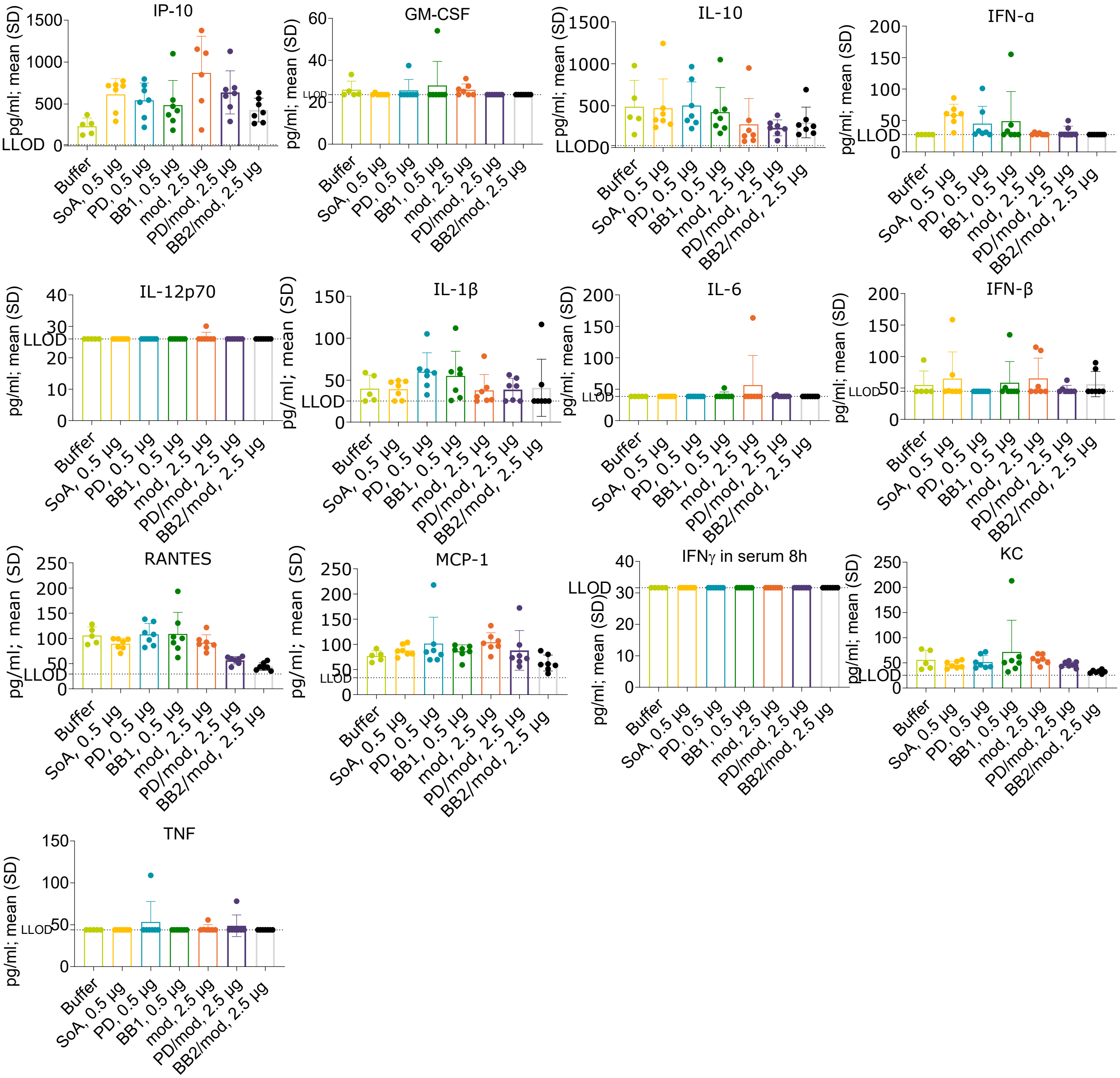


**Supplementary Figure S21. Serum cytokine and chemokine profiles 8h after the first immunization in Study 1 (related to Figure 5).** Female C57BL/6 mice received three intramuscular immunizations with buffer (n = 5) or the indicated CIL97 LNP formulations (n = 7 per group): SoA, PD, BB1, Mod, PD/mod, or BB2/mod. The unmodified RNA formulations contained 0.5 µg total RNA per 5 µL dose, whereas the m1Ψ-modified formulations contained 2.5 µg total RNA. Serum was collected 8 h after the first immunization. Concentrations of IFN-γ, KC, TNF, MCP-1, IL-6, IL-1β, GM-CSF, IL-12p70, RANTES, IP-10, IFN-α, IFN-β, and IL-10 were quantified using the LEGENDplex Mouse Anti-Virus Response Panel. For cytokine data, values at or below the lower limit of detection (LOD) were plotted at the LOD; the LOD is indicated on the y-axis. Across all 13 analytes, serum concentrations in each new vaccine-platform group were similar to those measured in the SoA group. Each symbol represents one mouse; bars show the mean ± SD. BB1, M6 Cap antigen-mRNA backbone variant used with unmodified RNA; BB2, 3'OMe Cap antigen-mRNA backbone variant used with m1Ψ-modified RNA; GM-CSF, granulocyte-macrophage colony-stimulating factor; IFN, interferon; IL, interleukin; IP-10, interferon-γ-induced protein 10; KC, keratinocyte chemoattractant; LNP, lipid nanoparticle; MCP-1, monocyte chemoattractant protein 1; m1Ψ, 1-methylpseudouridine; Mod, m1Ψ-modified RNA; in formulations containing multiple encoded RNAs, all encoded RNAs were either unmodified or m1Ψ-modified; PD, antigen protein-design variant; RANTES, regulated upon activation, normal T cell expressed and secreted; SD, standard deviation; SoA, state-of-the-art comparator; TNF, tumor necrosis factor.

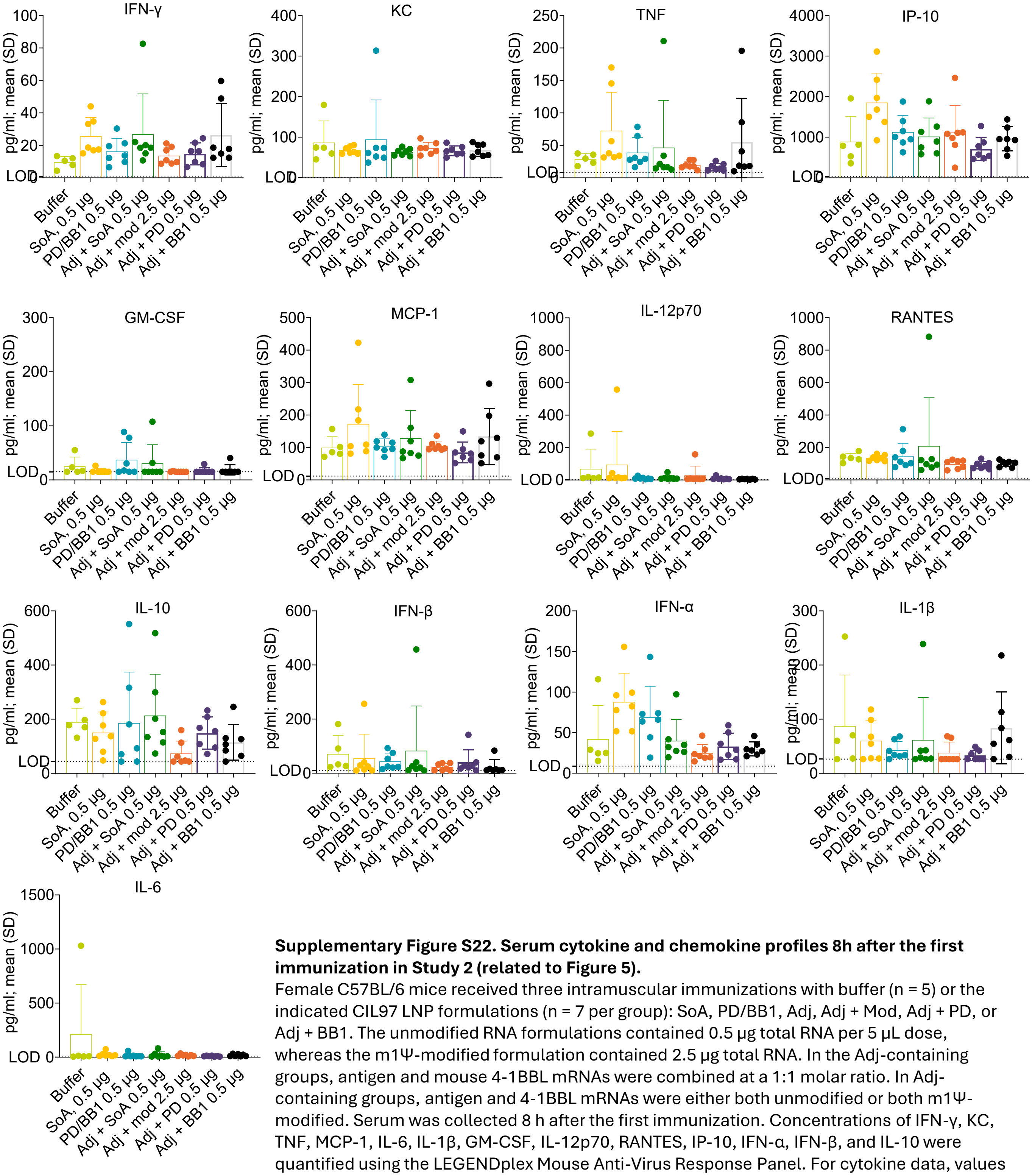


**Supplementary Figure S22. Serum cytokine and chemokine profiles 8h after the first immunization in Study 2 (related to Figure 5).**

Female C57BL/6 mice received three intramuscular immunizations with buffer (n = 5) or the indicated CIL97 LNP formulations (n = 7 per group): SoA, PD/BB1, Adj, Adj + Mod, Adj + PD, or Adj + BB1. The unmodified RNA formulations contained 0.5 µg total RNA per 5 µL dose, whereas the m1Ψ-modified formulation contained 2.5 µg total RNA. In the Adj-containing groups, antigen and mouse 4-1BBL mRNAs were combined at a 1:1 molar ratio. In Adj-containing groups, antigen and 4-1BBL mRNAs were either both unmodified or both m1Ψ-modified. Serum was collected 8 h after the first immunization. Concentrations of IFN-γ, KC, TNF, MCP-1, IL-6, IL-1β, GM-CSF, IL-12p70, RANTES, IP-10, IFN-α, IFN-β, and IL-10 were quantified using the LEGENDplex Mouse Anti-Virus Response Panel. For cytokine data, values at or below the lower limit of detection (LOD) were plotted at the LOD; the LOD is indicated on the y-axis. All evaluated platform variants resulted in serum cytokine and chemokine concentrations similar to those observed with the SoA comparator. Each symbol represents one mouse; bars show the mean ± SD. Adj, mouse 4-1BBL molecular-adjuvant mRNA; BB1, M6 Cap antigen-mRNA backbone variant used with unmodified RNA; GM-CSF, granulocyte-macrophage colony-stimulating factor; IFN, interferon; IL, interleukin; IP-10, interferon-γ-induced protein 10; KC, keratinocyte chemoattractant; LNP, lipid nanoparticle; MCP-1, monocyte chemoattractant protein 1; m1Ψ, 1-methylpseudouridine; Mod, m1Ψ-modified RNA; in formulations containing multiple encoded RNAs, all encoded RNAs were either unmodified or m1Ψ-modified; PD, antigen protein-design variant; RANTES, regulated upon activation, normal T cell expressed and secreted; SD, standard deviation; SoA, state-of-the-art comparator; TNF, tumor necrosis factor.

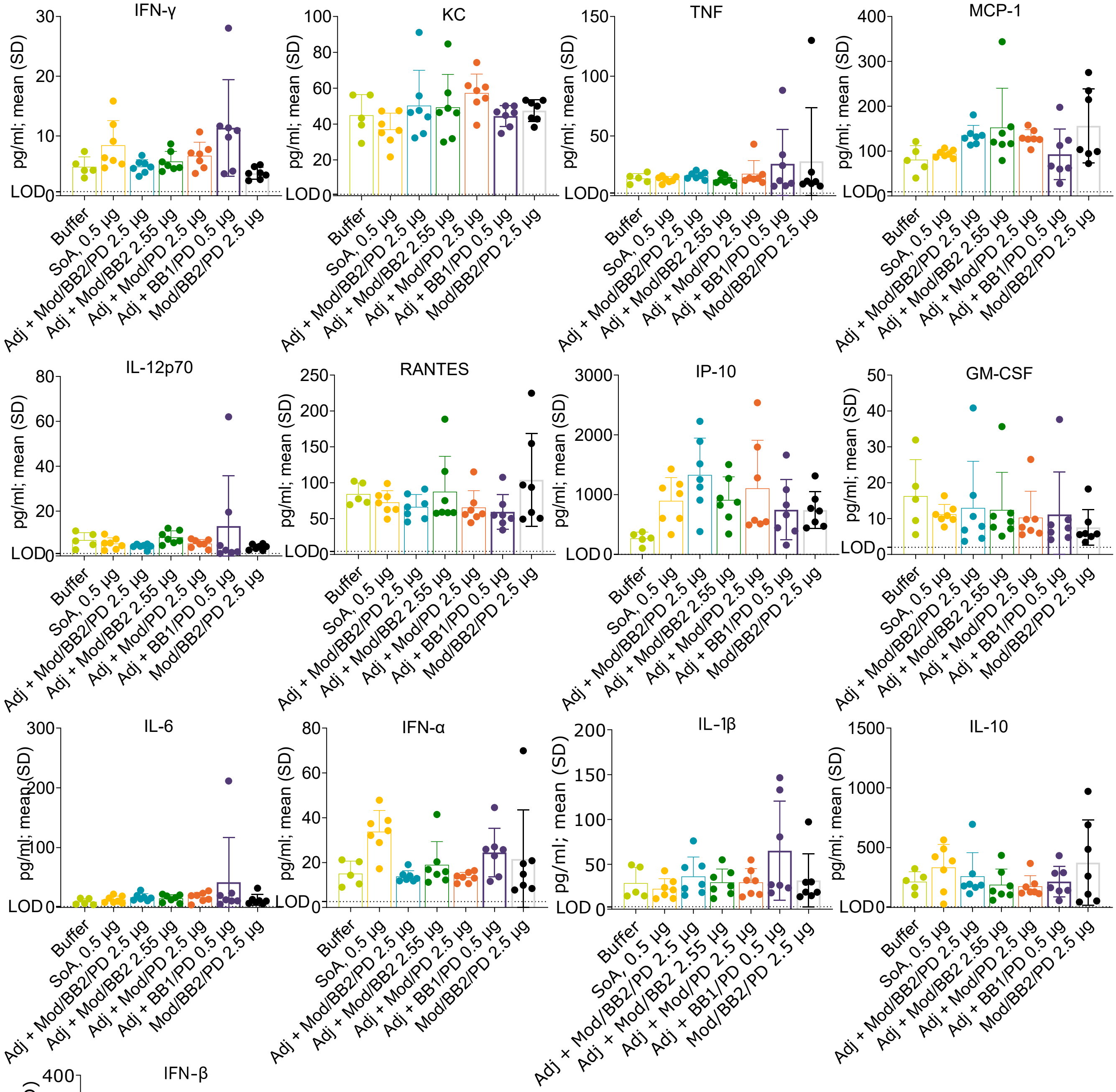


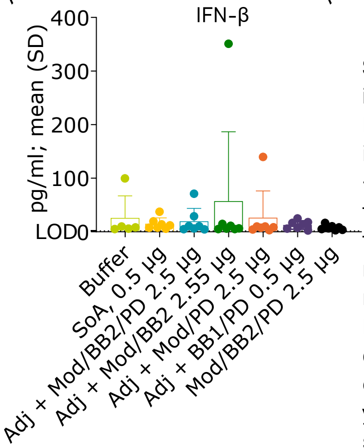


**Supplementary Figure S23. Serum cytokine and chemokine profiles 8h after the first immunization in Study 3 (related to Figure 5).**
Female C57BL/6 mice received three intramuscular immunizations with buffer (n = 5) or the indicated CIL97 LNP formulations (n = 7 per group): SoA, Adj + Mod/BB2/PD, Adj + Mod/BB2, Adj + Mod/PD, Adj + BB1/PD, or Mod/BB2/PD. The unmodified RNA formulations contained 0.5 µg total RNA per 5 µL dose, whereas the m1Ψ-modified formulations contained 2.5 µg total RNA. In the Adj-containing groups, antigen and mouse 4-1BBL mRNAs were combined at a 1:1 molar ratio. In Adj-containing groups, antigen and 4-1BBL mRNAs were either both unmodified or both m1Ψ-modified. Serum was collected 8 h after the first immunization. Concentrations of IFN-γ, KC, TNF, MCP-1, IL-6, IL-1β, GM-CSF, IL-12p70, RANTES, IP-10, IFN-α, IFN-β, and IL-10 were quantified using the LEGENDplex Mouse Anti-Virus Response Panel. For cytokine data, values at or below the lower limit of detection (LOD) were plotted at the LOD; the LOD is indicated on the y-axis. All evaluated platform variants resulted in serum cytokine and chemokine concentrations similar to those observed with the SoA comparator. Each symbol represents one mouse; bars show the mean ± SD. Adj, mouse 4-1BBL molecular-adjuvant mRNA; BB1, M6 Cap antigen-mRNA backbone variant used with unmodified RNA; BB2, 3'OMe Cap antigen-mRNA backbone variant used with m1Ψ-modified RNA; GM-CSF, granulocyte-macrophage colony-stimulating factor; IFN, interferon; IL, interleukin; IP-10, interferon-γ-induced protein 10; KC, keratinocyte chemoattractant; LNP, lipid nanoparticle; MCP-1, monocyte chemoattractant protein 1; m1Ψ, 1-methylpseudouridine; Mod, m1Ψ-modified RNA; in formulations containing multiple encoded RNAs, all encoded RNAs were either unmodified or m1Ψ-modified; PD, antigen protein-design variant; RANTES, regulated upon activation, normal T cell expressed and secreted; SD, standard deviation; SoA, state-of-the-art comparator; TNF, tumor necrosis factor.

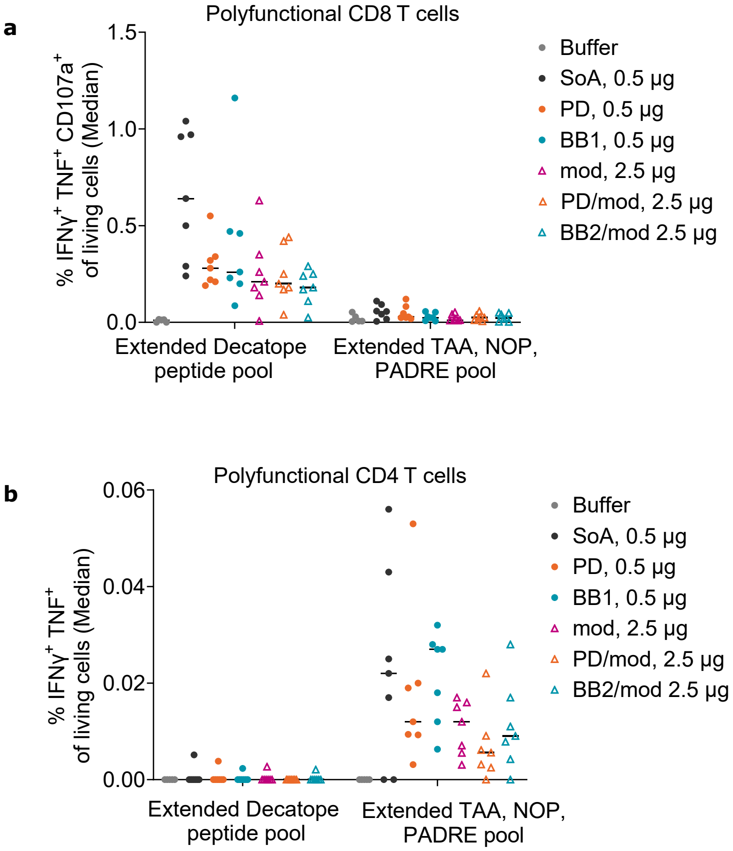


**Supplementary Figure S24. Peptide-pool-specific polyfunctional T cell responses in blood after a single immunization in Study 1 (related to Figure 5).**

Female C57BL/6 mice received intramuscular immunizations on days 0, 7, and 14 with buffer (n = 5) or the indicated CIL97 LNP formulations (n = 7 per group): SoA, PD, BB1, Mod, PD/mod, or BB2/mod. The injected leg was alternated between immunizations: left on day 0, right on day 7, and left on day 14. The unmodified RNA formulations contained 0.5 µg total RNA per 5 µL dose, whereas the m1Ψ-modified formulations contained 2.5 µg total RNA. Blood was collected on day 7, immediately before the second immunization, and leukocytes were restimulated ex vivo with the extended decatope peptide pool or extended TAA, NOP, and PADRE peptide pools. (**a**) Polyfunctional antigen-specific CD8 T cells, defined as IFN-$γ^+$TNF$^+$CD107a$^+$ cells among live cells. (**b**) Polyfunctional antigen-specific CD4 T cells, defined as IFN-$γ^+$TNF$^+$ cells among live cells. Each symbol represents one mouse; horizontal lines indicate medians. BB1, CleanCap M6 antigen-mRNA backbone variant used with unmodified RNA; BB2, CleanCap AG 3'OMe antigen-mRNA backbone variant used with m1Ψ-modified RNA; IFN-γ, interferon gamma; LNP, lipid nanoparticle; m1Ψ, 1-methylpseudouridine; Mod, m1Ψ-modified RNA; in formulations containing multiple encoded RNAs, all encoded RNAs were either unmodified or m1Ψ-modified; NOP, novel open-reading-frame-derived peptide; PADRE, synthetic CD4 helper epitope; PD, antigen protein-design variant; SoA, state-of-the-art comparator; TAA, tumor-associated antigen; TNF, tumor necrosis factor.

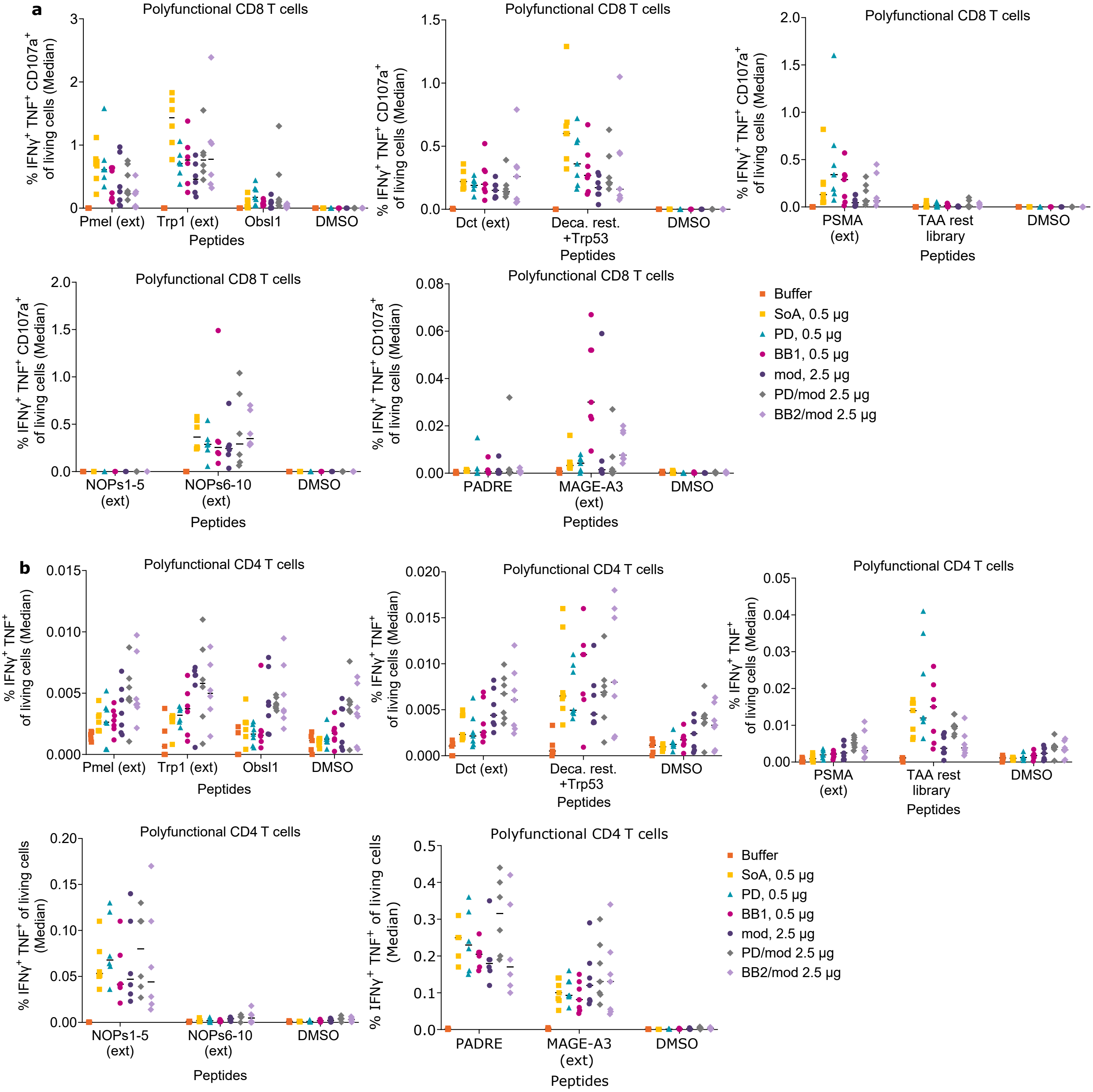


**Supplementary Figure S25. Individual antigen-specific splenic CD8 and CD4 T cell responses in Study 1 (related to Figure 5).** Female C57BL/6 mice received intramuscular immunizations on days 0, 7, and 14 with buffer (n = 5) or the indicated CIL97 LNP formulations (n = 7 per group): SoA, PD, BB1, Mod, PD/mod, or BB2/mod. The injected leg was alternated between immunizations: left on day 0, right on day 7, and left on day 14. The unmodified RNA formulations contained 0.5 µg total RNA per 5 µL dose, whereas the m1Ψ-modified formulations contained 2.5 µg total RNA. On day 21, splenocytes were restimulated ex vivo with the indicated peptide pools or individual peptides. The peptide libraries comprised where indicated an extended (ext) version of Pmel-, Trp1-, Obsl1-, Dct-, Trp53-, MAGE-A3-, PSMA-, NOP-, Zbtb41-, and PADRE-containing stimuli, as specified on the x axes; DMSO served as the vehicle control. (**a**) Polyfunctional antigen-specific CD8 T cells, defined as IFN-$γ^+$TNF$^+$CD107a$^+$ cells among live cells. (**b**) Polyfunctional antigen-specific CD4 T cells, defined as IFN-$γ^+$TNF$^+$ cells among live cells. Each symbol represents one mouse; horizontal lines indicate medians. BB1, CleanCap M6 antigen-mRNA backbone variant used with unmodified RNA; BB2, CleanCap AG 3'OMe antigen-mRNA backbone variant used with m1Ψ-modified RNA; Dct, dopachrome tautomerase; DMSO, dimethyl sulfoxide; IFN-γ, interferon gamma; LNP, lipid nanoparticle; m1Ψ, 1-methylpseudouridine; MAGE-A3, melanoma-associated antigen 3; Mod, m1Ψ-modified RNA; in formulations containing multiple encoded RNAs, all encoded RNAs were either unmodified or m1Ψ-modified; NOP, novel open-reading-frame-derived peptide; Obsl1, obscurin-like protein 1; PADRE, synthetic CD4 helper epitope; PD, antigen protein-design variant; Pmel, premelanosome protein; PSMA, prostate-specific membrane antigen; SoA, state-of-the-art comparator; TAA, tumor-associated antigen; TNF, tumor necrosis factor; Trp1, tyrosinase-related protein 1; Trp53, tumor protein p53; Zbtb41, zinc finger and BTB domain-containing protein 41.

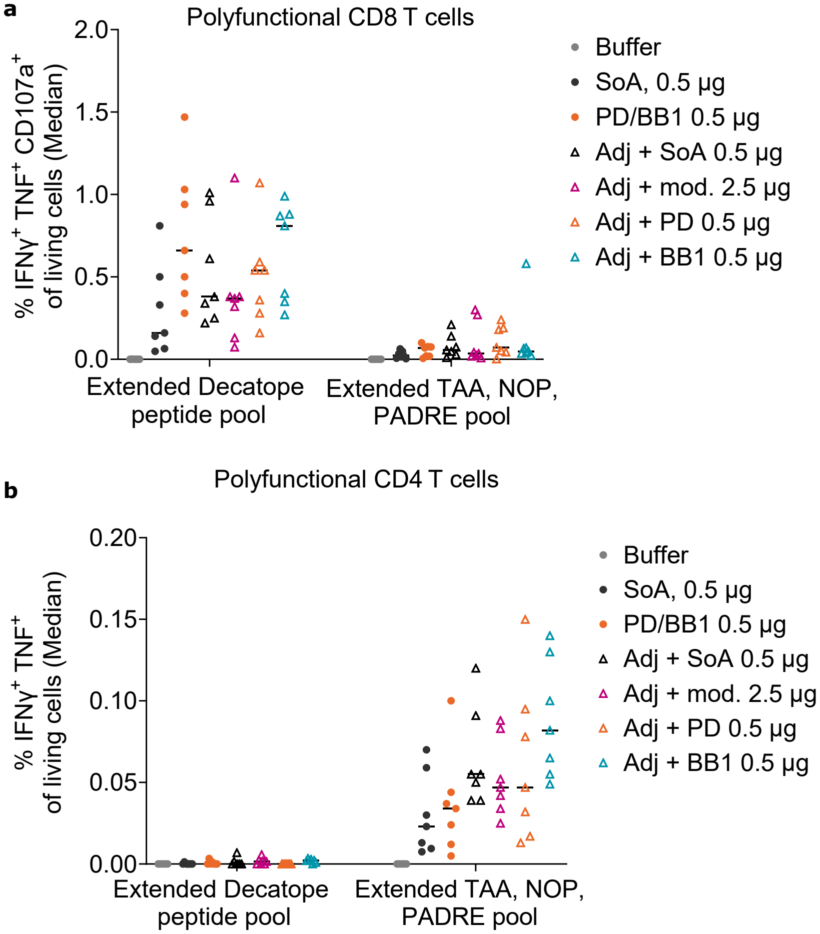


**Supplementary Figure S26. Peptide-pool-specific polyfunctional T cell responses in blood after a single immunization in Study 2 (related to Figure 5).**

Female C57BL/6 mice received intramuscular immunizations on days 0, 7, and 14 with buffer (n = 5) or the indicated CIL97 LNP formulations (n = 7 per group): SoA, PD/BB1, Adj, Adj + Mod, Adj + PD, or Adj + BB1. The injected leg was alternated between immunizations: left on day 0, right on day 7, and left on day 14. The unmodified RNA formulations contained 0.5 µg total RNA per 5 µL dose, whereas the m1Ψ-modified Adj + Mod formulation contained 2.5 µg total RNA. In the Adj-containing groups, antigen and mouse 4-1BBL mRNAs were combined at a 1:1 molar ratio. In Adj-containing groups, antigen and 4-1BBL mRNAs were either both unmodified or both m1Ψ-modified. Blood was collected on day 7, immediately before the second immunization, and leukocytes were restimulated ex vivo with the extended decatope peptide pool or the extended combined TAA, NOP, and PADRE peptide pool. (**a**) Polyfunctional antigen-specific CD8 T cells, defined as IFN-γ$^+$TNF$^+$CD107a$^+$ cells among live cells. (**b**) Polyfunctional antigen-specific CD4 T cells, defined as IFN-γ$^+$TNF$^+$ cells among live cells. Each symbol represents one mouse; horizontal lines indicate medians. Adj, mouse 4-1BBL molecular-adjuvant mRNA; BB1, CleanCap M6 antigen-mRNA backbone variant used with unmodified RNA; IFN-γ, interferon gamma; LNP, lipid nanoparticle; m1Ψ, 1-methylpseudouridine; Mod, m1Ψ-modified RNA; in formulations containing multiple encoded RNAs, all encoded RNAs were either unmodified or m1Ψ-modified; NOP, novel open-reading-frame-derived peptide; PADRE, synthetic CD4 helper epitope; PD, antigen protein-design variant; SoA, state-of-the-art comparator; TAA, tumor-associated antigen; TNF, tumor necrosis factor.

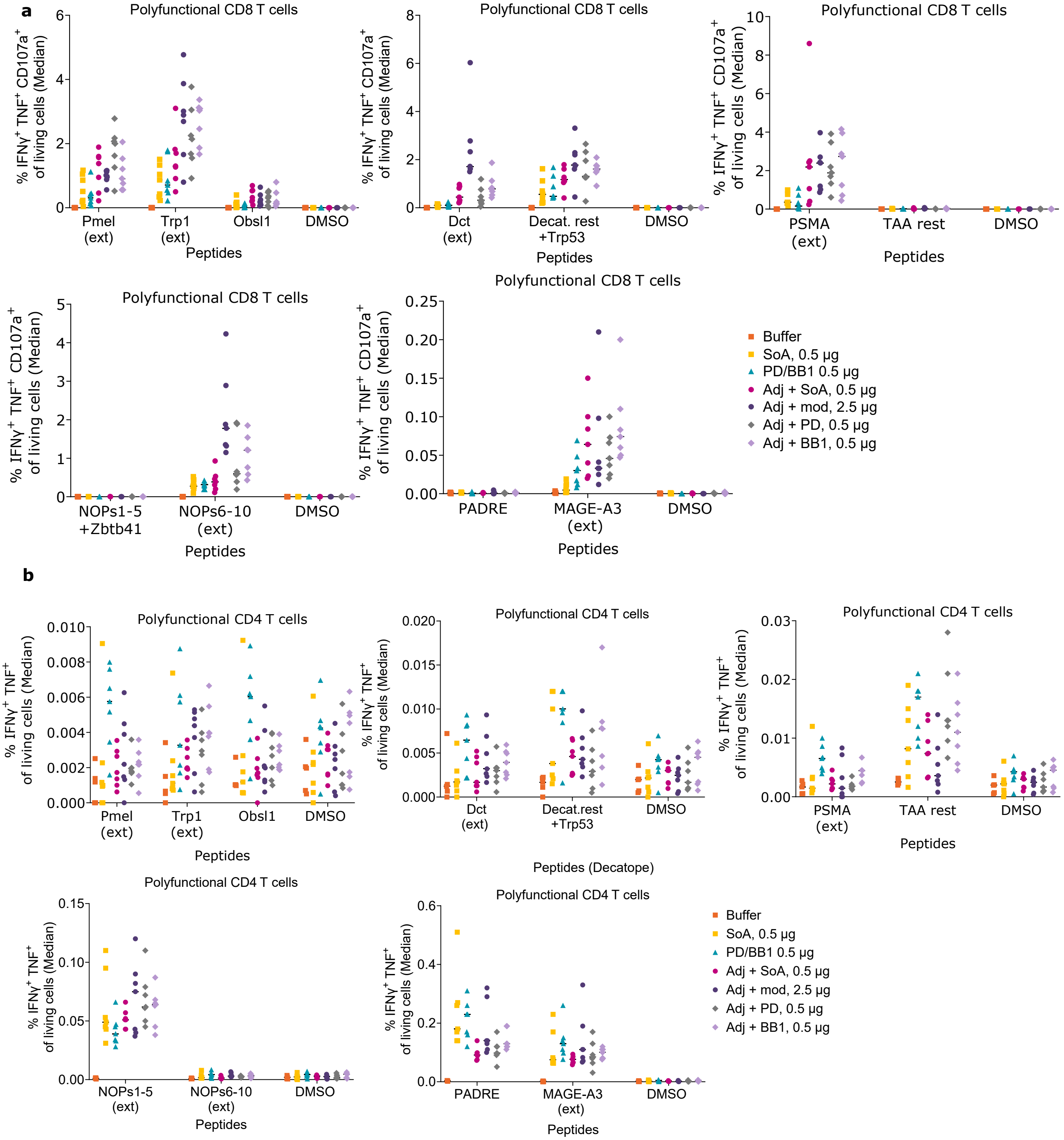


**Supplementary Figure S27. Individual antigen-specific splenic CD8 and CD4 T cell responses in Study 2 (related to Figure 5).** Female C57BL/6 mice received intramuscular immunizations on days 0, 7, and 14 with buffer (n = 5) or the indicated CIL97 LNP formulations (n = 7 per group): SoA, PD/BB1, Adj, Adj + Mod, Adj + PD, or Adj + BB1. The injected leg was alternated between immunizations: left on day 0, right on day 7, and left on day 14. The unmodified RNA formulations contained 0.5 µg total RNA per 5 µL dose, whereas the m1Ψ-modified Adj + Mod formulation contained 2.5 µg total RNA. In the Adj-containing groups, antigen and mouse 4-1BBL mRNAs were combined at a 1:1 molar ratio. In Adj-containing groups, antigen and 4-1BBL mRNAs were either both unmodified or both m1Ψ-modified. On day 21, splenocytes were restimulated ex vivo with the indicated peptide pools or individual peptides. The peptide libraries comprised where indicated an extended (ext) version of Pmel-, Trp1-, Obsl1-, Dct-, Trp53-, MAGE-A3-, PSMA-, NOP-, Zbtb41-, and PADRE-containing stimuli, as specified on the x axes; DMSO served as the vehicle control. (**a**) Polyfunctional antigen-specific CD8 T cells, defined as IFN-γ$^+$TNF$^+$CD107a$^+$ cells among live cells. (**b**) Polyfunctional antigen-specific CD4 T cells, defined as IFN-γ$^+$TNF$^+$ cells among live cells. Each symbol represents one mouse; horizontal lines indicate medians. Adj, mouse 4-1BBL molecular-adjuvant mRNA; BB1, CleanCap M6 antigen-mRNA backbone variant used with unmodified RNA; Dct, dopachrome tautomerase; DMSO, dimethyl sulfoxide; IFN-γ, interferon gamma; LNP, lipid nanoparticle; m1Ψ, 1-methylpseudouridine; MAGE-A3, melanoma-associated antigen 3; Mod, m1Ψ-modified RNA; in formulations containing multiple encoded RNAs, all encoded RNAs were either unmodified or m1Ψ-modified; NOP, novel open-reading-frame-derived peptide; Obsl1, obscurin-like protein 1; PADRE, synthetic CD4 helper epitope; PD, antigen protein-design variant; Pmel, premelanosome protein; PSMA, prostate-specific membrane antigen; SoA, state-of-the-art comparator; TAA, tumor-associated antigen; TNF, tumor necrosis factor; Trp1, tyrosinase-related protein 1; Trp53, tumor protein p53; Zbtb41, zinc finger and BTB domain-containing protein 41.

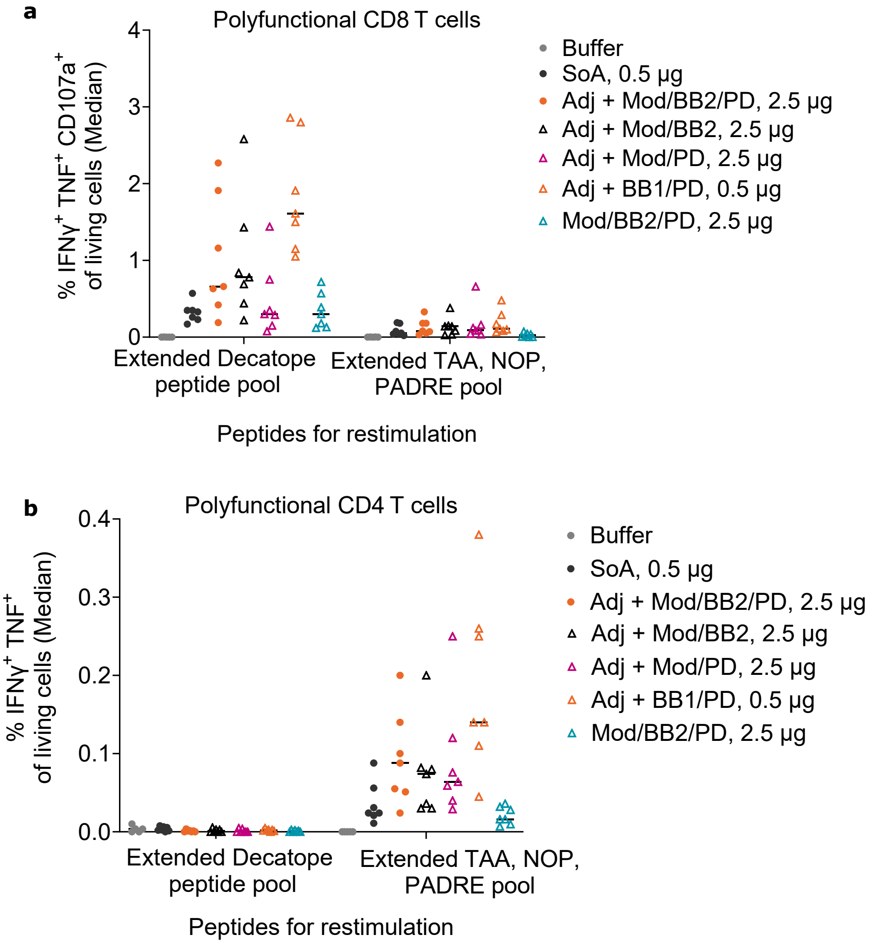


**Supplementary Figure S28. Peptide-pool-specific polyfunctional T cell responses in blood after a single immunization in Study 3 (related to Figure 5).**

Female C57BL/6 mice received intramuscular immunizations on days 0, 7, and 14 with buffer (n = 5) or the indicated CIL97 LNP formulations (n = 7 per group): SoA, Adj + Mod/BB2/PD, Adj + Mod/BB2, Adj + Mod/PD, Adj + BB1/PD, or Mod/BB2/PD. The injected leg was alternated between immunizations: left on day 0, right on day 7, and left on day 14. The unmodified RNA formulations contained 0.5 µg total RNA per 5 µL dose, whereas the m1Ψ-modified formulations contained 2.5 µg total RNA. In the Adj-containing groups, antigen and mouse 4-1BBL mRNAs were combined at a 1:1 molar ratio and shared the same RNA-modification state, with both RNAs being either unmodified or m1Ψ-modified. Blood was collected on day 7, immediately before the second immunization, and leukocytes were restimulated ex vivo with the extended decatope peptide pool or the extended combined TAA, NOP, and PADRE peptide pool. (**a**) Polyfunctional antigen-specific CD8 T cells, defined as IFN-γ$^+$TNF$^+$CD107a$^+$ cells among live cells. (**b**) Polyfunctional antigen-specific CD4 T cells, defined as IFN-γ$^+$TNF$^+$ cells among live cells. Each symbol represents one mouse; horizontal lines indicate medians. Adj, mouse 4-1BBL molecular-adjuvant mRNA; BB1, CleanCap M6 antigen-mRNA backbone variant used with unmodified RNA; BB2, CleanCap AG 3'OMe antigen-mRNA backbone variant used with m1Ψ-modified RNA; IFN-γ, interferon gamma; LNP, lipid nanoparticle; m1Ψ, 1-methylpseudouridine; Mod, m1Ψ-modified RNA; in formulations containing multiple encoded RNAs, all encoded RNAs were either unmodified or m1Ψ-modified; NOP, novel open-reading-frame-derived peptide; PADRE, synthetic CD4 helper epitope; PD, antigen protein-design variant; SoA, state-of-the-art comparator; TAA, tumor-associated antigen; TNF, tumor necrosis factor.

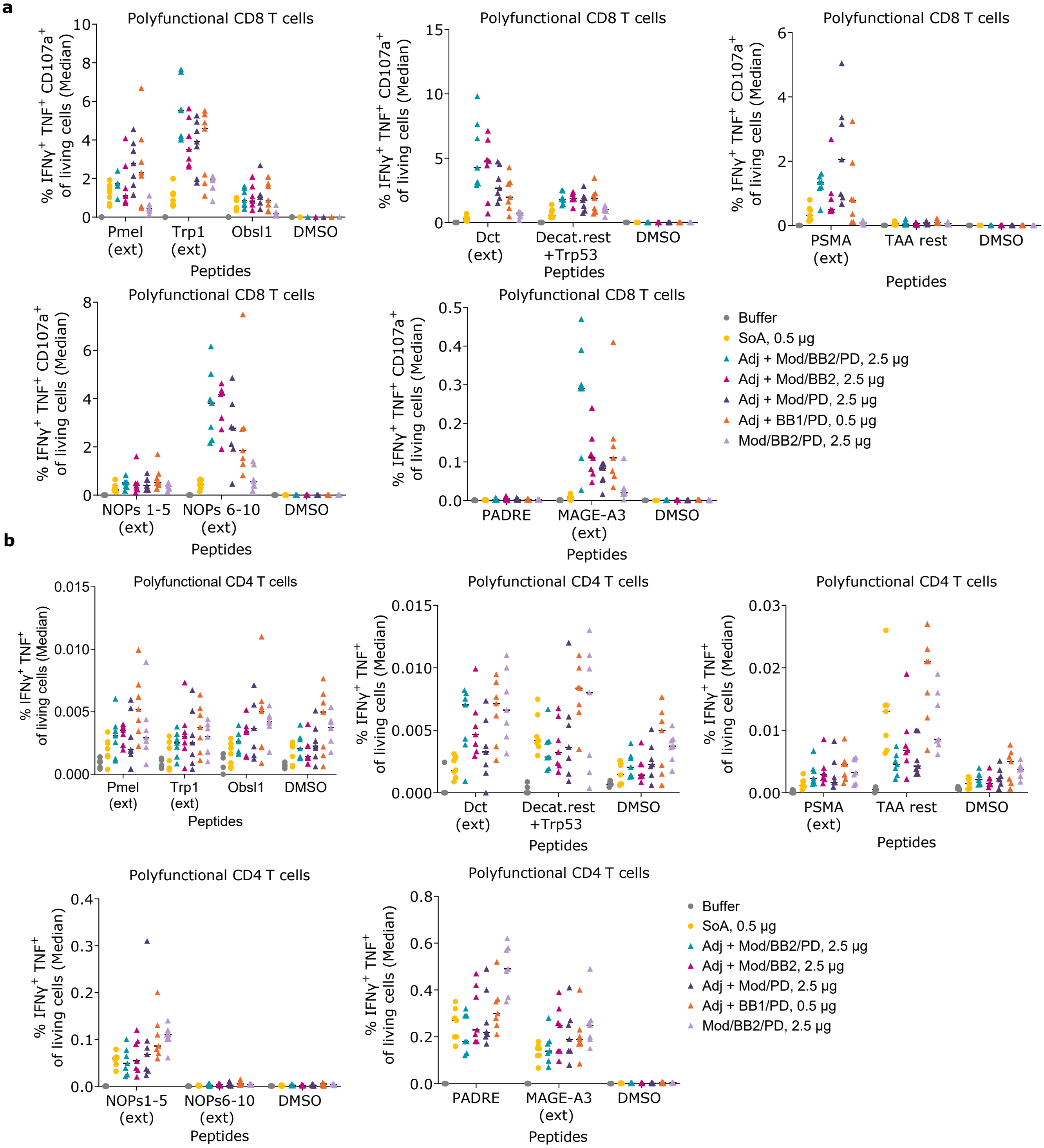


**Supplementary Figure S29. Individual antigen-specific splenic CD8 and CD4 T cell responses in Study 3 (related to Figure 5).** Female C57BL/6 mice received intramuscular immunizations on days 0, 7, and 14 with buffer (n = 5) or the indicated CIL97 LNP formulations (n = 7 per group): SoA, Adj + Mod/BB2/PD, Adj + Mod/BB2, Adj + Mod/PD, Adj + BB1/PD, or Mod/BB2/PD. The injected leg was alternated between immunizations: left on day 0, right on day 7, and left on day 14. The unmodified RNA formulations contained 0.5 µg total RNA per 5 µL dose, whereas the m1Ψ-modified formulations contained 2.5 µg total RNA. In the Adj-containing groups, antigen and mouse 4-1BBL mRNAs were combined at a 1:1 molar ratio. In Adj-containing groups, antigen and 4-1BBL mRNAs were either both unmodified or both m1Ψ-modified. On day 21, splenocytes were restimulated ex vivo with the indicated peptide pools or individual peptides. The peptide libraries comprised where indicated an extended (ext) version of Pmel-, Trp1-, Obsl1-, Dct-, Trp53-, MAGE-A3-, PSMA-, NOP-, Zbtb41-, and PADRE-containing stimuli, as specified on the x axes; DMSO served as the vehicle control. (**a**) Polyfunctional antigen-specific CD8 T cells, defined as $\text{IFN-}\gamma^{+}\text{TNF}^{+}\text{CD107a}^{+}$ cells among live cells. (**b**) Polyfunctional antigen-specific CD4 T cells, defined as $\text{IFN-}\gamma^{+}\text{TNF}^{+}$ cells among live cells. Each symbol represents one mouse; horizontal lines indicate medians. Adj, mouse 4-1BBL molecular-adjuvant mRNA; BB1, CleanCap M6 antigen-mRNA backbone variant used with unmodified RNA; BB2, CleanCap AG 3'OMe antigen-mRNA backbone variant used with m1Ψ-modified RNA; Dct, dopachrome tautomerase; DMSO, dimethyl sulfoxide; IFN-γ, interferon gamma; LNP, lipid nanoparticle; m1Ψ, 1-methylpseudouridine; MAGE-A3, melanoma-associated antigen 3; Mod, m1Ψ-modified RNA; in formulations containing multiple encoded RNAs, all encoded RNAs were either unmodified or m1Ψ-modified; NOP, novel open-reading-frame-derived peptide; Obsl1, obscurin-like protein 1; PADRE, synthetic CD4 helper epitope; PD, antigen protein-design variant; Pmel, premelanosome protein; PSMA, prostate-specific membrane antigen; SoA, state-of-the-art comparator; TAA, tumor-associated antigen; TNF, tumor necrosis factor; Trp1, tyrosinase-related protein 1; Trp53, tumor protein p53; Zbtb41, zinc finger and BTB domain-containing protein 41.

**Validation Study 1:** Calculating the FC of **magnitude of CD4 and CD8** T cell response in comparison to SoA using <u>computationally estimated medians</u> (bootstrapping)

### Blood

| CD8 (IFNγ+ TNFα+ CD107a+ out of living) | PD | BB1 | mod | PD/mod | BB2/mod |
| --- | --- | --- | --- | --- | --- |
| Fold change (median effect) | 0.44 | 0.41 | 0.32 | **0.32** | 0.29 |
| Corrected p-value for <u>increase</u> of magnitude* | 1 | 1 | 1 | **1** | 1 |
| Corrected p-value for <u>decrease</u> of magnitude[#] | **0.000125** | **0.0402** | **0.000125** | **0.000125** | **0.000125** |

| CD4 (IFNγ+ TNFα+ out of living) | PD | BB1 | mod | PD/mod | BB2/mod |
| --- | --- | --- | --- | --- | --- |
| Fold change (median effect) | 0.55 | 1.23 | 0.55 | 0.54 | 0.41 |
| Corrected p-value for <u>increase</u> of magnitude * | 1 | 1 | 1 | 1 | 1 |
| Corrected p-value for <u>decrease</u> of magnitude[#] | 0.34 | 0.39 | 0.09 | **0.02** | 0.09 |

### Spleen

| CD8 (IFNγ+ TNFα+ CD107a+ out of living) | PD | BB1 | mod | PD/mod | BB2/mod |
| --- | --- | --- | --- | --- | --- |
| Fold change (median effect) | 0.77 | 0.61 | 0.40 | **0.53** | 0.54 |
| Corrected p-value for <u>increase</u> of magnitude* | 1 | 1 | 1 | **1** | 1 |
| Corrected p-value for <u>decrease</u> of magnitude[#] | **0.10** | **0.01** | **0.00025** | **0.01** | **0.00025** |

| CD4 (IFNγ+ TNFα+ out of living) | PD | BB1 | mod | PD/mod | BB2/mod |
| --- | --- | --- | --- | --- | --- |
| Fold change (median effect) | 0.97 | 0.84 | 0.87 | 1.31 | 0.88 |
| Corrected p-value for <u>increase</u> of magnitude* | 1 | 1 | 1 | 1 | 1 |
| Corrected p-value for <u>decrease</u> of magnitude[#] | 0.88 | 0.67 | 0.88 | **0.96** | 0.88 |

*FC cutoff 1.5 for bootstrapping
[#] FC cutoff 1.0 for bootstrapping

**Supplementary Table S6. Bootstrap estimates of antigen-specific CD8 and CD4 T cell response magnitude relative to the state-of-the-art comparator in Study 1 (related to Figure 5).**

Female C57BL/6 mice (n = 7 per group) were immunized intramuscularly on days 0, 7, and 14 with the CIL97 LNP formulations described in Supplementary Table S5. Study 1 compared the state-of-the-art (SoA) PCV-like construct with the table groups PD, BB1, mod, PD/mod, and BB2/mod. Antigen-specific responses were measured in blood collected on day 7 before the second immunization and in spleen on day 21. CD8 T cell response magnitude was defined as the frequency of $IFN\text{-}\gamma^{+}TNF^{+}CD107a^{+}$ cells among live cells; CD4 T cell response magnitude was defined as the frequency of $IFN\text{-}\gamma^{+}TNF^{+}$ cells among live cells. Fold changes are computationally estimated median effects relative to SoA, based on 10,000 bootstrap pseudo-samples; values above or below 1 indicate higher or lower median responses, respectively. Multiplicity-adjusted p-values test an increase above the predefined 1.5-fold threshold (*) or a decrease below the 1.0-fold threshold (#). Adjusted p-values $< 0.05$ were considered statistically significant. BB1, M6 Cap antigen-mRNA backbone variant used with unmodified RNA; BB2, 3'OMe cap antigen-mRNA backbone variant used with m1Ψ-modified RNA; FC, fold change; IFN-γ, interferon gamma; LNP, lipid nanoparticle; m1Ψ, 1-methylpseudouridine; Mod, m1Ψ-modified RNA; in formulations containing multiple encoded RNAs, all encoded RNAs were either unmodified or m1Ψ-modified; PD, antigen protein-design variant; SoA, state of the art; TNF, tumor necrosis factor.

**Validation Study 2:** Calculating the FC of magnitude of CD4 and CD8 T cell response in comparison to SoA using computationally estimated medians (bootstrapping)

### Blood

| CD8 (IFNγ+ TNFα+ CD107a+ out of living) | PD / BB1 0.5 µg | Adj + SoA 0.5 µg | Adj + Mod 2.5 µg | Adj + PD 0.5 µg | Adj + BB1 0.5 µg |
| --- | --- | --- | --- | --- | --- |
| Fold change (median effect) | 4.01 | 2.40 | 2.23 | 3.36 | 4.72 |
| Corrected p-value for increase of magnitude* | 0.160 | 0.293 | 0.476 | 0.293 | 0.160 |
| Corrected p-value for decrease of magnitude[#] | 1 | 1 | 1 | 1 | 1 |

| CD4 (IFNγ+ TNFα+ out of living) | PD / BB1 0.5 µg | Adj + SoA 0.5 µg | Adj + Mod 2.5 µg | Adj + PD 0.5 µg | Adj + BB1 0.5 µg |
| --- | --- | --- | --- | --- | --- |
| Fold change (median effect) | 1.48 | 2.39 | 2.11 | 2.04 | 3.66 |
| Corrected p-value for increase of magnitude * | 0.664 | 0.262 | 0.350 | 0.349 | 0.010 |
| Corrected p-value for decrease of magnitude[#] | 1 | 1 | 1 | 1 | 1 |

### Spleen

| CD8 (IFNγ+ TNFα+ CD107a+ out of living) | PD / BB1 0.5 µg | Adj + SoA 0.5 µg | Adj + Mod 2.5 µg | Adj + PD 0.5 µg | Adj + BB1 0.5 µg |
| --- | --- | --- | --- | --- | --- |
| Fold change (median effect) | 0.77 | 2.60 | 4.23 | 3.08 | 3.77 |
| Corrected p-value for increase of magnitude* | 0.958 | 0.022 | 0.0002 | 0.0002 | 0.0002 |
| Corrected p-value for decrease of magnitude[#] | 1 | 1 | 1 | 1 | 1 |

| CD4 (IFNγ+ TNFα+ out of living) | PD / BB1 0.5 µg | Adj + SoA 0.5 µg | Adj + Mod 2.5 µg | Adj + PD 0.5 µg | Adj + BB1 0.5 µg |
| --- | --- | --- | --- | --- | --- |
| Fold change (median effect) | 1.41 | 0.75 | 1.08 | 0.85 | 1.03 |
| Corrected p-value for increase of magnitude* | 1 | 1 | 1 | 1 | 1 |
| Corrected p-value for decrease of magnitude[#] | 0.529 | 0.001 | 0.505 | 0.165 | 0.238 |

*FC cutoff 1.5 for bootstrapping

[#] FC cutoff 1.0 for bootstrapping

**Supplementary Table S7. Bootstrap estimates of antigen-specific CD8 and CD4 T cell response magnitude relative to the state-of-the-art comparator in Study 2 (related to Figure 5).**

Female C57BL/6 mice (n = 7 per group) were immunized intramuscularly on days 0, 7, and 14 with the CIL97 LNP formulations described in Supplementary Table S5. Study 2 compared SoA with PD / BB1 and with formulations containing mouse 4-1BBL mRNA (Adj): Adj + SoA, Adj + Mod, Adj + PD, and Adj + BB1. Unmodified-RNA formulations contained 0.5 µg total RNA per 5 µL dose, whereas the m1Ψ-modified formulation contained 2.5 µg; in Adj groups, addition of 4-1BBL mRNA was offset by an equal reduction in antigen-mRNA mass. In Adj-containing groups, antigen and 4-1BBL mRNAs were either both unmodified or both m1Ψ-modified. Antigen-specific responses were measured in blood collected on day 7 before the second immunization and in spleen on day 21. CD8 T cell response magnitude was defined as the frequency of $IFN\text{-}\gamma^{+}TNF^{+}CD107a^{+}$ cells among live cells; CD4 T cell response magnitude was defined as the frequency of $IFN\text{-}\gamma^{+}TNF^{+}$ cells among live cells. Fold changes are computationally estimated median effects relative to SoA, based on 10,000 bootstrap pseudo-samples; values above or below 1 indicate higher or lower median responses, respectively. Multiplicity-adjusted p-values test an increase above the predefined 1.5-fold threshold (*) or a decrease below the 1.0-fold threshold (#). Adjusted p-values $< 0.05$ were considered statistically significant. Adj, mouse 4-1BBL molecular-adjuvant mRNA; BB1, M6 Cap antigen-mRNA backbone variant used with unmodified RNA; FC, fold change; IFN-γ, interferon gamma; LNP, lipid nanoparticle; m1Ψ, 1-methylpseudouridine; Mod, m1Ψ-modified RNA; in formulations containing multiple encoded RNAs, all encoded RNAs were either unmodified or m1Ψ-modified; PD, antigen protein-design variant; SoA, state of the art; TNF, tumor necrosis factor.

**Validation Study 3:** Calculating the FC of magnitude of CD4 and CD8 T cell response in comparison to SoA using computationally estimated medians (bootstrapping)

### Blood

| CD8 (IFNγ+ TNFα+ CD107a+ out of living) | Adj + Mod/BB2/PD 2.5 µg | Adj + Mod/BB2 2.5 µg | Adj + Mod/PD 2.5 µg | Adj + BB1/PD 0.5 µg | Mod/BB2/PD 2.5 µg |
| --- | --- | --- | --- | --- | --- |
| Fold change (median effect) | 1.93 | 2.40 | 1.02 | **4.48** | 0.85 |
| Corrected p-value for increase of magnitude* | 0.0783 | 0.0783 | 0.5394 | **0.0005** | 0.9755 |
| Corrected p-value for decrease of magnitude[#] | 1 | 1 | 1 | 1 | 1 |

| CD4 (IFNγ+ TNFα+ out of living) | Adj + Mod/BB2/PD 2.5 µg | Adj + Mod/BB2 2.5 µg | Adj + Mod/PD 2.5 µg | Adj + BB1/PD 0.5 µg | Mod /BB2/PD 2.5 µg |
| --- | --- | --- | --- | --- | --- |
| Fold change (median effect) | 3.38 | 2.85 | 2.43 | **5.38** | 0.61 |
| Corrected p-value for increase of magnitude * | 0.1763 | 0.3254 | 0.2677 | **0.0005** | 1 |
| Corrected p-value for decrease of magnitude[#] | 1 | 1 | 1 | 1 | 0.076 |

### Spleen

| CD8 (IFNγ+ TNFα+ CD107a+ out of living) | Adj + Mod/BB2/PD 2.5 µg | Adj + Mod/BB2 2.5 µg | Adj + Mod/PD 2.5 µg | Adj + BB1/PD 0.5 µg | Mod /BB2/PD 2.5 µg |
| --- | --- | --- | --- | --- | --- |
| Fold change (median effect) | 4.56 | 3.92 | 3.95 | 3.38 | 1.21 |
| Corrected p-value for increase of magnitude* | 0.0001 | 0.0001 | 0.0001 | 0.0001 | 0.9916 |
| Corrected p-value for decrease of magnitude[#] | 1 | 1 | 1 | 1 | 1 |

| CD4 (IFNγ+ TNFα+ out of living) | Adj + Mod/BB2/PD 2.5 µg | Adj + Mod/BB2 2.5 µg | Adj + Mod/PD 2.5 µg | Adj + BB1/PD 0.5 µg | Mod /BB2/PD 2.5 µg |
| --- | --- | --- | --- | --- | --- |
| Fold change (median effect) | 0.78 | 1.12 | 0.99 | 1.26 | 1.76 |
| Corrected p-value for increase of magnitude* | 1 | 1 | 1 | 1 | 0.0155 |
| Corrected p-value for decrease of magnitude[#] | 1 | 1 | 1 | 1 | 1 |

*FC cutoff 1.5 for bootstrapping

[#] FC cutoff 1.0 for bootstrapping

**Supplementary Table S8. Bootstrap estimates of antigen-specific CD8 and CD4 T cell response magnitude relative to the state-of-the-art comparator in Study 3 (related to Figure 5).**

Female C57BL/6 mice (n = 7 per group) were immunized intramuscularly on days 0, 7, and 14 with the CIL97 LNP formulations described in Supplementary Table S5. Study 3 evaluated multicomponent formulations combining mouse 4-1BBL mRNA (Adj), the m1Ψ-modified RNA across all encoded RNAs state (Mod), the antigen-mRNA backbone variant matched to RNA chemistry (BB1/M6 Cap for unmodified RNA or BB2/3'OMe cap for m1Ψ-modified RNA), and the antigen protein-design variant (PD). The compared combinations were Adj + Mod/BB2/PD, Adj + Mod/BB2, Adj + Mod/PD, Adj + BB1/PD, and Mod/BB2/PD. Unmodified-RNA formulations contained 0.5 µg total RNA per 5 µL dose and m1Ψ-modified formulations contained 2.5 µg; in Adj groups, addition of 4-1BBL mRNA was offset by an equal reduction in antigen-mRNA mass. In Adj-containing groups, antigen and 4-1BBL mRNAs were either both unmodified or both m1Ψ-modified. Antigen-specific responses were measured in blood collected on day 7 before the second immunization and in spleen on day 21. CD8 T cell response magnitude was defined as the frequency of IFN-$γ^+$$TNF^+$$CD107a^+$ cells among live cells; CD4 T cell response magnitude was defined as the frequency of IFN-$γ^+$$TNF^+$ cells among live cells. Fold changes are computationally estimated median effects relative to SoA, based on 10,000 bootstrap pseudo-samples; values above or below 1 indicate higher or lower median responses, respectively. Multiplicity-adjusted p-values test an increase above the predefined 1.5-fold threshold (*) or a decrease below the 1.0-fold threshold (#). Adjusted p-values < 0.05 were considered statistically significant. Adj, mouse 4-1BBL molecular-adjuvant mRNA; BB1, M6 Cap antigen-mRNA backbone variant used with unmodified RNA; BB2, 3'OMe cap antigen-mRNA backbone variant used with m1Ψ-modified RNA; FC, fold change; IFN-γ, interferon gamma; LNP, lipid nanoparticle; m1Ψ, 1-methylpseudouridine; Mod, m1Ψ-modified RNA; in formulations containing multiple encoded RNAs, all encoded RNAs were either unmodified or m1Ψ-modified; PD, antigen protein-design variant; SoA, state of the art; TNF, tumor necrosis factor.
